# The cortical column as a tuned receiver: a network mechanism for temporal-interference stimulation

**DOI:** 10.64898/2026.12.22.775989

**Authors:** Giulio Ruffini, Ricardo Salvador, Borja Mercadal, Raul de Palma Aristides, Francesca Castaldo, Santiago Canals, Claudio Mirasso

## Abstract

**Objective:** To determine how weak, subthreshold temporal-interference (TI) stimulation generates low-frequency neuronal responses through membrane polarization, nonlinear detection of envelope features, and circuit amplification.

**Approach:** We model membrane filtering with an effective time constant and study detection and amplification in a Jansen–Rit neural mass model, an exact mean field of quadratic integrate-and-fire (QIF) neurons, and its spiking network, with one head model for spatial maps.

**Main results:** Nonlinear detection generates a beat-frequency source and a steady (DC), zero-frequency source, although the applied field contains neither component. For weak static quadratic detection, they follow the carrier-polarization product and summed squares, respectively. At the reference Jansen–Rit operating point, 0.1–0.3 mV per carrier gives TI sources about 2–5% of those from transcranial alternating-current stimulation (tACS) or direct-current stimulation at that polarization. At fixed detector curvature, increasing coupling toward oscillatory onset amplifies beat modulation more than the mean-rate shift. Beat-frequency tACS has the same linear gain. At fixed synaptic input, the QIF mean-rate shift follows the rate curve’s curvature for slow carriers and its slope for fast ones. With stronger stimulation, the steady shift destabilizes the averaged QIF equilibrium. TI and a single carrier of equal root-mean-square current both induce gamma oscillations in the mean field. In our head model, changing the current ratio rescales the quadratic beat map but moves hippocampal envelope and mean-square centroids in opposite directions.

**Significance:** Envelope excursion depends on the smaller carrier amplitude, whereas quadratic beat detection depends on both. The DC source can reach depth without a beat. Its sign depends on population state, irrespective of carrier polarity. In homogeneous isotropic tissue with uniform coupling and detector curvature, its magnitude has no strict interior maximum. Polarization measurements and amplitude and frequency sweeps can test each stage. Kilohertz membrane coupling remains uncalibrated.

## 1 Introduction

Transcranial electrical stimulation (tES) applies weak electrical currents through scalp electrodes to modulate brain activity [1]. Conventional tES protocols operate at frequencies relevant to brain activity, from direct current (DC) to a few hundred hertz [2, 3, 4]. Selectively stimulating deep brain regions, however, remains a major challenge. At the frequencies used in tES, electromagnetic propagation and inductive effects can be neglected (the quasistatic approximation). Under these conditions, the electric-field magnitude cannot have a strict local maximum inside a homogeneous, isotropic, source-free region of tissue; its maximum lies on the boundary of that region, such as the scalp or a conductivity interface [5]. This physical property limits the ability of conventional tES to target deep regions selectively. If neurons have identical morphology, orientation, and electrical properties and respond linearly to the field, the mean-square membrane polarization obeys the same restriction, so conventional tES cannot produce a strict local maximum of the induced polarization inside a homogeneous region (§1.2.4).

Temporal-interference (TI) stimulation aims to overcome this limitation by applying two electric fields that oscillate at slightly different kHz frequencies [6]. Their superposition is an amplitude-modulated (AM) signal, with the modulation at the difference frequency. This slowly varying amplitude is the *envelope* (formally, the modulus of the analytic signal [7]). Unlike the field magnitude, the depth of the modulation (the difference between the maximum and minimum of the envelope over a beat period) and the quadratic beat amplitude can have a strict local maximum inside a homogeneous region, which could allow more selective stimulation of deep regions (Supplementary Material, §S3.1). The beat-period mean of the envelope, in contrast, remains subject to the restriction (§1.2.4). The location of the largest envelope excursion can be moved by changing the relative amplitudes of the injected currents.

To generate this modulation, two sinusoidal currents are injected through separate electrode pairs at frequencies *f*_1_ and *f*_2_ = *f*_1_ + Δ*f*, typically with *f*_1_ ∼ 1–2 kHz and Δ*f* ∼ 1–100 Hz. Where both fields have nonzero projections along a given direction, their sum along that direction is amplitude modulated at the difference frequency. If the two fields are not parallel, the direction of the total field also varies in time. If the membrane responds linearly to the field, the induced membrane polarization at a given location can be written as a carrier at the midpoint frequency *f*_*c*_ = (*f*_1_ + *f*_2_)/2 = *f*_1_ + Δ*f*/2, with a time-varying amplitude and phase,

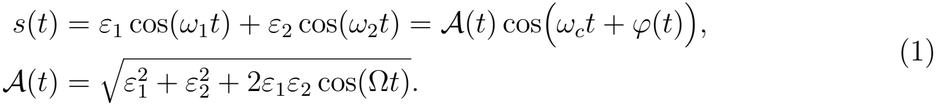

Here *t* is time, *ε*_1_ and *ε*_2_ are the amplitudes (in mV) of the membrane-potential oscillations induced by each field (§1.2.2), and *A*(*t*) is the envelope of *s*(*t*). The angular frequencies are *ω*_*j*_ = 2*πf*_*j*_, *ω*_*c*_ = 2*πf*_*c*_, and Ω = *ω*_2_ − *ω*_1_ = 2*π* Δ*f*. The phase is *φ*(*t*) = arg[*ε*_1_*e*^−*i*Ω*t*/2^+*ε*_2_*e*^*i*Ω*t*/2^] wherever *A*(*t*) > 0. Although the two oscillations add linearly, extracting the envelope *A* (*t*) from *s*(*t*) is a nonlinear operation.

Although the envelope of *s*(*t*) varies at the difference frequency Δ*f*, the spectrum of *s*(*t*) contains only the two applied frequencies, *f*_1_ and *f*_2_. A linear, time-invariant system can change the amplitude and phase of these two components but cannot create new frequencies. Passive membrane filtering alone therefore cannot produce a response at the beat frequency [8]. A nonlinear mechanism is required to convert the amplitude modulation of the kHz signal into a low-frequency response, as in the demodulation of AM radio signals [9].

### 1.1 Proposed mechanisms of the response to TI

To understand how neurons respond to TI, it helps to distinguish three stages. *Access* is the ability of the external field to induce kHz oscillations of the membrane potential. *Detection*, or demodulation, is a nonlinear mechanism that converts these oscillations into low-frequency components, including one at the difference frequency. *Amplification* describes the response of single neurons and recurrent circuits to these components. The same cellular structures may contribute to more than one stage, but strong coupling to the field does not imply efficient demodulation or a strong response at the difference frequency.

The models considered here admit two routes to oscillation during TI. A component at the beat frequency can excite a resonance, producing an oscillation at the imposed frequency. A steady component produced by rectification can instead shift the circuit’s operating point. As the circuit approaches the onset of self-sustained oscillation (a Hopf bifurcation), the oscillation evoked by a brief perturbation decays more slowly, and resonant amplification grows. Near this onset, the neural mass models used here reduce locally to the same normal form, the Stuart–Landau oscillator [10]. If the steady component carries the circuit across the onset, the circuit can oscillate at its own frequency even under a single unmodulated carrier.

Somatic charging attenuates kHz fields, with the response also depending on cable geometry and field coupling [11, 12]. Esmaeilpour et al. [13] already modeled TI sensitivity using a short, axon-like membrane time, distinguishing sensitivity from selectivity mediated by network adaptation. Cohen et al.’s conducting periaxonal space separates nodal and internodal voltage dynamics and supports saltatory conduction [14]; nodes and the sodium-channel-rich axon initial segment (AIS) are candidate fast access sites [15]. We represent such a route by a short effective membrane time, whose field-to-polarization transfer requires calibration.

Detection requires a nonlinear response to the induced membrane polarization. Mirzakhalili et al. [8] demonstrated subthreshold frequency mixing at the nodes of Ranvier in a modified McIntyre–Richardson–Grill (MRG) model of a myelinated axon with Hodgkin–Huxley ion-channel dynamics. Cortical-neuron models also show axonal excitation and conduction block at higher field amplitudes [16]. Luff et al. [17] recorded subthreshold oscillations at the difference frequency in individual neurons, including carriers near 5 kHz. Mixing persisted during synaptic blockade but was suppressed by blocking tetrodotoxin-sensitive sodium channels. These findings establish an intrinsic cellular detection mechanism, although its subcellular location remains unresolved. At the population level, smooth nonlinear responses can be described by a second-order expansion of the input–output relation, and a static firing-rate curve already mixes frequencies through its curvature. In the Jansen–Rit (JR) model, the curvature of the pyramidal sigmoid generates both the beat-frequency component and the steady component at weak stimulation.

Amplification determines how strongly the generated difference-frequency component modulates neuronal activity. In single neurons, intrinsic currents such as the hyperpolarization-activated current *I*_*h*_ and the M-type potassium current *I*_*M*_ can produce membrane resonance [18]. In models of hippocampal CA1 pyramidal cells and four interneuron types, de Palma Aristides et al. [19] found that modulated stimulation outperformed a single carrier only near firing threshold when the beat matched the compartment’s resonance. Distributed synaptic drive abolished this advantage while preserving frequency selectivity. In networks, recurrent excitatory–inhibitory interactions generate collective resonances [20, 21, 22]. In brain slices, pyramidal and parvalbumin (PV) neurons respond differently to TI. After synaptic blockade, fewer pyramidal cells preferred modulated fields over equal-peak unmodulated fields [23]. Computational studies also support a contribution of network dynamics to TI responses [24, 13]. Recent reviews discuss these mechanisms [25, 26]. At field strengths achievable in humans, recordings in non-human primates show weaker effects of TI than of direct low-frequency stimulation, mainly in spike timing rather than mean firing rate [27].

Here, we develop the receiver framework illustrated in Fig. 1, in which nonlinear cellular mixing is followed by amplification through recurrent network dynamics, extending previous models of endogenous cross-frequency coupling [28, 29]. Our approach is formulated at the population level and addresses weak, subthreshold modulation of ongoing neuronal activity, which may already include spiking, as expected for TI in humans. Direct excitation by the carrier and conduction block [30, 31, 32] fall outside the scope of this perturbative description. We also consider finite-amplitude stimulation in network simulations to explore the response beyond the weak-stimulation regime.

**Figure 1:**
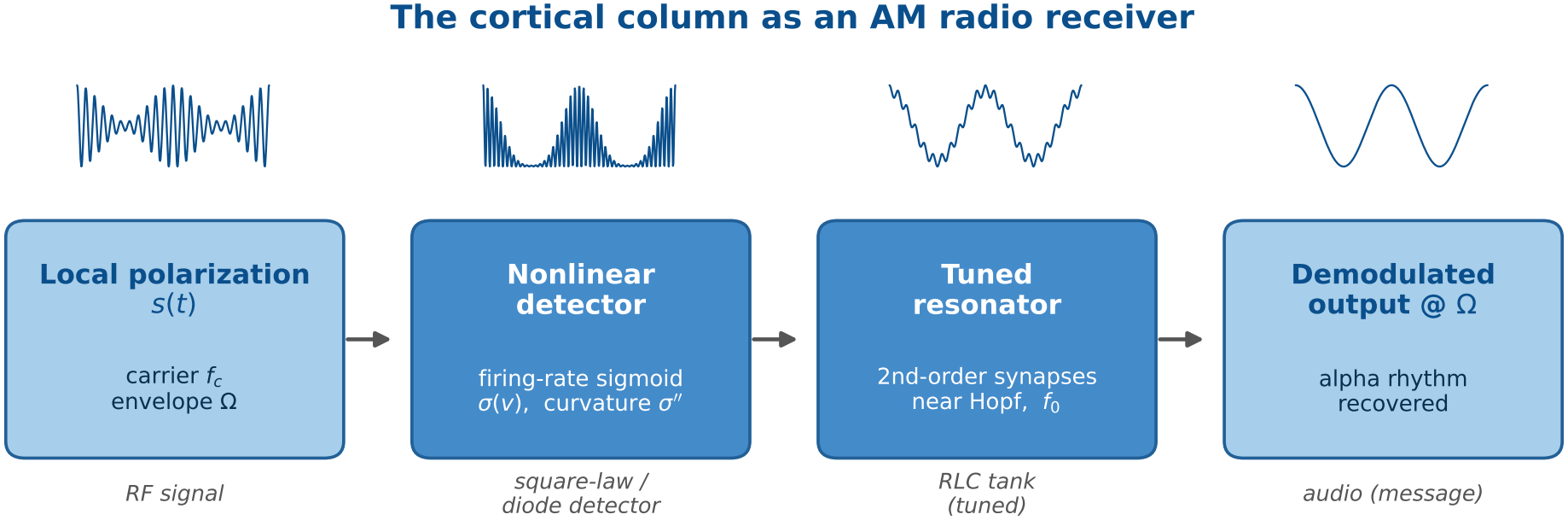
The cortical column as a tuned receiver. Access converts the applied electric field into local membrane polarization. The nonlinear detector generates a low-frequency component at the beat angular frequency Ω from a carrier near *f*_*c*_. The recurrent network amplifies this component selectively when Ω/(2*π*) is close to its natural frequency *f*_0_. The diagram shows the detection and amplification stages, with detection modeled by a static sigmoid. In a conventional AM receiver, the tuned circuit selects the carrier before detection [9]; here the resonant circuit amplifies the low-frequency component produced by the detector.

Nonlinear detection generates a beat-frequency source and a steady (DC), zero-frequency source, although the applied field contains neither component. For weak static quadratic detection, the beat source follows the carrier-polarization product and the DC source follows their summed squares. Cassarà et al. showed that this product law fixes the spatial pattern of the beat at fixed field geometry, coupling, and neural state, so that changing the current ratio only rescales it [33]. What is new here concerns the fate of both sources in neural tissue, followed across a JR neural mass column, the exact mean field of quadratic integrate-and-fire (QIF) neurons, and its spiking network.

At the reference JR operating point, polarizations of 0.1–0.3 mV per carrier produce TI sources about 2–5% as large as those from transcranial alternating-current stimulation (tACS) or transcranial direct-current stimulation (tDCS) at the same polarization per carrier. Near the onset of spontaneous oscillations, resonance amplifies the beat. The same linear gain applies to tACS at the beat frequency for a common network state and input pathway. In the weakly driven JR column, firing rate varies mainly at the beat frequency, with little change in its mean.

A single carrier can also generate a DC source. Its sign depends on the state of the detecting population and is unchanged by a reversal of field polarity. At fixed synaptic input, the QIF mean-rate shift follows the curvature of the rate curve for slow carriers and its slope for fast ones, so it can reverse with carrier frequency. In homogeneous, isotropic tissue with uniform coupling and uniform scalar detection, the magnitude of the quadratic DC source has no strict interior maximum. At stronger input the steady shift destabilizes the averaged QIF equilibrium. Both TI and a single carrier matched in root-mean-square input current induce gamma oscillations in the mean field.

Where TI acts depends on which feature of the field the tissue detects: in one realistic head model, changing the current ratio moves the envelope and mean-square centroids in opposite directions within the hippocampus. These results yield falsifiable predictions: amplitude scaling, harmonic content, and equal-RMS controls test the detector laws and separate steady from beat responses. The size of these effects in vivo depends on the field-to-detector transfer at kHz frequencies, which remains to be calibrated. Within that limit, the modeled cortical column behaves as a tuned receiver whose response is set in turn by access, detection, and gain.

### 1.2 Background

#### 1.2.1 The population firing-rate function as a nonlinear detector

A neural mass model describes a population through averaged variables [10, 34]. In the Jansen–Rit (JR) family, a linear synaptic filter converts presynaptic firing rate *r* into postsynaptic potential *u*,

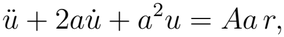

with inverse synaptic time *a* (s^−1^) and postsynaptic potential (PSP) gain *A* (mV); inhibitory synapses use *b* and *B* in the same respective units. The sum of the postsynaptic potentials defines the mean input *v*, which is transformed into the population firing rate through a static nonlinear transfer function [35],

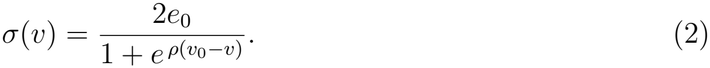

Here 2*e*_0_ is the maximum rate, *v*_0_ the inflection voltage, and *ρ* the inverse voltage scale (s^−1^, mV, and mV^−1^, respectively). Primes denote derivatives with respect to the voltage *v*. A nonzero curvature of the transfer function enables nonlinear frequency mixing, while its slope determines the local response to small perturbations and contributes to the recurrent network gain. The JR cortical column model consists of three interacting neuronal populations: pyramidal cells, excitatory interneurons, and inhibitory interneurons. The polarization induced by the electric field is introduced as an additional input to the sigmoidal transfer function of the pyramidal population. The local field potential (LFP) proxy is *v* = *y*_1_ − *y*_2_, where *y*_1_ and *y*_2_ represent the excitatory and inhibitory postsynaptic potentials received by the pyramidal population, respectively. The external input firing rate is denoted by *p* (s^−1^), and *C* is a dimensionless parameter that scales the connectivity between populations. Figure 2 locates the field input, nonlinear detector, and recurrent amplifier in the JR and QIF circuits.

**Figure 2:**
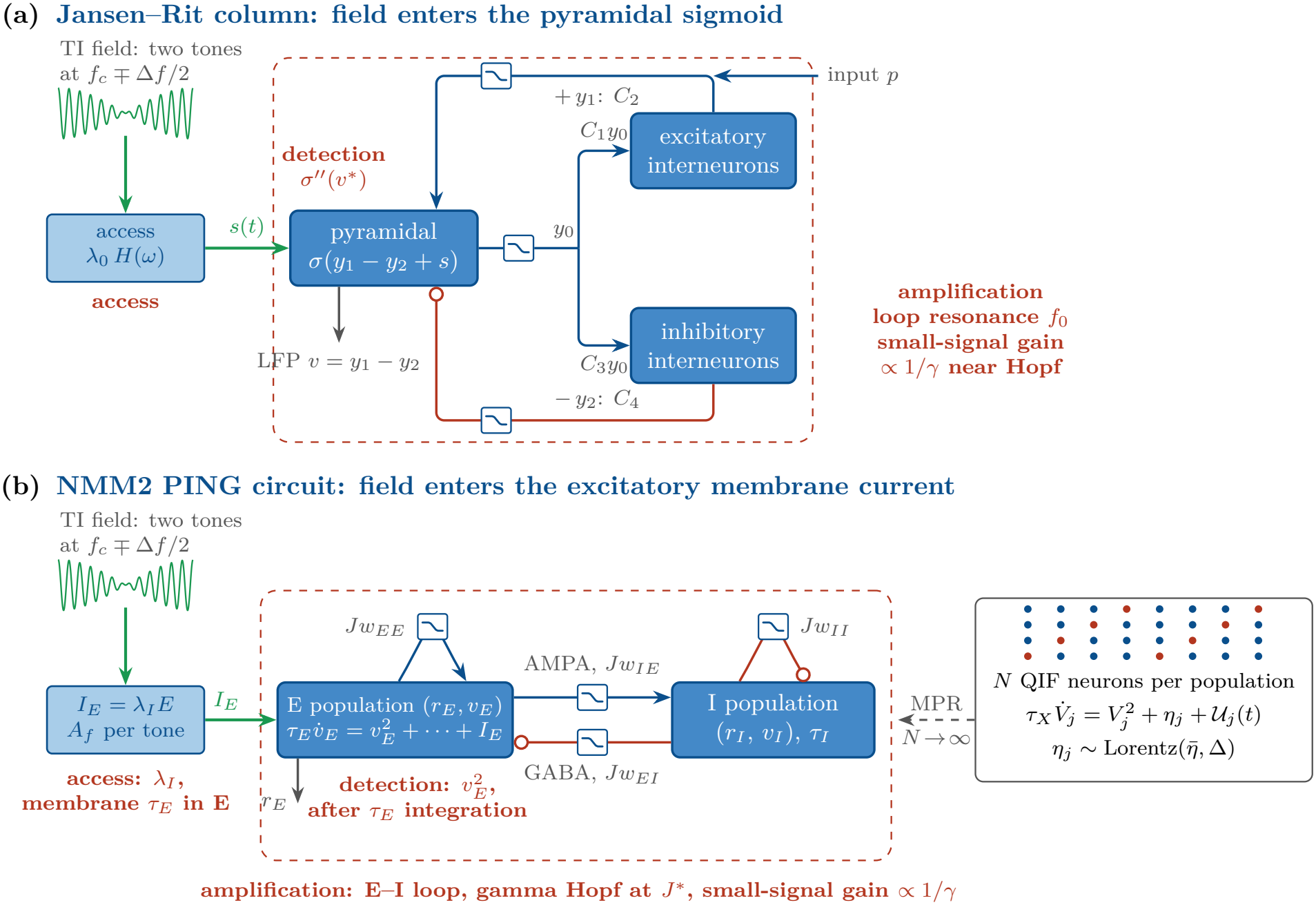
Access, detection, and amplification in the two circuits. *(a)* JR: access, coupling *λ*_0_ times filter *H*(*ω*), converts the field to polarization *s*, and sigmoid curvature mixes the tones. *(b)* NMM2 PING: current *I*_*E*_ = *λ*_*I*_*E* (field *E*, coupling *λ*_*I*_) enters the excitatory membrane; 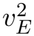, the squared mean voltage, mixes its excursions. The inset shows the QIF neurons whose infinite-population limit gives this exact mean field. Low-pass symbols mark second-order synapses (*h*_*e*_, *h*_*i*_ in a; AMPA and GABA with times *τ*_*a*_, *τ*_*g*_ in b). They suppress carriers more strongly than the generated beat and transmit the DC component. Dashed frames enclose recurrent amplifiers, with small-signal gain proportional to inverse modal damping 1/*γ* near the relevant Hopf. Blue: excitation; red: inhibition; green: field input.

#### 1.2.2 Beat-frequency generation through quadratic detection

We adopt the quasistatic approximation for the extracellular electric field *E* (V/m), while accounting for the finite charging time of the neuronal membrane. The resulting effective polarization *s* (mV) is introduced as an additional input to the sigmoidal transfer function of the neuronal population,

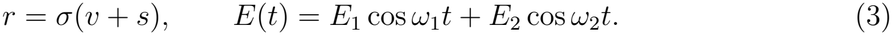

Different neuronal compartments (soma, dendrites, AIS, nodes of Ranvier, and axon terminals) contribute parallel inputs to the effective polarization, each with its own field-to-membrane coupling and response time. For two carriers (tones) with closely spaced frequencies centered at *ω*_*c*_ = 2*πf*_*c*_,

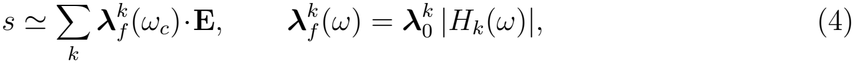

where 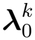 is the static polarization vector of compartment *k* (with units of length), and *H*_*k*_(*ω*) is its frequency-dependent access filter [10, 36]. This expression assumes that the polarizations induced in the different compartments are in phase; otherwise, their complex-valued contributions must be summed. When a single compartment dominates the response, the effective coupling reduces to *λ*_*f*_ = *λ*_0_ |*H*|, and the polarization amplitude associated with each carrier is given by *ε*_*j*_ = *λ*_*f*_ (*ω*_*j*_)*E*_*j*_. Keeping these polarization amplitudes fixed allows us to study detection and amplification independently of access. For a fixed applied electric field, however, the polarization amplitudes depend on frequency through the access filter *H*.

If access is sufficiently fast compared with the oscillation periods of both carriers, then |*H*(*ω*_*j*_)| ≈ 1 and *λ*_*f*_ ≈ *λ*_0_. At the AIS, introducing the polarization *s* into the sigmoidal function *σ*(*v* + *s*) is equivalent to shifting the effective spike-initiation threshold from *v*_0_ to *v*_0_−*s*, without requiring the polarization to propagate back to the soma. However, both the relationship between the local AIS polarization and the effective input *s* and the associated response time require calibration. The validity of a static nonlinear detector further requires that its intrinsic relaxation time be sufficiently short compared with the carrier oscillation period.

Expanding the sigmoidal transfer function around the membrane potential in the absence of stimulation, *v*^∗^ (mV) [29], gives 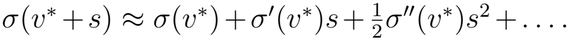The quadratic term provides the leading contribution to frequency mixing when |*s*| ≪ 1/*ρ* ≈1.8 mV and *σ*″(*v*^∗^) ≠ 0, whereas larger polarization amplitudes require consideration of the full nonlinear transfer function. The linear term preserves the original carrier frequencies, while the quadratic term generates new frequency components through the identity 2 cos *ω*_1_*t* cos *ω*_2_*t* = cos Ω*t* + cos(*ω*_1_ + *ω*_2_)*t*. Averaging over the fast carrier oscillations allows us to isolate the low-frequency components before considering their amplification by the recurrent network. Synaptic filtering strongly attenuates the remaining high-frequency components downstream of detection. Using 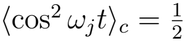, we obtain

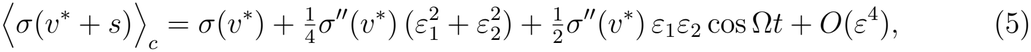

where *ε* denotes a characteristic small amplitude of the carrier-induced polarizations. In addition to the baseline firing rate *σ*(*v*^∗^), the quadratic term generates two contributions, which act as sources for the recurrent network: a DC component, the DC source, proportional to the sum of the squared polarization amplitudes, and an oscillatory component at the beat frequency, the beat-frequency source, proportional to their product. The signed amplitude of the latter (in s^−1^) is given by

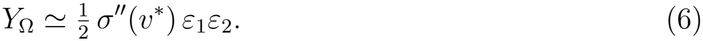

Throughout this work, ≃ denotes an approximation that retains the leading-order contribution in the polarization amplitudes.

Under certain symmetry or cancellation conditions, the second-order contribution may vanish, in which case higher-order nonlinear terms become relevant. The static detector predicts a quadratic dependence on the polarization amplitudes, a vanishing source at the inflection point of the transfer function, and independence from the carrier frequencies for fixed polarization amplitudes. However, for a given applied electric field, membrane polarization generally decreases as the carrier frequency increases. Consequently, higher field amplitudes are required to generate a given beat-frequency component, consistent with the carrier-frequency dependence of stimulation thresholds reported in previous studies [30, 31].

#### 1.2.3 Spatial distributions of envelope and quadratic maps

Envelope following and quadratic detection assign different spatial doses to the same applied electric field. At a given position **x**, let *ε*_*j*_(**x**) denote the signed membrane polarization amplitude induced by carrier *j* along a fixed direction. The envelope of the resulting membrane polarization is given by

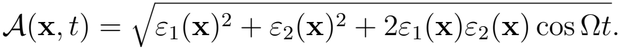

At each spatial location, applying a low-pass filter (LPF) to the squared membrane polarization *s*^2^ removes the high-frequency components, yielding

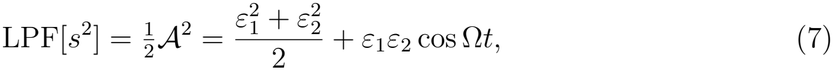

where we have omitted the spatial dependence of the polarization amplitudes for simplicity. The low-pass signal *A*^2^/2 has mean 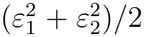 and a single oscillatory component at Ω. The envelope itself is nonsinusoidal. For two carriers with equal polarization amplitudes *ε*_1_ = *ε*_2_ = *ε* > 0, the envelope takes the form of a rectified cosine, *A*(*t*) = 2*ε*| cos(Ω*t*/2)|. The conventional TI map characterizes the spatial distribution of the envelope excursion, defined as the difference between its maximum and minimum values over time, *M*[*y*] ≡ max_*t*_ *y* − min_*t*_ *y* [6].

Table 1 distinguishes the geometric properties of the stimulation from the response of the nonlinear detector, with overbars denoting averages over one beat period. An ideal envelope follower with gain *c*_1_ produces an output *c*_1_*A*, whereas, under weak stimulation, a smooth nonlinear transfer function *g* with nonzero curvature generates a leading-order contribution given by *g*″(*v*^∗^)*A*^2^/4 (*g* = *σ* in the JR model). The mean-square polarization, 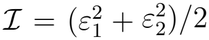, is always nonnegative and therefore does not, by itself, indicate whether neuronal activity is enhanced or suppressed. Similarly, the envelope-excursion map does not by itself specify the mean output. Envelope following is itself an assumption about the neuronal response.

**Table 1:** Envelope and quadratic maps at the same position **x.** The first four rows give geometric quantities before detector gain; the last gives the DC source after gain, before recurrent feedback. Its sign depends on the detector. Averaging the slow signal over a beat period gives its mean. Excursion means maximum minus minimum, not Fourier amplitude.

|  | Envelope following | Quadratic detection |
|---|---|---|
| Slow signal | $\mathcal{A}(\mathbf{x}, t)$ | $\frac{1}{2}\mathcal{A}(\mathbf{x}, t)^2$ |
| Mean before gain | $\overline{\mathcal{A}}(\mathbf{x})$ | $\mathcal{I}(\mathbf{x}) = \frac{\varepsilon_1^2 + \varepsilon_2^2}{2}$ |
| Modulation excursion | 2 min(\|*ε*<sub>1</sub>\|, \|*ε*<sub>2</sub>\|) | 2\|*ε*<sub>1</sub>*ε*<sub>2</sub>\| |
| Units before detector gain | mV | mV<sup>2</sup> |
| Signed DC source (output units) | $c_1\overline{\mathcal{A}}$ | $Y_{\mathrm{DC}} = \frac{1}{2}g''(v^*)\mathcal{I}$ |

The two excursion maps in Table 1 are related at each spatial location by

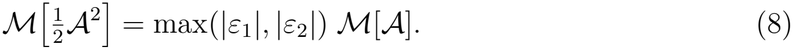

Thus, the quadratic map can be obtained from the envelope map by weighting it locally by the larger of the two polarization amplitudes. Both maps can have a central maximum, although the quadratic profile shown in Fig. S13a is broader. A larger dominant polarization in superficial regions degrades deep contrast. For example, if (*ε*_1_, *ε*_2_) = (10, 1) in a superficial region and (0.5, 0.5) in a deep region, the ratio between the superficial and deep excursions is 2 for the envelope map and 40 for the quadratic map. Conversely, a sufficiently small polarization induced by the second carrier can instead suppress the superficial product. The actual contrast depends on the spatial patterns and orientations of the two vector fields, and on any spatial variation of their coupling to the membrane.

For fixed electrode pairs and carrier frequencies, and assuming a linear field-to-membrane coupling, fixed projection directions, and an unchanged neuronal operating state, the polarization amplitude induced by each carrier can be expressed as 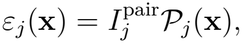 where 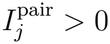is the peak current injected through electrode pair *j* (mA), and *P*_*j*_(**x**) is the signed membrane polarization per unit injected current (mV/mA). The excursion of *A*^2^/2 is then

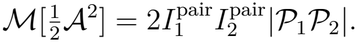

Changing the ratio between the injected currents therefore rescales the quadratic beat map without displacing its maxima or modifying the normalized maps and the target-to-reference ratios [33]. The common current factor is preserved for fixed detector coefficients and linear propagation, even when mixing is dynamic and gains are heterogeneous, and when a detector combines input from several compartments (Supplementary Material, §S1.1). Steering the beat map requires a change in the spatial shape of a carrier field, for example by redistributing current among electrodes at one frequency.

Changing the ratio between the injected currents can nevertheless modify the spatial distribution of the beat response through the DC source, in which 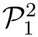 and 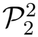 are weighted by the squares of their respective currents. The resulting changes in the local neuronal operating points can alter both nonlinear detection and recurrent amplification, violating the fixed-state assumption made above. Threshold-dependent responses also fall outside the weak quadratic regime, whereas the spatial steering law based on 2 min(|*ε*_1_|, |*ε*_2_|) assumes that the neuronal response follows the envelope.

The product law permits an interior beat maximum. However, the spatial distribution of the neuronal response also depends on the local properties of the detector and the recurrent network gain (Eq. (10)). Network resonance can therefore enhance the response in regions where the product of the carrier polarizations is small, but cannot amplify the beat where its source is zero.

The scalar maps use a common fixed projection, *ε*_*j*_ = ***λ*** · **E**_*j*_ with tone fields **E**_*j*_; the beat changes phase when either projection changes sign.

#### 1.2.4 State-dependent sign of the DC source

Quadratic detection transforms the nonnegative mean-square polarization into a DC source whose sign depends on the neuronal operating point. The recurrent network then determines how this source affects the mean neuronal activity. By DC source we mean the stimulation-induced steady (zero-frequency) part of the detector output; the applied electric field itself contains no DC component. For two carriers with equal polarization amplitudes *ε* > 0, the mean values of *A* and *A*^2^/2 are 4*ε/π* and *ε*^2^, respectively, before accounting for the corresponding detector gains (Supplementary Material, §S3.1). Both ideal detectors can generate a nonzero mean output even in the presence of a single carrier, although no beat-frequency component is generated. Adaptation can further modify the resulting mean firing-rate response.

The static JR source is

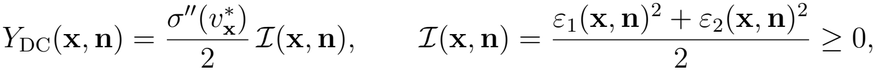

where 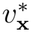 is the local neuronal operating point in the absence of stimulation and **n** is the common unit vector defining the neuronal orientation. Convex and concave firing-rate transfer functions generate positive and negative DC sources, respectively, whereas the quadratic contribution vanishes at the inflection point and becomes negligible in the saturation regions. Reversing the direction of either carrier field or the neuronal orientation **n** leaves the squared polarization amplitudes unchanged. Other orientations may change the magnitude of the DC source but not its sign, provided that the local curvature remains unchanged. Figure S13c illustrates both positive and negative DC sources using a common positive normalization factor. At the JR operating point held fixed in the coupling sweep, *v*^∗^ = 8.30 mV, the DC source generated by the detector reduces the local firing rate because *σ*″(*v*^∗^) < 0. This relationship between curvature and the sign of the DC source applies to static nonlinear detection. However, the intrinsic dynamics of the detector and recurrent network interactions can modify the sign of the resulting mean firing-rate change. The same dependence on the neuronal operating point enters the multitone sigmoid expansion that describes the mixing of endogenous activity into the infraslow band (< 0.1 Hz) in coupled JR models [37].

The Population Excitation–Inhibition Index (PEIX) [28] quantifies the signed departure of the sigmoid slope at the operating point from its maximal value, taking positive values above the inflection point and negative values below it. Its mathematical definition and its relationship to the curvature of the transfer function are provided in Appendix B.1.

Changes in the operating point *v*^∗^ can therefore modify both the magnitude and the sign of the DC source generated by the static detector in the JR model. For dynamic detectors, the nonlinear response coefficients and susceptibilities also depend on the neuronal operating state, but their sign cannot generally be inferred from the PEIX. Systematically varying the neuronal operating point isolates detection only if the recurrent network gain is also measured.

Averaging over the carrier oscillations preserves the cross term at the beat frequency, whereas averaging over one beat period removes this term, leaving only the sum of the squared polarization amplitudes, so that the two carriers add in the mean without cross-frequency cancellation. For static quadratic detection, provided that *Y*_DC_ ≠ 0, the ratio between the amplitude of the beat-frequency source and the magnitude of the DC source satisfies

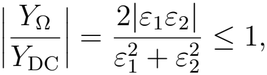

with equality when both polarization amplitudes have the same magnitude. This ratio is independent of any multiplicative access factor common to both carriers. In the example of superficial and deep stimulation presented in §1.2.3, the mean-square polarization ℐ is 50.5 in the superficial region and 0.25 in the deep region, giving a ratio of 202. The corresponding ratios between the beat-frequency and DC sources are 0.20 and 1, respectively.

In a homogeneous, isotropic, source-free conducting region, the electric potentials *ϕ*_*j*_ satisfy Laplace’s equation. Consequently, the components of the electric fields **E**_*j*_ = −∇*ϕ*_*j*_ and the corresponding membrane polarizations *ε*_*j*_ = ***λ*** · **E**_*j*_ are also harmonic, provided that the coupling vector ***λ*** is spatially constant. The mean-square polarization ℐ therefore satisfies ∇^2^ℐ = ∑_*j*_ |∇*ε*_*j*_|^2^ ≥ 0, making it a subharmonic function: its value at any point is at most its average over any ball centered at that point and contained in the region. It therefore cannot exhibit a strict interior maximum. If the region is bounded and ℐ extends continuously to its boundary, ℐ attains its maximum there. The boundary can include interfaces between tissues of different conductivities. For a spatially constant and nonzero quadratic detection coefficient, the same restriction applies to |*Y*_DC_|. When the curvature of the transfer function is negative, the most negative value of the DC source is therefore attained on the boundary. Spatial variations in field-to-membrane coupling, neuronal orientation, or detector coefficients introduce additional spatial weighting that may invalidate this restriction. Furthermore, this result does not extend to the physiological mean response or to multicompartment detectors whose DC response is described by an indefinite quadratic form.

The mean value of the envelope is also a subharmonic function, since, at each beat phase, the envelope can be expressed as the norm of a vector of harmonic components, and averaging over the beat period preserves this property (Supplementary Material, §S3.1). In contrast, the Laplacian of the product of the two carrier polarizations,

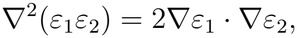

can take either positive or negative values. Under the assumptions of this homogeneous scalar model, the restriction therefore does not apply to the oscillatory component, which can have a strict interior maximum (Supplementary Material, §S3.1), whereas neither the mean envelope nor the mean-square polarization can. Interior selectivity must then come from the oscillatory response, not from either mean map.

With isotropic orientations and orientation-independent access and curvature, orthogonal fields cancel the averaged beat while retaining steady intensity (Supplementary Material, §S3.2).

An unmodulated carrier with the same local RMS polarization as the two-carrier TI signal generates the same second-order DC component, provided that the DC mixing coefficient is the same at all the carrier frequencies involved. This provides the rationale for the equal-RMS unmodulated carrier used as a control in §2.6. For a dynamic detector, this equivalence requires that the DC mixing coefficient remain approximately constant over the relevant range of carrier frequencies.

#### 1.2.5 Comparison with tDCS and tACS

We compare the DC and beat-frequency sources generated by TI with those induced by tDCS and tACS at the angular frequency Ω, respectively. To ensure a consistent comparison, we consider the membrane polarizations at the input of the same sigmoidal transfer function. For two TI carriers with equal polarization amplitudes *ε*_1_ = *ε*_2_ = *ε* > 0, we obtain

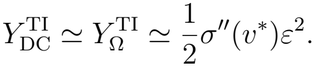

By contrast, a constant membrane polarization *ε*_D_ or a sinusoidal polarization *ε*_A_ cos Ω*t* generates, to leading order,

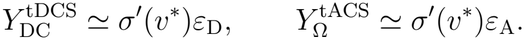

Here, *ε*_D_ can be positive or negative, whereas a negative value of *ε*_A_ corresponds to a phase shift of *π*. Equating the corresponding components yields the equivalent membrane polarization required for direct stimulation to reproduce either of the two TI-generated components,

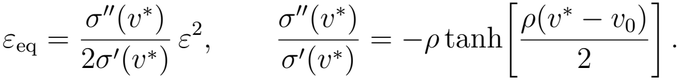

The ratio between the second and first derivatives of the sigmoidal transfer function depends on its steepness and the neuronal operating point, but is independent of the maximum firing rate. At the inflection point, the second-order contributions generated by TI vanish, whereas the linear source of direct stimulation, *σ*′(*v*^∗^)*ε*, is largest.

For the JR parameters *ρ* = 0.56 mV^−1^, *v*_0_ = 6 mV, *e*_0_ = 2.5 s^−1^, and the reference operating point *v*^∗^ = 8.30 mV, *σ*′≈ 0.47 s^−1^mV^−1^ and *σ*″≈ −0.15 s^−1^mV^−2^. When the amplitude of the direct polarization is equal to that induced by each TI carrier, the ratio between the magnitudes of the TI-generated and direct stimulation sources is |*ε*_eq_| /*ε* ≈0.16 *ε*/(1 mV). This ratio is 1.6% for *ε* = 0.1 mV and 4.8% for *ε* = 0.3 mV, corresponding to approximately 2–5%. At 0.3 mV per TI carrier, the unrounded derivative ratio gives an equivalent direct polarization of −0.0143 mV, or −14.3 *µ*V. The negative sign corresponds to a reduction in the local firing rate at the detector level for tDCS and a phase shift of *π* for tACS relative to the TI beat reference.

If the comparison is based instead on the maximum amplitude of the combined TI signal, the direct polarization amplitude is 2*ε*, reducing the previously obtained source ratios by a factor of two. Matching the RMS polarization requires a tACS amplitude of 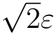or a tDCS magnitude of *ε*, since the RMS polarization of the TI signal is *ε*. Under these conditions, the quadratic DC source generated by tACS, 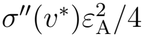, is equal to that generated by TI for the static detector considered here. However, equal currents injected through the electrodes do not necessarily produce equal membrane polarizations, since the field-to-membrane coupling differs among DC, beat, and carrier frequencies and among entry compartments. For the same network state and detector entry point, equivalent DC sources undergo the same network amplification at zero frequency, whereas equivalent oscillatory sources generated by TI and tACS undergo the same amplification at the angular frequency Ω. The network gain at these two frequencies is generally different. Moreover, nonlinear rectification of the amplified oscillatory response to TI can generate an additional change in the mean firing rate. Consequently, the ratios between the components generated at the detector level cannot be directly extrapolated to the relative magnitude or spatial distribution of the resulting physiological responses.

#### 1.2.6 Amplification: the synaptic low-pass and the network resonance

Synaptic filtering attenuates the high-frequency carrier components after the nonlinear detector has generated the beat-frequency component. In the JR model, each excitatory synapse is described by the transfer function *H*_*s*_(*ω*) = *Aa*/(*iω* + *a*)^2^, where *A* is the post-synaptic potential gain. This second-order low-pass filter has a characteristic frequency *a*/(2*π*) ≈ 16 Hz. Relative to its zero-frequency gain, the filter transmits approximately 70% of the amplitude of a 10 Hz component, but only about 2.5% of that of a 100 Hz component. Unless the carrier frequencies excite a mode of the network that responds at the carrier frequency, the recurrent network therefore responds predominantly to the low-frequency components generated by the nonlinear detector.

The recurrent circuit selectively amplifies the beat-frequency component generated by the nonlinear detector. Linearizing the JR model around its fixed point yields a dominant pair of complex conjugate eigenvalues, *µ*_*±*_ = −*γ*±*iω*_0_, where *γ* is the damping rate and *ω*_0_ is the angular frequency of the corresponding oscillatory mode. As the system approaches a simple Hopf bifurcation from the stable-focus side, *γ* → 0^+^ and the quality factor *Q* = *ω*_0_/(2*γ*) increases. Approximating the complex susceptibility *G* by a two-pole transfer function with a constant numerator gives

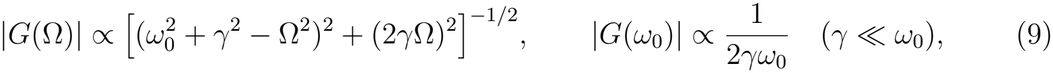

so that the corresponding power spectrum exhibits an approximately Lorentzian resonance peak near *ω*_0_, with the amplitude of the susceptibility increasing as 1/*γ* as the system approaches the Hopf bifurcation, provided that the oscillatory mode couples to both the input and the measured output.^1^ This linear-response law holds for weak stimulation and requires that the fixed point remain stable after the rectified mean shift. Beyond the Hopf bifurcation, the network can sustain autonomous oscillations, and entrainment instead means phase locking of these oscillations to the periodic drive.

Let *D* denote the coefficient characterizing the generation of the beat-frequency component by the nonlinear detector. For the JR model, 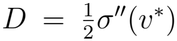, corresponding to half the local curvature of the sigmoidal transfer function. Combining the three stages of access, detection, and amplification yields

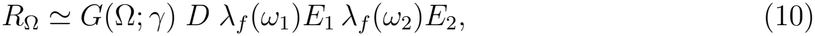

Here, *λ*_*f*_ determines the membrane polarization induced by each carrier, *D* converts the product of these polarizations into a beat-frequency source, and *G* determines the complex observed response of the recurrent network to this source, with measured amplitude *A*_Ω_ = |*R*_Ω_|. In the JR model, *G* describes the network response to the firing-rate modulation generated by the nonlinear detector. For a static detector, *D* is independent of the carrier frequencies at fixed polarization, whereas for a dynamic detector it can depend on both carrier frequencies (Supplementary Material, §S2.1). A sweep of the carrier frequencies and a sweep of the beat frequency therefore constrain different stages, rather than a single effective gain.

Resonant amplification requires the prior generation of a component at the beat frequency. A system close to a Hopf bifurcation can be modeled by the cubic normal form, the Stuart–Landau equation (Supplementary Material, §S2.7, Eq. (S8)). Under additive forcing around the zero-amplitude equilibrium, this model contains no quadratic nonlinear term and therefore does not support second-order frequency mixing. A large resonant susceptibility is thus not sufficient to ensure the generation of a beat-frequency component. Nonlinear input maps or readouts must be specified separately. Consistent with this distinction, the calibrated noise-free Stuart–Landau networks studied in [38] exhibited negligible infraslow BOLD power when rate transmission and readout were linear.

#### 1.2.7 Dependence of carrier-induced polarization on membrane dynamics

The independence of static nonlinear detection from the carrier frequencies at fixed polarization amplitudes does not imply that the response is independent of frequency for a fixed applied electric field. As a simple isopotential model of access, we consider the transfer function *H*_*m*_(*ω*) = 1/(1+*iωτ*_*m*_), where *τ*_*m*_ is the effective membrane time constant. This transfer function describes the response of an isopotential passive membrane to an injected current, whereas the response of a spatially extended neuron to an extracellular electric field may exhibit a different frequency dependence. For two carriers with closely spaced frequencies, the membrane polarization amplitudes undergo approximately the same attenuation. Since the quadratic detector generates a beat-frequency component proportional to the product of these amplitudes, we obtain

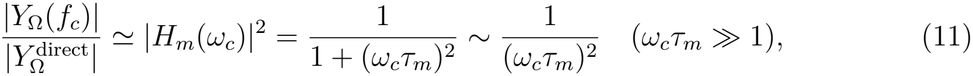

where *Y*_Ω_^direct^ denotes the beat-frequency component that would be generated with the same static field-to-membrane coupling but without frequency-dependent attenuation. This filtering process should be incorporated either into the field-to-membrane transfer function or explicitly into the membrane dynamics used to calculate the polarization, but not into both.

For an illustrative somatic membrane time constant of *τ*_*m*_ = 16 ms, the attenuation factor |*H*_*m*_|^2^ is approximately 10^−4^, 2.5 × 10^−5^, and 10^−6^ at carrier frequencies of 1, 2, and 10 kHz, respectively. Assuming a much shorter effective time constant of 0.2 ms, the corresponding attenuation factors are 0.39 and 0.14 at 1 and 2 kHz, respectively (Fig. S5). However, this frequency-dependent response has not been experimentally characterized at the AIS or nodes of Ranvier under TI stimulation. For a sufficiently long passive cable with a sealed end exposed to a uniform axial electric field [39], the membrane polarization at the cable end follows the normalized transfer function *H*_cable_(*ω*) = (1 + *iωτ*_*m*_)^−1/2^ (Supplementary Material, §S1.1). The corresponding attenuation factor for quadratic detection is therefore

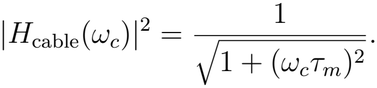

For *τ*_*m*_ = 16 ms, this gives factors of approximately 10^−2^ at 1 kHz and 10^−3^ at 10 kHz, that is, less attenuation than in the isopotential membrane model.

In the QIF model, the frequency-dependent membrane response is already incorporated into the equation governing the membrane potential, so no additional membrane filter is required when stimulation is introduced as a current. A shorter effective membrane time constant reduces the attenuation of the carrier-induced polarizations but does not determine the efficiency of nonlinear detection or the magnitude of recurrent amplification.

#### 1.2.8 Dynamic detection in an exact mean-field model

Consider an infinite population of all-to-all coupled QIF neurons with Lorentzian-distributed intrinsic excitabilities. On the Lorentzian manifold, the Montbrió–Pazó–Roxin (MPR) equations exactly describe the population firing rate *r* and the principal-value mean of the dimensionless membrane potential *v* [40]. Incorporating synaptic dynamics into these equations yields a second-generation neural mass model (NMM2) [41, 42]. As shown below, when the synaptic input is held fixed, the DC response generated by weak carrier stimulation follows the curvature of the stationary firing-rate function at low carrier frequencies and its slope at high carrier frequencies. The rate and voltage obey

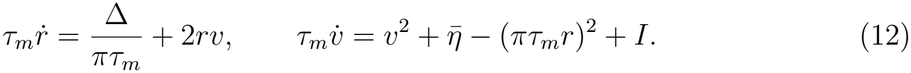

Here, *τ*_*m*_ is the membrane time constant, dots denote derivatives with respect to physical time, 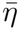 and Δ > 0 are the center and half-width of the intrinsic excitability distribution, respectively, and *I* is the dimensionless input, which includes the recurrent synaptic contribution when present. For a constant total input *Q* = 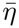 + *I*, the equilibrium solution satisfies *v* = −Δ/(2*πτ*_*m*_*r*), and the stationary firing rate is given by [41]

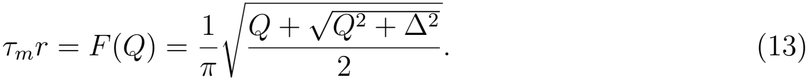

Primes on *F* denote derivatives with respect to the total input *Q*. Below the inflection point at 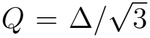, the positive curvature of *F* reflects the progressive recruitment of neurons as they cross their firing threshold. Above the inflection point, the negative curvature reflects the square-root dependence of the firing rate of active neurons on their input. This nonlinear input-output relationship is intrinsic to the neuronal population and does not require recurrent interactions. Unlike the sigmoidal transfer function of the JR model, the stationary firing rate of the QIF population is not bounded from above.

For a constant input, the population firing rate *r* and mean membrane potential *v* relax toward their equilibrium values on a characteristic timescale *τ*_rel_. When the input varies on a synaptic timescale *τ*_*s*_ ≫ *τ*_rel_, the population dynamics can be approximated by the quasistatic relation *r* ≃ *F* (*Q*)/*τ*_*m*_ [41, 42]. The synaptic variables retain their own dynamics and determine the instantaneous input to the population (Eq. (B6), Appendix B). For this quasistatic approximation to remain valid in the presence of the carrier signals, the additional condition *ω*_*c*_*τ*_rel_ ≪ 1 must be satisfied. A neuronal population can therefore respond quasistatically to slowly varying synaptic inputs while exhibiting a frequency-dependent response to stimulation in the kHz range. Recurrent networks of excitatory and inhibitory neurons exhibit resonance without intrinsic cellular resonance [20, 21]. Oscillatory modes arising from synaptic and recurrent network dynamics persist in the limit of fast membrane dynamics, whereas those relying on finite membrane response times may disappear. The steady-state response of the population rate to an applied field, including its recurrent gain, is derived in the Supplementary Material (§S2.3).

Outside the adiabatic regime, the quadratic term in the membrane potential equation mixes the carrier frequencies, generating low-frequency contributions that drive the population firing rate. For an uncoupled population subjected to a weak sinusoidal current *I*_ac_ cos *ωt*, the change in the mean firing rate can be expressed, to leading order, as 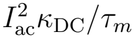. In the low-frequency limit, the rectification coefficient approaches *κ*_DC_ → *F*′′(*Q*)/4, whereas in the high-frequency limit it behaves as *κ*_DC_ ∼ *F* ′(*Q*)/[2(*ωτ*_*m*_)^2^]. At low frequencies, the DC response is therefore determined by the curvature of the stationary firing-rate function and can be negative when the operating point lies above its inflection point. At high frequencies, however, the DC response is governed by the positive slope *F* ′(*Q*), which is maximal at the inflection point, and therefore does not exhibit the sign reversal predicted by the PEIX for static detection. This behavior arises because voltage oscillations of amplitude approximately *I*_ac_/(*ωτ*_*m*_) generate a positive mean contribution through the quadratic term *v*^2^ in the membrane potential equation. Consequently, a shorter membrane time constant can modify both the magnitude and the sign of the mean firing-rate response at a given physical carrier frequency.

Normalizing the DC response by the squared amplitude of the voltage oscillations removes the attenuation associated with membrane filtering, yielding the high-frequency limit *F*′/2. For two current carriers with closely spaced frequencies, the quadratic term *v*^2^ generates a beat-frequency contribution proportional to 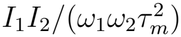, where *I*_*j*_ denotes the amplitude of each carrier. The dynamics of the population firing rate further attenuate the carriers after mixing. However, this additional attenuation at the carrier frequencies does not apply to the generated beat-frequency component, whose transmission is governed by the population response at the beat frequency itself. The transition between the low- and high-frequency regimes is derived in Appendix B.3. The fixed-voltage coefficients and the carrier scaling exponents are presented in the Supplementary Material (§S2.2).

When time is expressed in units of *τ*_*m*_, the coefficient of the quadratic term *v*^2^ in the membrane potential equation is unity. In this cellular realization of quadratic detection, this coefficient plays a role analogous to that of *σ*″(*v*^∗^)/2 in the static JR detector, while *G* incorporates the voltage and firing-rate dynamics that convert the generated beat-frequency input into a modulation of the population firing rate. Other smooth nonlinear cellular mechanisms share the same proportionality to the product of the carrier amplitudes in the weak-input regime, although the magnitude, phase, and carrier dependence of their response coefficients may differ.

## 2 Methods

### Computational verification

We used generative AI tools to help implement simulation and plotting code and to check equations and numerical results. We compared perturbative predictions with direct integration, repeated selected integrations with smaller time steps, and checked the JR tangent control and PING frequency map with independent implementations. The QIF tests include changes in population size and spike cutoff (§S4.7).

### Response terminology

A *forced response* is the beat-driven component measured by lock-in (Eq. (15)); a purely forced regime requires stability under stimulation. *Entrainment* means frequency and phase capture of a self-sustained oscillator [43], which our frequency-dominance screen does not establish. *Gating* means modulation of a persisting rhythm’s amplitude [44, 45], which a rate fold alone does not establish. Detailed criteria are in the Supplementary Material (§S7).

### 2.1 Stimulation waveforms and matched-source controls

Dense perturbative sweeps use the three-line waveform

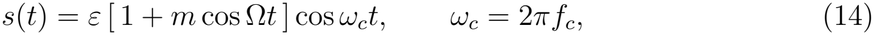

with dimensionless modulation depth *m*. This AM surrogate parameterizes dense resonance and coupling sweeps by one amplitude. It contains a central carrier line absent from genuine TI but matches its leading beat source, 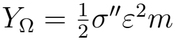. For matched genuine tones LPF[*s*^2^] = *ε*^2^(1 + cos Ω*t*), whereas for the *m* = 1 surrogate 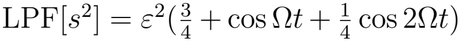 so the surrogate changes the mean source and adds a second harmonic at 25% of the fundamental.

Genuine tones are used for the demodulation, curvature, square-law, laminar, and kHz demonstrations, and wherever mean shifts or harmonics enter the comparison, including timing versus rate and the TI/tACS and NMM2 endpoint controls. Open-loop agreement at the beat is checked at one operating point and does not imply equal driven operating states.

### 2.2 Amplitude scaling and harmonic measurements

At fixed coupling and unstimulated operating state, we measure the beat-frequency amplitude across a stimulation-amplitude sweep to test quadratic scaling.

A software lock-in projects the readout *v* onto sine and cosine at Ω; its finite window suppresses, but does not eliminate, neighboring frequencies. For Hann weights *w*_*k*_, sample times *t*_*k*_, voltages *v*_*k*_ = *v*(*t*_*k*_), and weighted mean 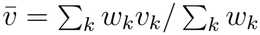, the quadratures are

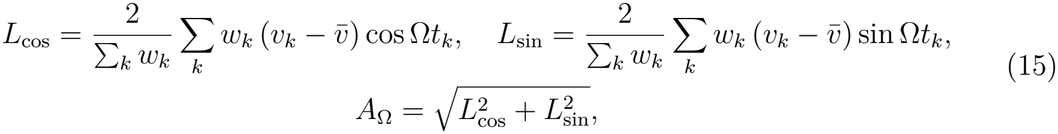

where *k* indexes samples. Over long windows, a test tone *v* = *A*_test_ cos(Ω*t* + *θ*_0_) with amplitude *A*_test_ and phase *θ*_0_ gives (*L*_cos_, *L*_sin_) → *A*_test_(cos *θ*_0_, −sin *θ*_0_), so *A*_Ω_ returns physical amplitude, twice the Fourier-coefficient magnitude. Mean subtraction suppresses leakage from the larger baseline (Supplementary Material, §S7.1). The same projection can estimate the second harmonic by replacing the reference frequency with twice the beat frequency while keeping the signal and window fixed.

Comparing detectors requires both harmonics over the same settled window, with their amplitude ratio corrected by |*G*(2Ω)/*G*(Ω)|. Estimating a mixture coefficient through Eq. (S7) assumes the mixed detector family and its sign branch.

### 2.3 Head model and field computation

For the hippocampal montage of Violante et al. [46], we compute both electrode-pair fields in a quasistatic model of IXI002 without kHz dispersion correction. We use the five tissue conductivities of Salvador et al. [47]. For the sixth tissue, the eyes, we use the scalp conductivity. The fields scale with the peak pair currents, which sum to 4 mA (2 + 2 mA for 1:1 and 1 + 3 mA for 1:3). At each node we fix the projection direction **n**^∗^ that maximizes the envelope at 1:1, then vary the posterior share from 0.1 to 0.9. This geometric direction need not match a cell’s orientation. For field per unit current 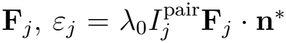. The assumed uniform coupling *λ*_0_ = 0.5 mV per V/m [48], not a measured AIS transfer, sets absolute amplitudes but cancels from normalized maps, focus locations, and contrast ratios. For isotropic orientations we average the signed beat before taking its magnitude (§S3.2).

The target region of interest (ROI) is the FreeSurfer left hippocampus (1,568 gray- and white-matter nodes). We divide its 95th percentile or its mean by the 95th percentile of all 273,544 gray-matter nodes outside the ROI, including other deep gray matter. Nodes carry equal weight. Square roots of second-order maps give degree-matched geometric contrasts; the raw maps remain the detector predictions before gain. The focus is the centroid of the top 10% of hippocampal nodes ranked by each map, with displacement measured along the hippocampal long axis, anterior positive. These geometric maps precede detection and recurrence. The DC source *Y*_DC_ = *σ*″(*v*^∗^) *I*/2 is a signed rescaling of the mean-square map only when curvature is spatially uniform. The head model supplies no operating-point map.

The Supplementary Material gives solver settings and sensitivity to montage, label, tissue, orientation, and focus fraction (§S3.3–§S3.6).

### 2.4 Single-column Jansen–Rit: integration, lock-in, and controls

The field enters only the pyramidal sigmoid in Eq. (B2). The readout *v* = *y*_1_ − *y*_2_ contains only synaptic potentials, so any beat there has passed through the nonlinearity and recurrent loop. Unless stated otherwise, *f*_*c*_ = 100 Hz and *m* = 1. Fixed-step fourth-order Runge–Kutta (RK4) integration (Δ*t* = 2 × 10^−4^ s at *f*_*c*_ = 100 Hz, shorter for faster carriers) gives lock-in amplitudes within 1% on step halving (§S7.2). The 10 kHz attenuation is calculated analytically.

Numerical continuation gives the branches in Fig. 3. An independent fixed-point and Jacobian calculation locates the upper Hopf at *p*_*H*_ ≈ 316 s^−1^ and *f*_0_ ≈ 11.16 Hz, consistent with [49]. The 11.1 Hz example drives the stable focus above *p*_*H*_.

**Figure 3:**
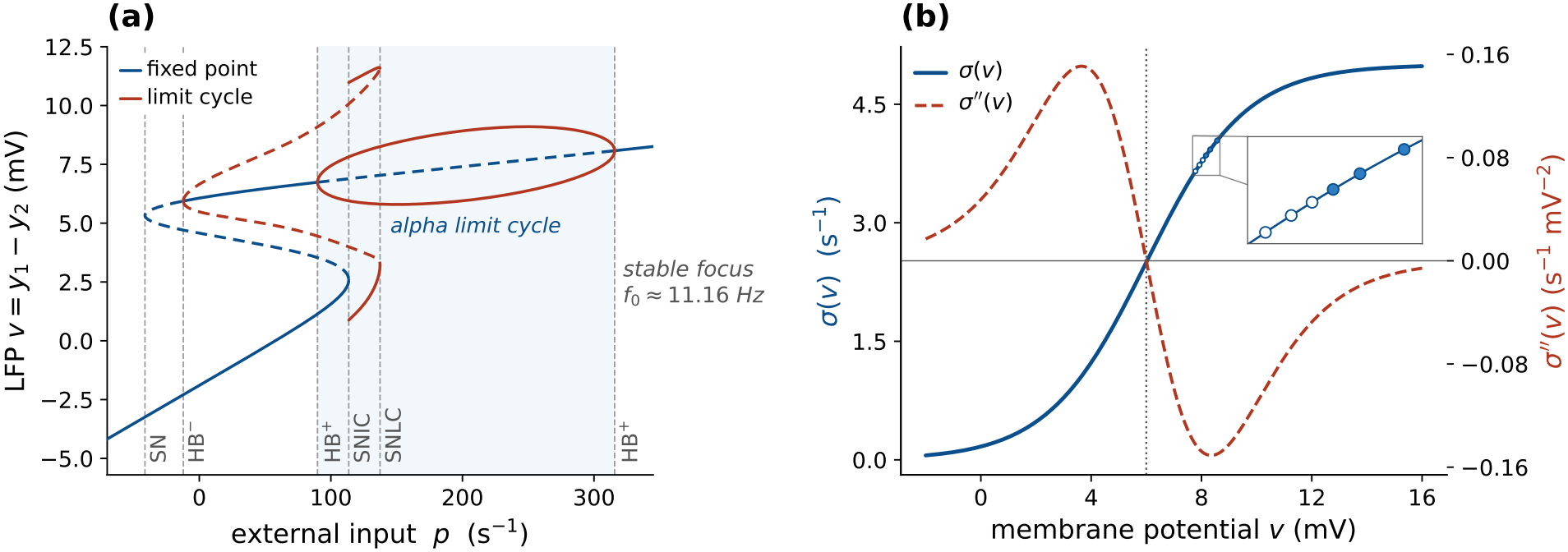
JR operating states and sigmoid curvature. *(a)* Numerical continuation of fixed points (blue) and cycle extrema (red) against external drive *p*; solid branches are stable and dashed branches are unstable. The alpha cycle lies between Hopf points near 90 and 316 s^−1^. Beyond the upper Hopf, the fixed point is a stable focus, with *f*_0_ ≈ 11.16 Hz. Markers identify saddle-nodes (SN), Hopf points (HB^*±*^), the saddle-node on an invariant circle (SNIC), and the saddle-node of limit cycles (SNLC). HB^−^ marks the subcritical Hopf point, and the two HB^+^ markers denote supercritical Hopf points. The SNIC belongs to a separate large-amplitude cycle. The resonance analysis concerns the upper Hopf point. *(b)* Sigmoid and curvature. The dotted line marks the inflection. In the inset, open circles mark unstable equilibria at *p* = 265, 290, 310 s^−1^ and filled circles stable equilibria at *p* = 330, 355, 395 s^−1^.

The open-loop sigmoid at fixed *v*^∗^ isolates detection, and its signed lock-in tests the curvature law. Closed-loop sweeps over (Ω, *p*) measure recurrent gain. Controls test quadratic amplitude scaling on a well-damped focus, suppression of the beat when the pyramidal sigmoid is replaced by its tangent at the field-free equilibrium, and agreement of *σ*′ and *σ*″ with finite differences. Field-free trajectories started near the fixed point check the continuation.

For the coupling sweep, we adjust *p*(*C*) to keep *v*^∗^ = 8.30 mV and its curvature fixed as connectivity *C* varies while allowing stimulation-induced mean shifts. The Jacobian gives damping and modal frequency. The gain sweep uses the AM surrogate, the rate-modulation/mean-rate comparison reads the modulation and mean of the pyramidal rate *r*_*P*_ = *σ*(*v* + *s*) under genuine tones, and the direct tACS comparison uses the same voltage lock-in as TI (§S4.1).

### 2.5 Exact next-generation mean field (NMM2 PING)

In the pyramidal–interneuron network gamma (PING) circuit, second-order synapses couple excitatory and inhibitory MPR populations [40, 41, 42], in the Rosetta Stone formulation shared with JR and laminar models [10]. For population *X* ∈ {*E, I*}, *r*_*X*_ is physical rate (ms^−1^), *v*_*X*_ dimensionless mean voltage, and *τ*_*X*_ membrane time (ms). With dots denoting physical-time derivatives,

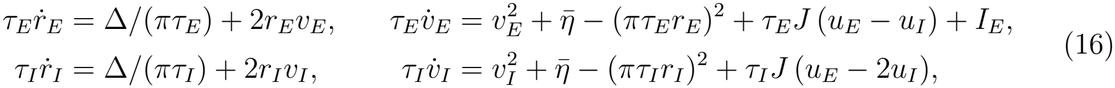

where 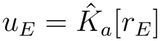 and 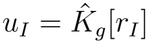 are the gain-normalized postsynaptic potentials (ms^−1^), as in Eq. (B6). The unit-gain filters have time constants *τ*_*a*_ and *τ*_*g*_ for the excitatory and inhibitory sources, respectively. Equation (16) includes the coupling in *J* and the pathway weights. The weight magnitudes (*w*_*EE*_, *w*_*EI*_, *w*_*IE*_, *w*_*II*_) = (1, 1, 1, 2) are indexed by target then source. In the schematic, *U*_*j*_ denotes neuron *j*’s total synaptic and field input, and *J*^∗^ the coupling-induced Hopf.

The background 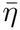 controls a supercritical Hopf that opens a gamma cycle, analogous to the JR alpha Hopf. The field enters the excitatory voltage equation as *I*_*E*_ = *λ*_*I*_*E* [41], with instantaneous coupling *λ*_*I*_ in normalized drive per V/m. The two tones, at *f*_*c*_ ∓ Δ*f*/2, have amplitude *A*_*f*_ in the dimensionless drive units of 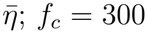 Hz, and Δ*f* is swept through gamma. The membrane integrates each tone into an excursion *A*_*f*_ /(*ωτ*_*E*_), which 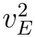 rectifies, so access uses *τ*_*m*_ = *τ*_*E*_ without an assumed sigmoid.

Integration uses fixed-step RK4 (Δ*t* = 0.05 ms), reading out the lock-in (Eq. (15)) of *r*_*E*_ at Δ*f* over the 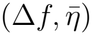 plane. Parameters (Rosetta Stone PING [10]) are Δ = 1, global coupling *J* = 15, *τ*_*E*_ = 15, *τ*_*I*_ = 7.5, *τ*_*a*_ = 10, *τ*_*g*_ = 2.5 ms; 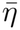is swept through the supercritical Hopf at 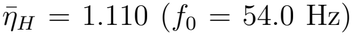, located by bisection on the leading eigenvalue of the mean-field Jacobian. The simulations retain these finite membrane times, whereas Eq. (B6) characterizes the fast-membrane limit.

The resonance curves use two tones (Fig. 10). The map over 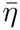 uses the AM surrogate (Fig. S8). The coupling sweep varies *J* toward *J*^∗^ at fixed 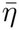, locating *J*^∗^ by the same eigenvalue bisection, and measures the peak rate lock-in over Δ*f* (Fig. S10). Unlike in JR, this sweep does not pin the operating point. At 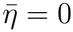 we follow the higher-rate equilibrium and track the critical pair defining *γ*, even when another mode dominates. The linear reference includes the state-dependent source and full transfer; grids, amplitude checks, and normalizations are in the Supplementary Material (§S4.2).

Stability of the driven endpoint is checked by period-to-period perturbation multipliers, direct perturbation decay, and a finite-time Lyapunov estimate, with settings and results in the Supplementary Material (§S4.6).

### 2.6 QIF spiking network (microscale of NMM2)

We simulate a finite-cutoff approximation to the all-to-all QIF network underlying Eq. (16) [40, 10, 42], with *N* = 8000 neurons per population. Excitabilities are deterministic quantiles of Lorentzian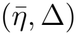. Each single-neuron voltage *V*_*j*_ spikes at *V*_peak_ = 100 and resets to −*V*_peak_ (model units). Empirical rates drive the synapses. Genuine two-tone input enters excitatory membranes because spiking and threshold dynamics need not preserve the surrogate’s equivalence beyond perturbation theory.

At *f*_*c*_ = 300 Hz we test *A*_*f*_ = 10 and 35 per tone below and above the field-free Hopf, at 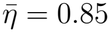 (55 Hz beat) and 1.5 (42 Hz). The equal-RMS mean-field control uses one 300 Hz carrier of peak amplitude 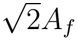. Two-tone integrations check the stability prediction from the carrier-averaged DC source (§S4.9).

Euler integration uses 0.0025 ms steps. We report rate modulation depth *A*_Ω_/⟨*r*_*E*_⟩ because an off/on ratio would divide by the field-free floor. Single-neuron locking at Δ*f* is measured by pairwise phase consistency (PPC), unbiased in spike count [50], for neurons with at least ten spikes per window. Spectra and rate folds separate components without establishing phase capture. Step, population, window, and spike-cutoff checks test the finite-cutoff network (§S4.5). A cutoff-free theta-neuron version tests step, population, and window sensitivity against a predeclared 5% rate-depth tolerance (§S4.8). Quantitative convergence remains unestablished, so the finite-network comparison is qualitative.

## 3 Results

### 3.1 The JR column generates and resonantly amplifies the beat

Driven only by the two tones *f*_*c*_ ∓ Δ*f*/2, the column oscillates at their 11.1 Hz beat, near its alpha resonance (Fig. 3), although the input spectrum has no alpha peak (Fig. 4).

**Figure 4:**
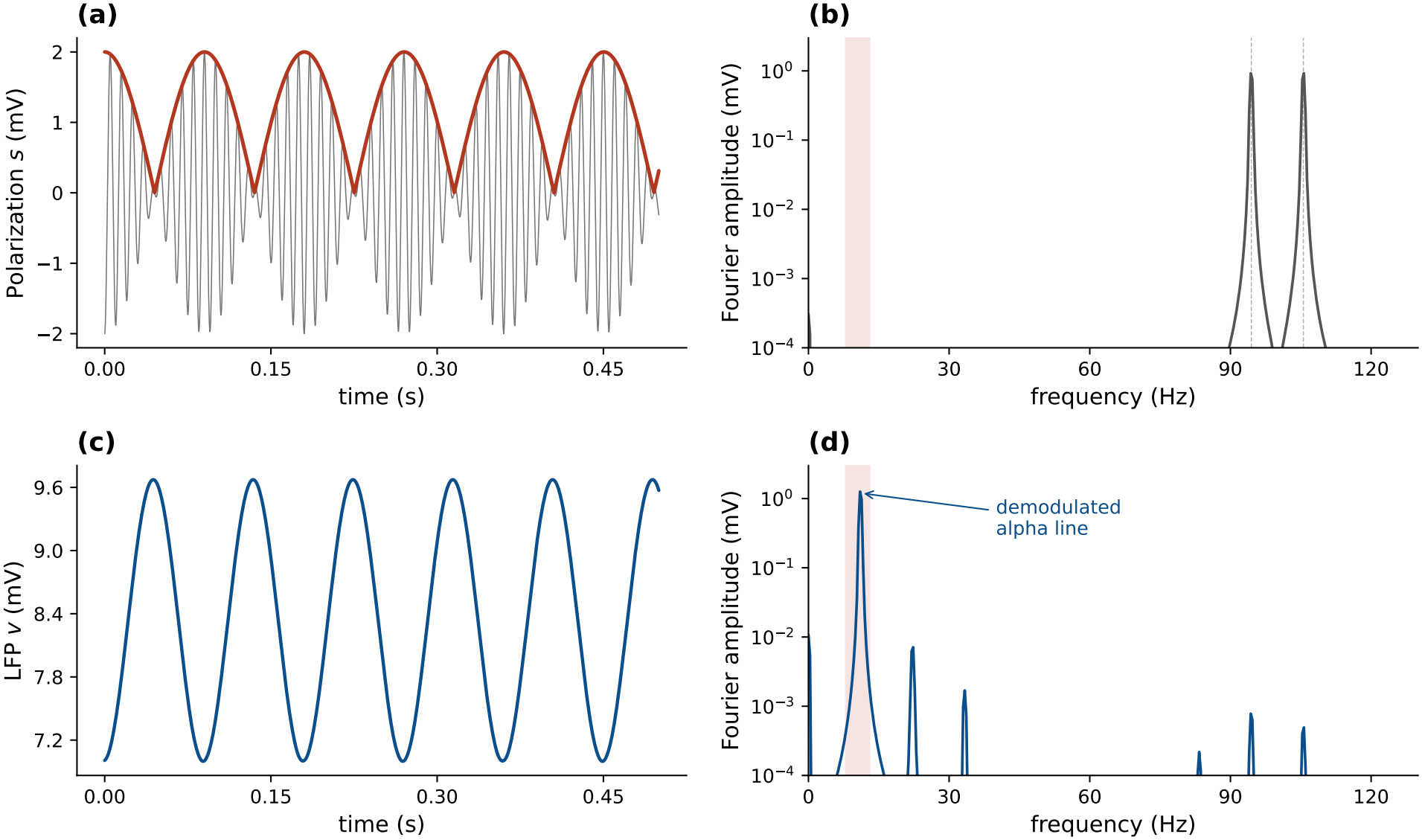
The JR column generates a beat absent from the input. At *p* = 330 s^−1^ and *ε* = 1 mV per tone, *(a)* shows tones at 94.45 and 105.55 Hz and their envelope, 2*ε* |cos(Ω*t*/2)|. *(b)* Input spectrum: only the two tones are present. Dashed lines mark their frequencies. Shading in (b,d) marks the 8–13 Hz alpha band. The input amplitude there is at most 1.6 × 10^−8^ of the tone amplitude, from finite-window leakage. *(c,d)* The synaptic voltage *v* = *y*_1_ − *y*_2_ and its spectrum show the generated 11.1 Hz beat. The field-free column is a stable focus near its alpha Hopf.

In the stable-focus regime (*p > p*_*H*_), the response is approximately Lorentzian, and its peak grows from 0.23 to 0.43 to 0.70 mV toward the Hopf (Fig. 5), as expected from the 1/*γ* susceptibility. Without a drive the focus is silent at Ω; the nonlinearity generates that component and recurrence amplifies it. The near-Hopf law gives the leading gain but not the exact peak frequency, which shifts with the driven operating state; the coupling sweep tests the law over a decade of damping.

**Figure 5:**
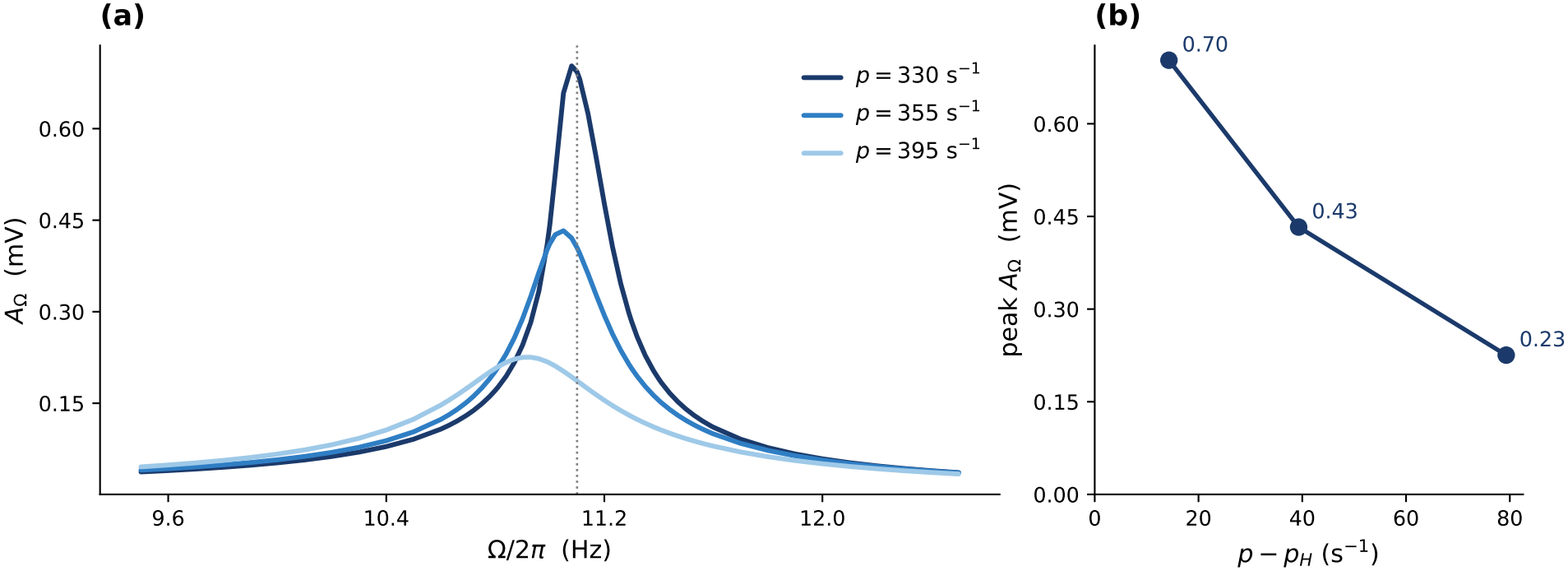
The JR beat resonance sharpens toward the Hopf. Stable-focus response to the AM surrogate, Eq. (14), with *m* = 1, *ε* = 0.3 mV, and *f*_*c*_ = 100 Hz at *p* = 330, 355, and 395 s^−1^. *(a)* Lock-in amplitude against beat frequency. The dotted line marks 11.1 Hz. The finite-amplitude peak moves from 11.08 to 10.93 Hz across the curves. *(b)* Peak amplitude grows as the system approaches the upper Hopf from above, with decreasing external input *p*. These three points show sharpening and growth; the coupling sweep quantifies the 1/*γ* scaling and its saturation.

On the alpha-oscillatory branch below *p*_*H*_, the column free-runs at *f*_0_. In this regime, the lock-in at Δ*f* can contain both driven and autonomous contributions. We therefore use the dominant output frequency *f*_out_ to define a frequency-dominance region (Fig. S4). This diagnostic identifies when the response is centered at the drive frequency, but does not by itself establish phase capture.

### 3.2 Carrier independence and the kHz roll-off

At fixed polarization, the isolated static detector produces the same leading beat source at every carrier frequency. The recurrent JR response approaches this limit as the carriers move above the network band (Fig. 6). For a fixed applied electric field, however, the frequency-dependent attenuation of the membrane polarization introduces a dependence on the carrier frequency. In the isopotential membrane model, the amplitude of the generated beat-frequency component decreases asymptotically as 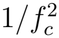 above the characteristic frequency of the membrane filter (Fig. S5). The sealed-cable estimate, which attenuates less than the isopotential membrane with the same time constant, is compared with the isopotential cases in Fig. 7a.

**Figure 6:**
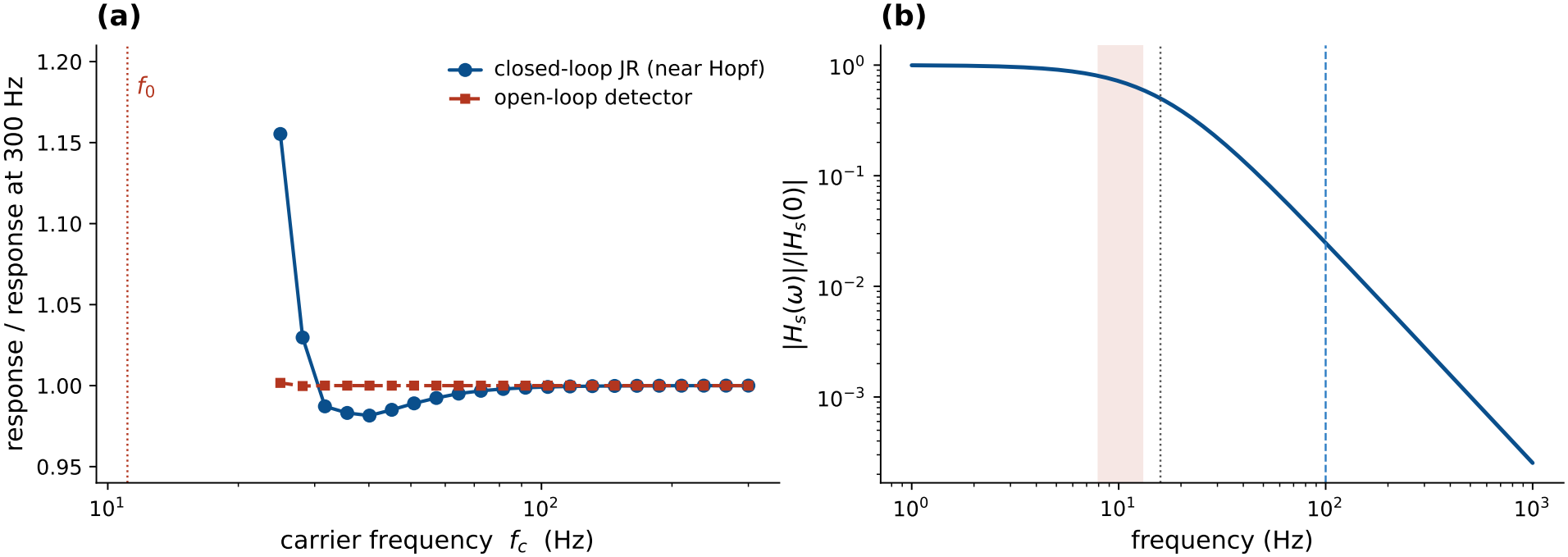
JR response to the AM surrogate at fixed polarization. *(a)* At *p* = 345 s^−1^, *ε* = 0.3 mV, *m* = 1, and Δ*f* = 11.1 Hz (dotted), the open and closed loops are each normalized by their 300 Hz response, 0.00674 s^−1^ and 0.512 mV, respectively. Their amplitude ratio is 76.0 mV s. *(b)* Relative synaptic transfer |*H*_*s*_(*ω*)|/|*H*_*s*_(0)| is about 0.7 at 10 Hz and 2.5% at 100 Hz. Dotted: synaptic corner *a*/(2*π*) ≈ 16 Hz; shaded: 8–13 Hz beat band; dashed: carrier.

**Figure 7:**
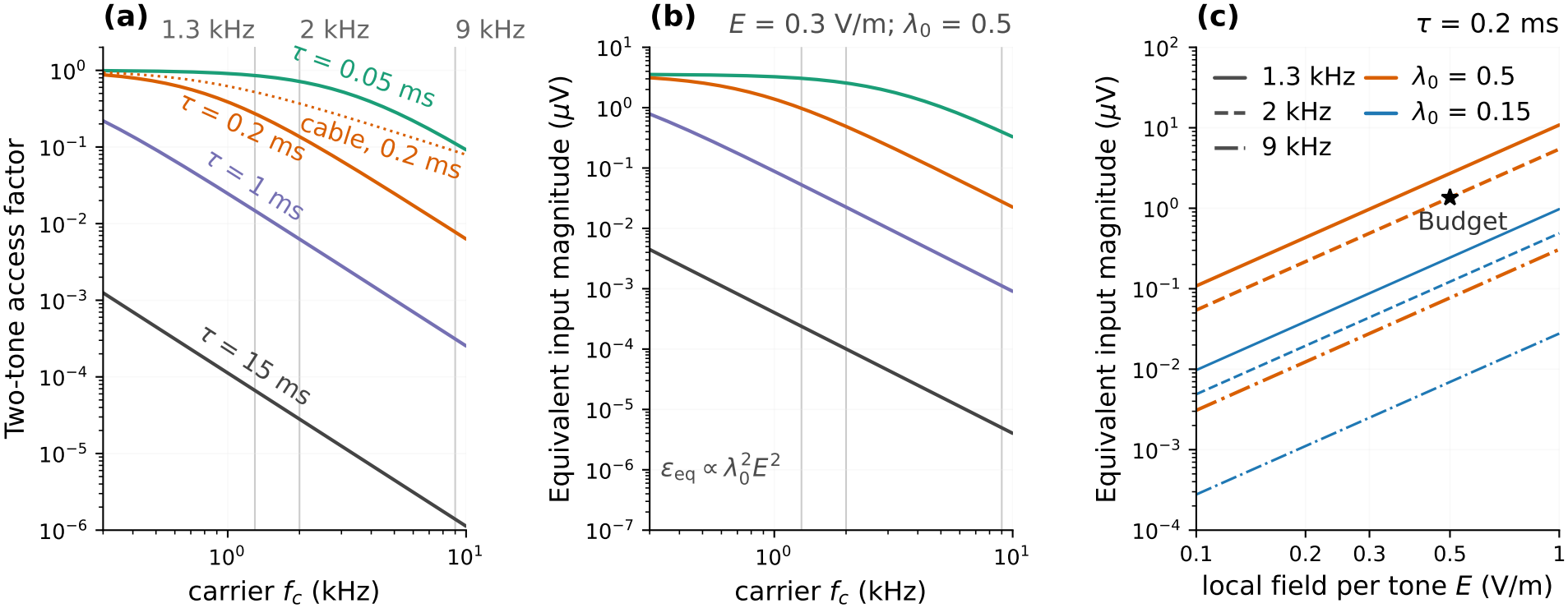
Carrier access sets the source budget at fixed field. *(a)* Exact two-tone access factor for tones 10 Hz apart; dotted, sealed-cable approximation at 0.2 ms. *(b)* Beat-equivalent direct polarization magnitude at the pinned JR state, *E* = 0.3 V/m per tone and λ_0_ = 0.5 mV per V/m. For λ_0_ = 0.15, multiply by 0.09. *(c)* Field dependence at 0.2 ms for both couplings; star marks *E* = 0.5 V/m per tone, *f*_*c*_ = 2 kHz, and λ_0_ = 0.5 mV per V/m (1.36 *µ*V equivalent input). All sources are leading-order, before recurrent gain; λ_0_ and the access time are assumptions.

With an explicit first-order access state per modeled compartment before the sigmoid and an assumed *τ* = 0.2 ms, the full JR column demodulates and resonates (Fig. S9a). Genuine tones centered at 2 kHz generate a response at the imposed beat (10.9 Hz), a frequency absent from the input, with analytic access factor |*H*_*m*_|^2^ = 0.137 (Fig. S6). Both results follow from the assumed access time and coupling, which the simulation does not calibrate.

Figure 7 converts this access assumption into a source budget. With *ε*_*j*_ = λ_0_*E*_*j*_|*H*_*m*_(*ω*_*j*_)|, the equivalent direct beat input before recurrent gain is *ε*_eq_ = *Y*_Ω_/*σ*′. At 2 kHz, *τ*_*m*_ = 0.2 ms, λ_0_ = 0.5 mV per V/m, and 0.5 V/m per tone, its magnitude is 1.36 *µ*V, and the DC equivalent is nearly identical. Reducing the assumed coupling to 0.15 scales these sources by 0.09. Thus the matched-polarization 2–5% comparison does not carry over unchanged to matched applied fields.

For equal applied field amplitudes, the isopotential membrane model with *τ*_*m*_ = 0.2 ms predicts that the beat-frequency component generated with carriers centered at 9 kHz is 0.020 of that generated at 1 kHz in the narrowband limit. The asymptotic ratio of 1/81 is approached only when both carrier frequencies are well above the characteristic frequency of the membrane filter, whereas the long passive cable model with a sealed end approaches a ratio of 1/9. These calculations provide estimates of the magnitude of the generated components under the stated assumptions about access time, access model, and field-to-membrane coupling, rather than a quantitative prediction based on experimentally calibrated membrane responses.

### 3.3 Sigmoid curvature predicts the JR beat source

For equal true two-tone polarizations, the signed open-loop beat follows 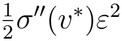, vanishing and reversing phase at the inflection (Fig. 8). The closed-loop examples lie on the negative-curvature flank. At matched network susceptibility, either flank obeys the same gain law, with opposite source phase when the curvature changes sign.

**Figure 8:**
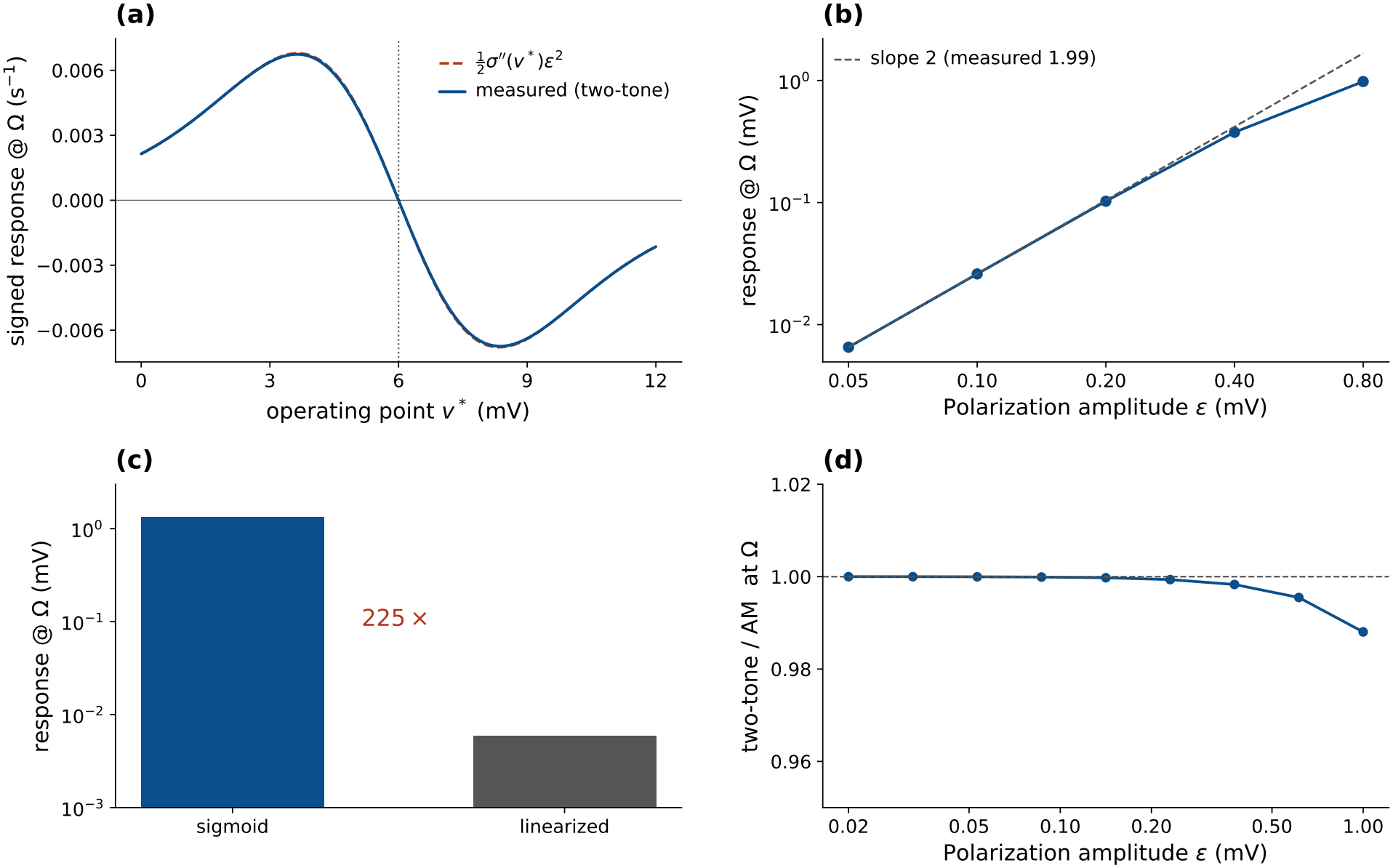
Curvature determines the JR detector. *(a)* At *ε* = 0.3 mV per tone, the signed open-loop beat reverses sign at *v*_0_ (dotted). Its maximum absolute deviation from *σ*″(*v*^∗^)*ε*^2^/2 is 0.93% of the peak predicted magnitude. *(b)* At *p* = 395 s^−1^ and Δ*f* = 10.9 Hz, the log–log slope over the three smallest amplitudes is 1.99 (dashed guide, slope 2). *(c)* At *p* = 330 s^−1^ and Δ*f* = 11.1 Hz, replacing the pyramidal sigmoid by its tangent at the common equilibrium reduces the beat 225-fold. *(d)* Open-loop two-tone/AM beat ratio at *v*^∗^ = 8 mV: 1.0000 at 0.02 mV and 0.988 at 1 mV. This checks the leading local source, not the nonlinear recurrent response near the Hopf.

In the recurrent column, the response scales quadratically at small drive (log–log slope 1.99, measured as in §2.2), and linearizing the field-receiving sigmoid reduces it from 1.34 to 0.0059 mV (Fig. 8b,c). The two interneuron sigmoids remain nonlinear. The open-loop surrogate comparison in panel (d) supports its use for leading-order beat sweeps, with the waveform and near-Hopf limitations specified in §2.1.

### 3.4 JR gain, mean shifts, and the tACS comparison

For the AM surrogate, we keep the operating point in the absence of stimulation pinned at *v*^∗^ = 8.30 mV by adjusting the external input rate *p*(*C*) as the recurrent connectivity *C* varies. This procedure maintains both the sigmoid curvature and the leading-order open-loop beat amplitude 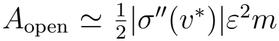 constant. As the connectivity approaches its critical value, *C*^∗^ ≈137, the damping rate *γ* approaches zero, the response increases by approximately a factor of 30, and the resonance becomes sharper (Fig. 9a,b). Since the leading-order beat source remains constant, this increase in the response reflects the amplification provided by recurrent network dynamics. The rate-to-voltage gain *A*_Ω_/*A*_open_ (mV s) follows the predicted 1/*γ* scaling before saturating close to the Hopf bifurcation (Fig. 9c). Approaching the Hopf bifurcation by varying the external input rate *p* yields a similar leading-order scaling. At any finite distance from the bifurcation, the gain may differ between the two parameter trajectories because the modal frequencies and the coupling of the input and output variables to the resonant mode vary along each trajectory.

**Figure 9:**
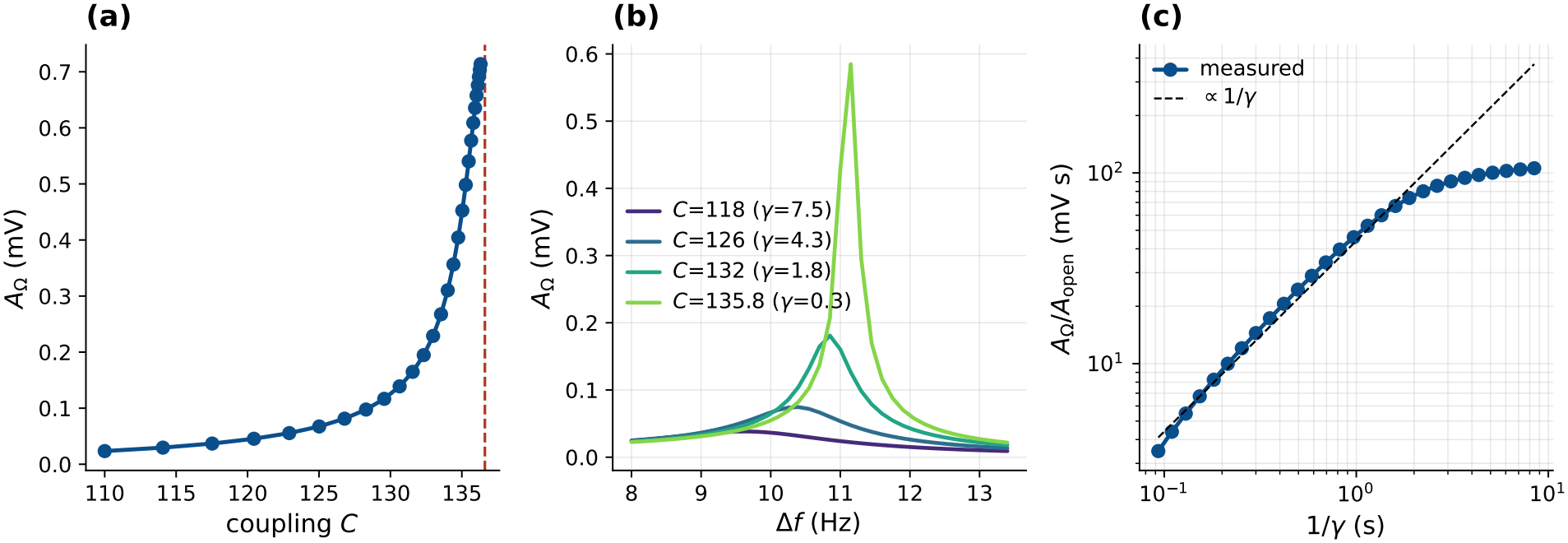
JR coupling controls amplification at fixed detection. AM surrogate, Eq. (14), with *p*(*C*) pinning the field-free state, curvature *σ*″(*v*^∗^) ≈ −0.15 s^−1^mV^−2^, and source *A*_open_. *(a,b)* The response grows and its resonance sharpens as *C* approaches *C*^∗^ on the stable-focus side (*γ* > 0). *(c)* Rate-to-voltage gain *A*_Ω_/*A*_open_ (mV s) follows 1/*γ* (dashed) before saturating.

**Figure 10:**
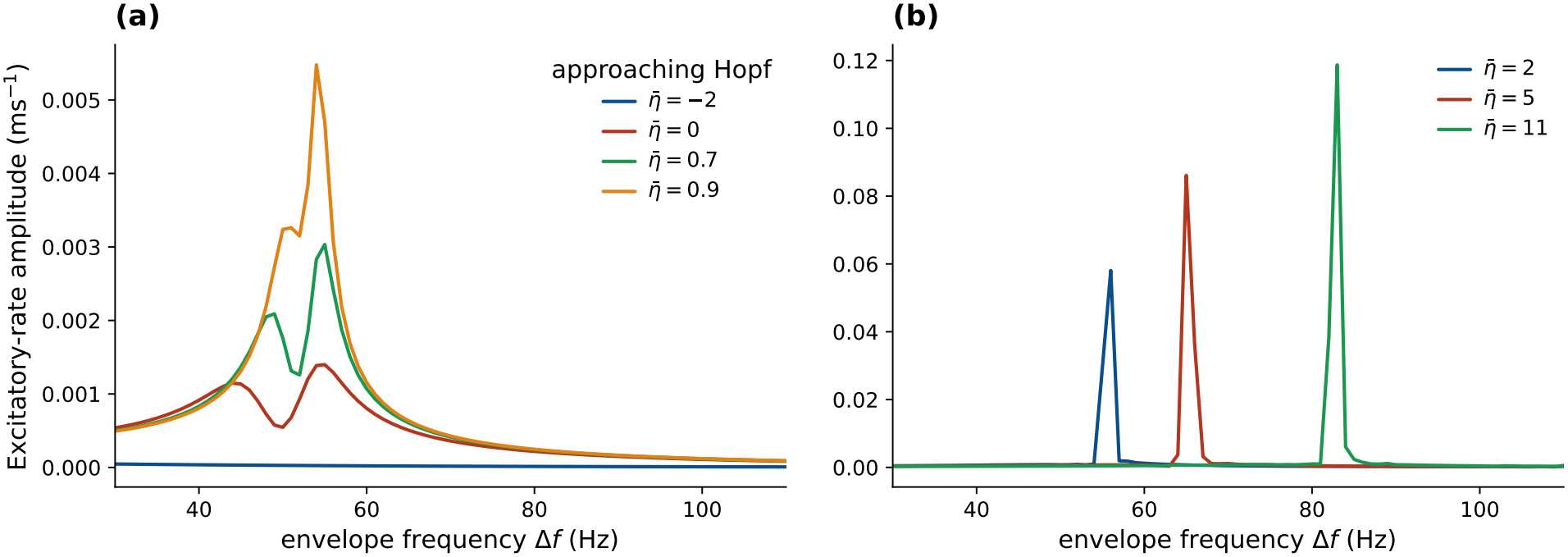
Gamma resonance in the PING mean field. Excitatory-rate lock-in under genuine two-tone input, carrier 300 Hz and amplitude *A*_*f*_ = 8 per tone in model units. *(a)* For 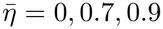, the respective peaks are 0.0014, 0.0030, and 0.0055 ms^−1^ at 55, 55, and 54 Hz. At 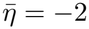 the largest response occurs at the lower edge of the sweep (30 Hz). *(b)* Above the Hopf, the peaks shift from 56 to 65 to 83 Hz as 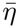 increases. The voltage nonlinearity *v*^2^ generates the beat absent from the input. AM/two-tone comparisons are in the Supplementary Material (§S2.6).

#### Beat modulation and mean rate

With two tones at Δ*f* = *f*_0_, modulation of the pyramidal firing rate grows from 26 to 339 mHz along the pinned sweep. The mean rate shifts by less than 0.2% of its 3.9 Hz baseline (−1.8 to −7.7 mHz). In primate recordings, TI altered spike timing with little change in mean rate. Phase locking decreased in 49 of the 65 responsive neurons [27]. Single-neuron phase locking and modulation of the population rate are distinct observables. Figure S11 gives the damping dependence and §S2.6 gives the waveform comparison.

The detector’s DC and beat sources meet different transfers: |*G*(*ω*_0_)| ∝ 1/(2*γω*_0_) grows toward the Hopf, while 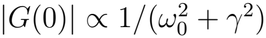 stays finite. The amplified beat also rectifies, adding a mean shift quadratic in its amplitude that can grow as 1/*γ*^2^ before saturation. A bounded zero-frequency transfer therefore does not bound the full mean shift.

#### Comparison with tACS

TI and tACS share the linear amplifier, so matching their generated in-band drives at a common state matches their linear outputs; resonance alone gives TI no efficiency advantage. For the AM surrogate with amplitude *ε*_TI_ and modulation depth *m*, and a tACS input of amplitude *ε*_tACS_, the ratio of voltage lock-in amplitudes in linear response is

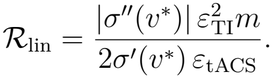

The common linear transfer cancels. At *v*^∗^ = 8.30 mV, *ε*_TI_ = 0.3 mV, *m* = 1, and *ε*_tACS_ = 0.1 mV give a predicted ratio of 0.143. With genuine two tones, the ratio rises from 0.14 to 0.46 near the Hopf. The response to 0.1 mV tACS saturates earlier, and pinning the field-free state leaves stimulation-induced mean shifts intact. Reducing the tACS amplitude to 0.0143 mV matches the leading source magnitudes. The two-tone TI/tACS ratios are then 0.99, 0.93, and 0.90 at the three tested couplings (§S4.4). Section 1.2.5 distinguishes per-carrier, total-peak, and RMS matching.

### 3.5 PING amplifies the dynamic QIF beat source

In the exact QIF mean field for the PING circuit (Eq. (16)), two current tones centered at 300 Hz drive the excitatory population. Its firing rate *r*_*E*_ shows forced gamma resonance below the Hopf and a beat response superposed on autonomous gamma above it (Fig. 10). The AM surrogate gives a similar resonance ridge that shifts to higher beat frequencies as 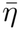 increases (Fig. S8). The shift is much smaller in the JR example [42].

At a carrier frequency of 300 Hz, the PING model operates in the high-frequency regime of the detector (Fig. 11a), where the quadratic voltage term 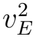 provides the dominant contribution to beat generation. Each sinusoidal current of amplitude *I*_*j*_ induces a membrane voltage oscillation with an approximate complex amplitude *I*_*j*_/(*iω*_*j*_*τ*_*E*_). The nonlinear mixing of these voltage oscillations through 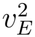 generates a beat-frequency source of amplitude 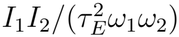in the equation for 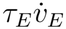. Dividing this source by *τ*_*E*_ and applying the linear network transfer function at the beat angular frequency Ω yields the corresponding modulation of the excitatory population firing rate. For the four stable operating points considered, this high-frequency approximation agrees with the full second-order response to within 1.1% at 300 Hz, 0.1% at 1 kHz, and 0.03% at 2 kHz (Fig. 11b).

**Figure 11:**
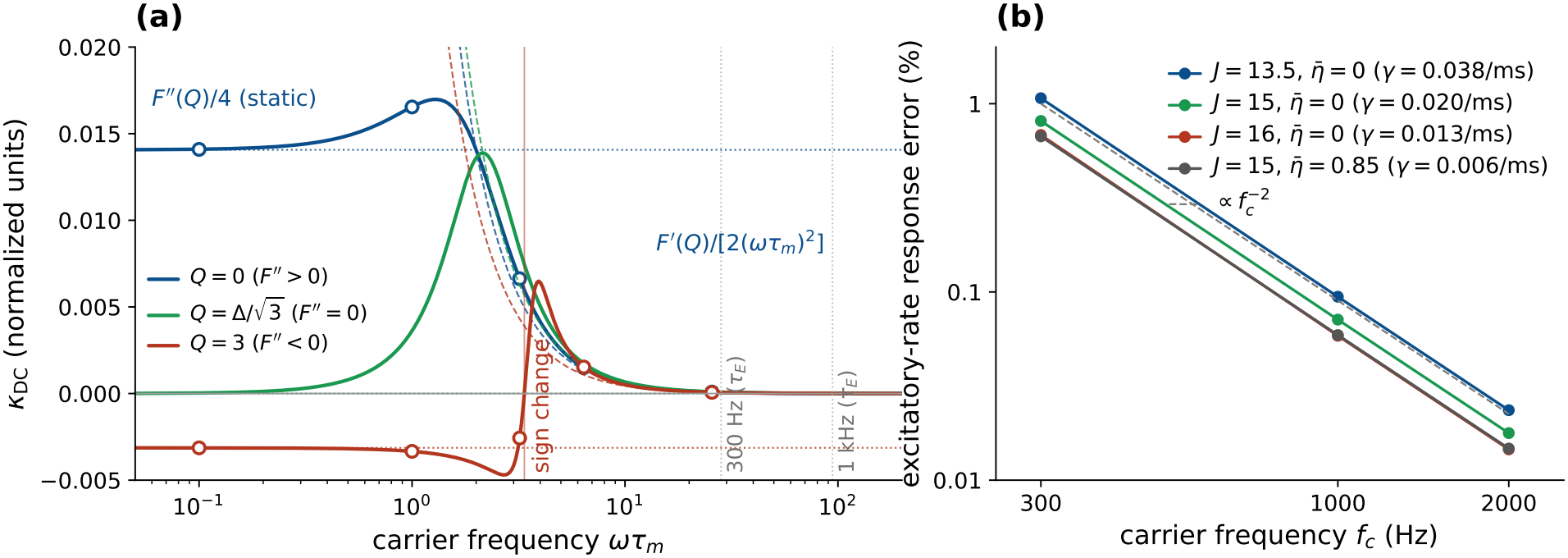
Static curvature at slow carriers, slope at fast ones. *(a)* Second-order DC rate shift of an uncoupled MPR population (Δ = 1) under a current carrier, Eq. (B7), for operating points below, at and above the inflection of the rate curve *F* (*Q*). Dotted: the static limit 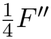; dashed: the fast-carrier limit *F* ′/[2(*ωτ*_*m*_)^2^]; circles: RK4 integrations at carrier amplitude *I*_ac_ = 0.05 averaged over whole carrier periods (relative error below 10^−3^). Above the inflection the sign changes with carrier frequency. The horizontal coordinate is *ωτ*_*m*_; the carrier markers use *τ*_*m*_ = *τ*_*E*_ = 15 ms. *(b)* Relative error in the complex excitatory-rate beat response of PING (Eq. (16)) when the fast-carrier source replaces the full second-order source. The four operating points are stable (*γ* is the gamma-mode damping). Tone pairs are centered at 300, 1000, and 2000 Hz.

As the unpinned PING coupling sweep approaches the gamma Hopf, two modes compete for the response peak. A mode near 55 Hz carries it at intermediate coupling. The critical mode, which loses stability at the Hopf at about 50 Hz, carries it at lower coupling and again near the Hopf. This critical mode’s linear gain has a fitted damping exponent of 1.02, consistent with the 1/*γ* law; the full-sweep exponent is 0.71. At finite amplitude the response departs from the linear reference and saturates. At the final coupling, the 50.5 Hz control remains attracting. The mode tracking, amplitude checks, and their numerical ranges accompany the coupling curve in the Supplementary Material (§S4.3). Thus JR and PING share the critical mode’s 1/*γ* gain law despite their different detectors; the law does not describe every mode or the entire finite-amplitude sweep.

### 3.6 QIF responses distinguish beat modulation from field-induced gamma

The finite QIF network qualitatively reproduces beat-locked modulation at the lower tested amplitude and field-induced gamma at the higher amplitude. Its 8000-neuron populations test these regimes at the spike level [40, 10, 42] (Figs. 12, 13).

**Figure 12:**
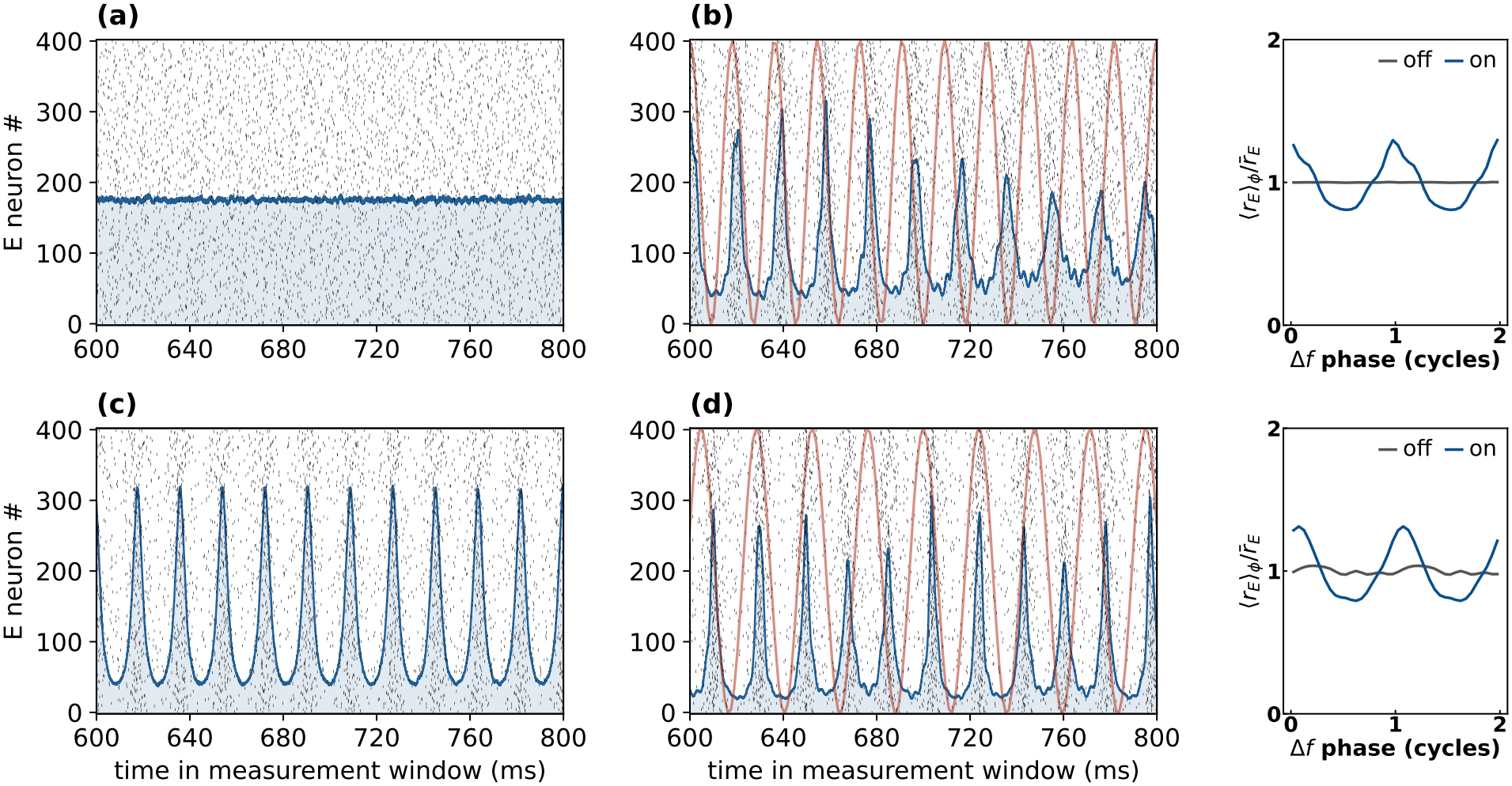
Beat-locked activity superposed on gamma. QIF network, *N* = 8000 per population, *A*_*f*_ = 35 per tone, carrier 300 Hz. Black ticks show spikes from 400 E neurons. Blue traces show the smoothed rate on a separate scale and red traces the scaled squared envelope. Both rows show 600–800 ms of the measurement window. *(a,b)* Field off/on at 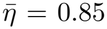, beat 55 Hz: induced gamma near 52 Hz dominates. *(c,d)* Field off/on at 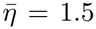, beat 42 Hz: autonomous gamma remains dominant. Right-hand panels fold rate on beat phase over 44 and 34 cycles, respectively, normalized to each condition’s mean (off gray, on blue; scale 0–2). Folding suppresses non-beat-locked gamma and exposes the smaller beat component; it does not establish gamma-amplitude gating or phase capture.

**Figure 13:**
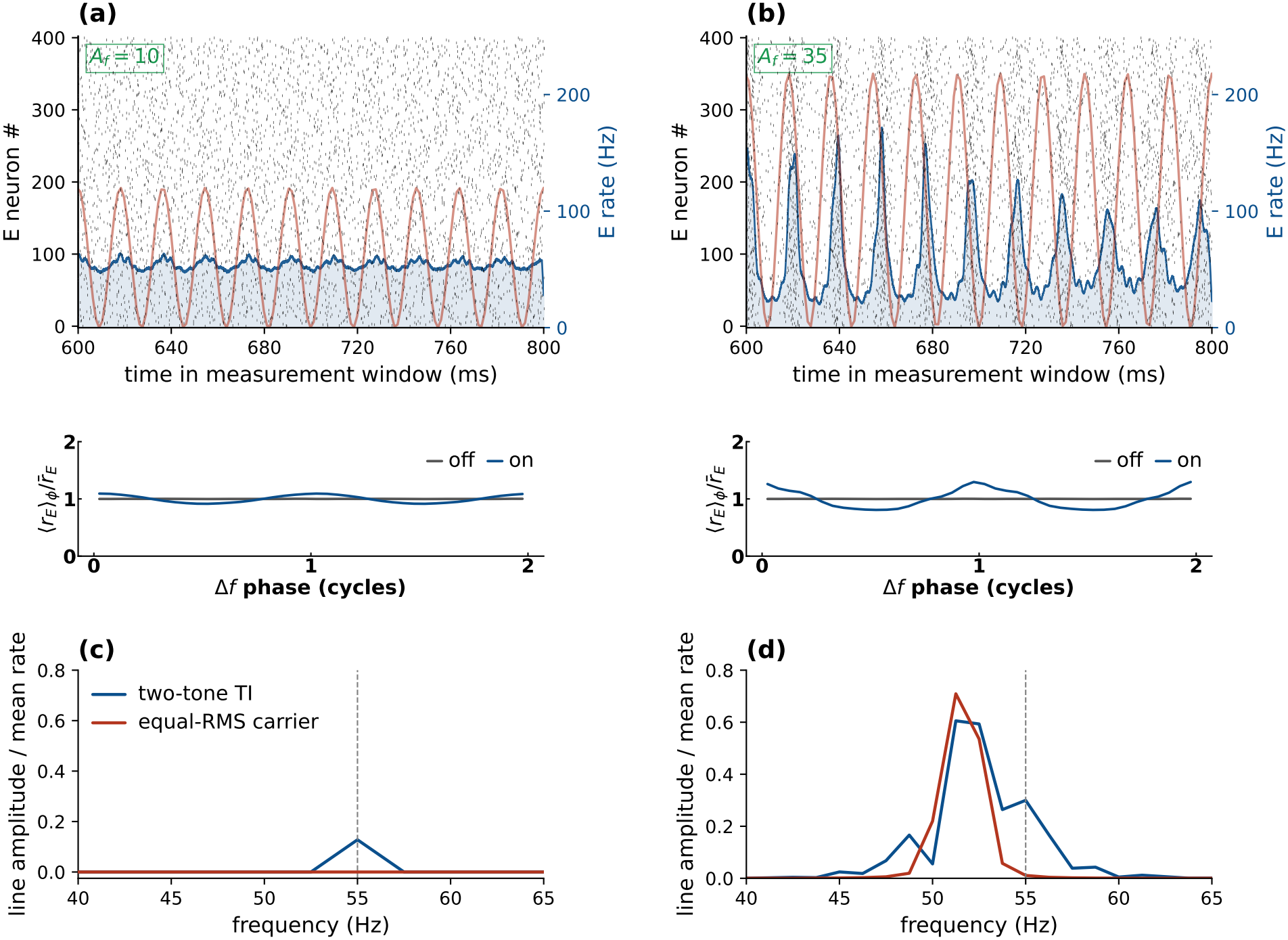
Spiking responses to TI and the single-carrier control in the mean field. Background 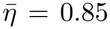, carrier 300 Hz, beat 55 Hz. *(a,b)* Spiking network under two-tone TI at *A*_*f*_ = 10 and 35 per tone. Black ticks show spikes from 400 of 8000 E neurons. Blue traces show population rate on a common scale and red traces the scaled squared envelope. Panels below the rasters show mean-normalized phase folds (off gray, on blue). Beat depths at this cutoff are about 0.09 and 0.3, with mean-rate increases of 2.8% and 10.5%; the larger input also induces gamma. *(c,d)* Mean-field spectra under TI (blue) and the equal-RMS single carrier of peak amplitude 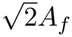 (red), normalized to mean rate. Both induce gamma at the larger input; TI adds the 55 Hz beat (dashed). Hann windows span 800 ms after 800 ms settling. Spiking panels use *V*_peak_ = 100; weak-drive depth depends on cutoff and population size. RMS matching is of input current in model units, not physical power.

At 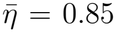 and *A*_*f*_ = 10, the original finite-cutoff run gives beat depth 0.09 and a 2.8% mean-rate increase. Its quantitative depth remains unconverged because of cutoff and population sensitivity (Supplementary Material, §S4.7–S4.8). The estimated rectified E-drive shift remains below 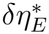, the shift in excitatory drive required to cross the Hopf while holding the inhibitory drive fixed. At 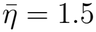, the original finite-cutoff run gives a 42 Hz depth of about 0.02 and a 1.6% mean-rate increase, while ongoing gamma dominates.

At *A*_*f*_ = 35 and 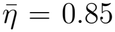, a line near 52 Hz dominates (depth 0.70), alongside the 55 Hz beat (depth 0.29). This is a finite-amplitude example: carrier averaging predicts that the rectified E-drive shift exceeds 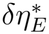 and destabilizes the averaged equilibrium. Direct mean-field integration reproduces the off-beat line, identifying the dominant response as field-induced gamma (Fig. 13d). The drive and stability estimates at both amplitudes are given in the Supplementary Material (§S4.9).

At 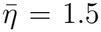, autonomous gamma near 53–54 Hz remains about four times larger than the 42 Hz beat component (Fig. 12d). Their coexistence produces slower burst-height variations. Mixing produces sidebands near 95 and 11 Hz, as in endogenous amplitude modulation [29]; these establish nonlinear mixing without distinguishing gamma-amplitude gating from phase modulation (Fig. S12b). Field-free gamma frequencies agree between the finite network and mean field (Fig. S12a).

To distinguish DC-induced oscillations from beat-dependent activity, we compare TI with an unmodulated carrier matched in RMS input current, in model units (Fig. 13c,d). In the mean field, their rectified E-drive shifts agree within 3% and their mean-rate increases are similar. At *A*_*f*_ = 35, both induce gamma near 51 Hz; TI also produces the 55 Hz beat. At *A*_*f*_ = 10, neither induces gamma, and TI alone produces a resolved beat response. This control has been tested only in the mean field; its spectral-leakage check is in the Supplementary Material (§S4.5).

At *A*_*f*_ = 35, population beat modulation exceeds the relative mean-rate change by about threefold. Across the two conditions, mean rate rises 8–11%, while beat depth rises from below 0.003 to 0.29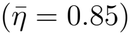 and 0.23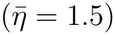 (Fig. S12c). The population beat coexists with weak individual locking. Median pairwise phase consistency rises from −0.02 to 0.003–0.005, and pooled vector strength from below 0.02 to 0.115–0.129. At 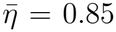, doubling the spike cutoff increases pooled vector strength by 46% but changes the rate lock-in by less than 1% (§S4.7). These finite-amplitude results do not establish the beat amplitude under weak physiological stimulation.

### 3.7 Realistic-head comparison of envelope and quadratic maps

Rampersad et al. studied how the TI envelope can be steered by changing the current ratio in a head model [51]. Here we compare the spatial predictions of envelope and quadratic detection for the same fields. In this single-subject geometric illustration, changing the current ratio moves the envelope and mean-square ROI centroids in opposite directions, while the quadratic beat map only rescales. Each centroid uses the top 10% of hippocampal nodes; it is not a whole-brain maximum. Figure 14 compares the maps of Table 1 for the Violante montage in IXI002, using the same polarizations and fixed 1:1 projection (§2.3).

**Figure 14:**
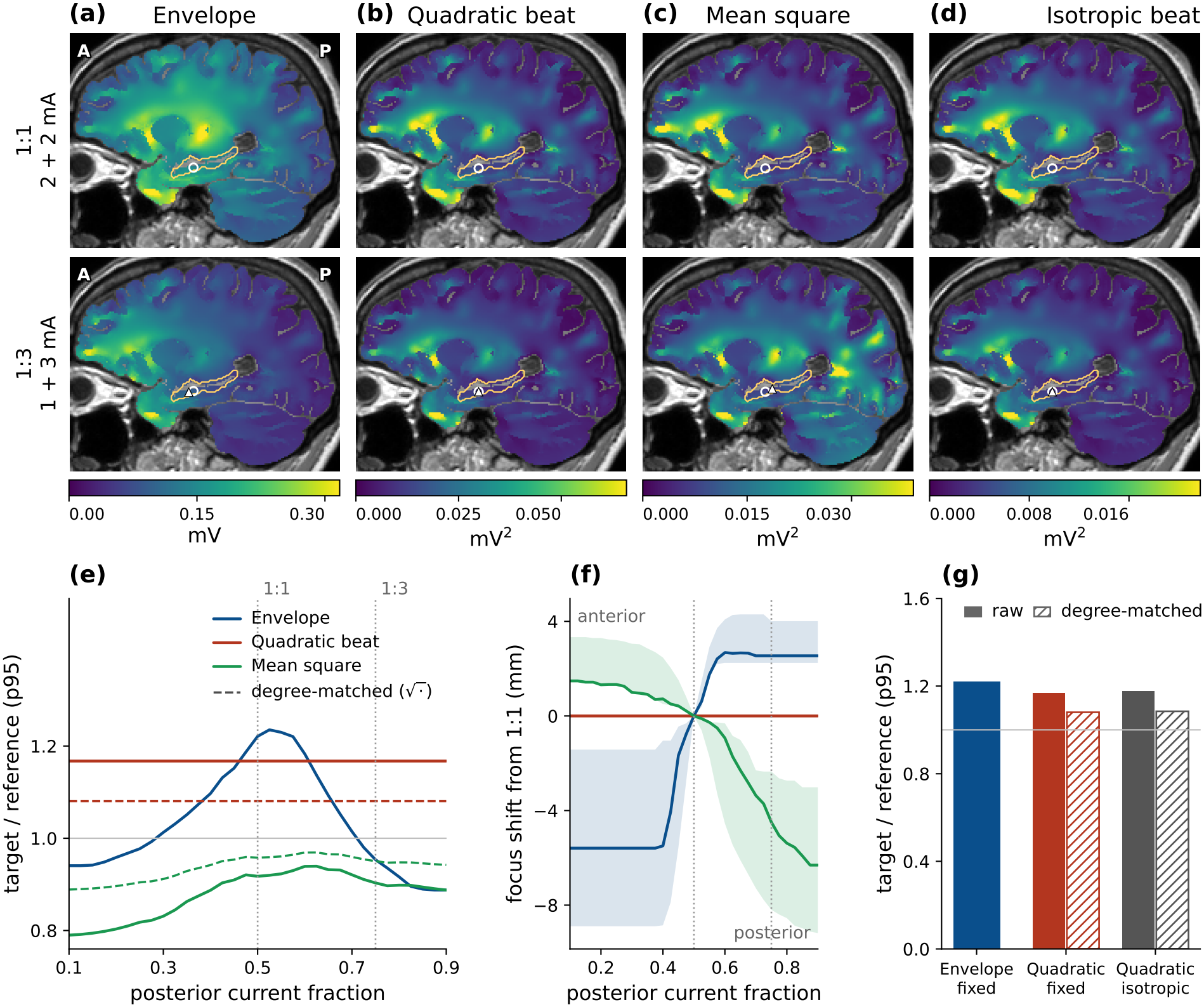
Envelope and quadratic maps in IXI002. Violante montage; left hippocampus outlined in gold, anterior to the left. *(a–d)* Sagittal maps at 2 + 2 mA (top) and 1 + 3 mA (bottom): envelope excursion, quadratic excursion, mean-square polarization, and isotropic beat. The first three use the fixed 1:1 envelope-maximizing direction. Each color scale ends at its 1:1 gray-matter 99th percentile. Circles and triangles mark the projected centroids of the top 10% of ROI nodes at 1:1 and 1:3, not whole-brain maxima. *(e)* Target-to-reference contrast; dashed curves use square-root maps to match degree. *(f)* Anterior focus displacement: top 10% (line), range over 5–50% (band), colors as in (e). *(g)* Contrasts at 1:1, raw (solid) and degree-matched (hatched). The reference is gray matter outside the ROI. All maps precede detector gain: the mean square *I* weights *Y*_DC_ = *σ*″*I*/2, but does not set its sign. The background is the T1-weighted image of IXI002 from the IXI dataset (CC BY-SA 3.0); this adapted figure is licensed CC BY-SA 4.0.

When the current ratio changes from 1:1 to 1:3, the product of the currents injected through the two electrode pairs decreases from 4 to 3 mA^2^. Consequently, both quadratic beat maps decrease to 75% of their original values at every node, to machine precision, while their normalized spatial distributions, contrast ratios, and focus locations remain unchanged. In contrast, the envelope focus shifts toward the electrode pair whose current decreases, whereas the mean-square focus shifts toward the pair whose current increases. For balanced currents, taking the square root of the quadratic map reduces its contrast from 1.17 to 1.08, below the envelope contrast of 1.22. The isotropically averaged beat map gives a contrast of 1.18, or 1.08 after taking its square root.

In this head model, the 95th-percentile contrasts depend on the tissue composition of the ROI. Among the nodes in the anterolateral region where the envelope exceeds the reference 95th percentile, 52% belong to white matter, compared with 25% in the entire ROI. When the ROI is restricted to gray matter, the contrast of the quadratic beat map decreases from 1.17 to 0.94, while that of the envelope decreases from 1.22 to 1.09 for balanced currents. Under these conditions, only the envelope map exhibits a contrast greater than one at the 1:1 current ratio, and none of the maps does so at 1:3 (Table 2). Moreover, none of the contrast measures based on the ROI mean exceeds one, regardless of tissue selection. These geometric contrasts do not establish physiological deep selectivity, which also depends on the anatomical distribution and orientation of the relevant neuronal compartments, their nonlinear response properties, and recurrent network amplification.

**Table 2:** Hippocampal maps under current-ratio changes. Contrasts divide the ROI p95 or raw mean by the reference p95; parentheses give square-root, degree-matched p95 contrasts. Focus shifts use the top 10% of ROI nodes, anterior positive. Indented rows restrict the contrasts to gray matter (GM); other entries use the gray- and white-matter ROI.

| Map | ROI mean<br>1:1 | p95 contrast<br>1:1 | p95 contrast<br>1:3 | Mean contrast<br>1:1 / 1:3 | Mean<br>change | Focus<br>shift |
|---|---|---|---|---|---|---|
| Envelope | 0.16 mV | 1.22 | 0.95 | 0.81 / 0.58 | −45% | +2.5 mm |
| GM only |  | 1.09 | 0.84 | 0.76 / 0.55 |  |  |
| Quadratic beat | 0.018 mV<sup>2</sup> | 1.17 (1.08) | 1.17 (1.08) | 0.61 / 0.61 | −25% | 0 mm |
| GM only |  | 0.94 (0.97) | 0.94 (0.97) | 0.51 / 0.51 |  |  |
| Mean square | 0.0094 mV<sup>2</sup> | 0.92 (0.96) | 0.90 (0.95) | 0.47 / 0.54 | +24% | −4.5 mm |
| GM only |  | 0.71 (0.85) | 0.76 (0.87) | 0.40 / 0.46 |  |  |

The envelope contrast peaks at 1.24 near balance. Once one carrier becomes weaker across most of the ROI, further imbalance changes amplitude more than focus; the mean-square focus moves continuously. Across all 32 combinations of montage, label, tissue definition, and focus fraction, the envelope shift remains anterior, the mean-square shift posterior, and the quadratic shift zero.

Radial projections preserve these directions but change contrasts more than the atlas label does (§S3.4). For the Violante montage, the laminar direction is defined at 934 of 1,568 ROI nodes. Along it, the envelope, quadratic beat, and mean-square maps reach median fractions 0.29, 0.11, and 0.12 of their respective orientation maxima (§S3.6). Across tissue interfaces, median ratios of projected maps (low to high conductivity) range from 1.13 to 1.34. Mesh convergence remains untested (§S3.7).

## 4 Discussion

### 4.1 Cellular access and nonlinear mixing require separate calibration

The JR and QIF models demonstrate how nonlinear mixing can generate a beat-frequency component that is subsequently amplified by recurrent network dynamics. Previous experimental and modeling studies provide complementary evidence for cellular mixing [8, 17] and network involvement [23, 24, 13]. However, the quantitative relationship between the applied electric field, the resulting local membrane polarization, the generation of the beat-frequency component, and its recurrent amplification has not been measured for physiologically relevant field amplitudes and kHz carrier frequencies. The short effective membrane time constants considered in Table S1 represent alternative access assumptions rather than measured field-to-membrane transfers under TI. Varying these time constants allows us to quantify how carrier attenuation affects the strength of the generated beat-frequency component.

At electric field amplitudes of order 1 V/m, membrane polarization changes the voltage that controls the opening and closing of voltage-gated ion channels. A direct effect of the applied field on the channel protein itself would require much stronger fields [52].^2^ Terminals can exhibit stronger field-induced polarization than neuronal somata [53, 54, 55]. However, a smaller compartment does not necessarily have a shorter membrane charging time, since the product of the specific membrane resistance and capacitance is independent of membrane area. Instead, the frequency-dependent membrane response to an extracellular electric field depends on membrane conductance, neuronal morphology, and stimulation mode, including the orientation of the field relative to the neuronal compartments. The distinction between these mechanisms and the membrane charging observed under strong electric field pulses is discussed in the Supplementary Material (§S1).

Even under relatively favorable assumptions about carrier access, the equivalent low-frequency polarization generated by quadratic mixing at physiologically relevant field amplitudes is of the order of one microvolt, and it scales with the square of the assumed field-to-membrane coupling (Fig. 7). Whether recurrent amplification can compensate for such a small input in the presence of neuronal fluctuations and at physiologically realistic distances from a Hopf bifurcation remains an open question.

Missey et al. reported suppression of epileptic biomarkers in patients receiving TI stimulation with carrier frequencies in both the lower and upper kHz ranges [56]. According to their Methods section, one center used carriers at 1300 and 1430 Hz, whereas the other centers used carriers at 9000 and 9130 Hz. For these two pairs of frequencies, our isopotential membrane model with *τ*_*m*_ = 0.2 ms predicts that the beat source generated at the higher carrier frequencies is 3.0% of that generated at the lower frequencies, assuming equal local electric field amplitudes. Their abstract and Results give 1000 and 1130 Hz for the lower pair, which yields 2.1% under the same assumptions. Although these experimental observations challenge the assumed frequency dependence of membrane polarization, they do not provide a direct test of that access hypothesis. The carrier frequencies differed between experimental centers, and the local membrane polarizations were not measured. Moreover, a nonlinear or saturating physiological response could reconcile substantially different beat-source amplitudes with comparable changes in epileptic biomarkers.

### 4.2 Detector laws predict different spatial responses

The realistic-head model illustrates how different detector laws lead to different spatial predictions, even before accounting for the state dependence of the detector and recurrent network amplification. The invariance of the normalized quadratic beat map under changes in the current ratio follows directly from the product of the two local polarization amplitudes, provided that the spatial field distributions and linear coupling remain unchanged. In contrast, the opposite displacements of the envelope and mean-square centroids are specific to the anatomy and electrode montages considered here and do not necessarily generalize to other stimulation configurations. A sufficiently sharp rectifying mechanism may approximate envelope following over a finite range of stimulation amplitudes, whereas smoothing of the nonlinear transfer function or heterogeneity across neurons restores quadratic scaling at smaller amplitudes. Measurements of amplitude scaling and harmonic content therefore provide complementary approaches to distinguishing between these detector laws.

The connection to the experimental results of Violante et al. [46] is a hypothesis generated by these maps. In their reference model and cadaver measurements, the anterior hippocampus showed greater envelope modulation relative to the posterior hippocampus at 1:3 than at 1:1. The reference model used 1 + 1 and 0.5 + 1.5 mA. In the functional MRI experiment, the corresponding currents were 2 + 2 and 1 + 3 mA, as in our simulations. During the 32 s encoding blocks, stimulation at the 1:3 current ratio reduced the evoked blood-oxygen-level-dependent (BOLD) response relative to both sham (*P* = 0.006) and the 1:1 condition (*P* = 0.015), whereas the 1:1 condition did not differ significantly from sham (*P* = 0.953). However, the interaction between stimulation condition and hippocampal region was not statistically significant (*P* = 0.76). Thus, the study did not establish a spatial displacement of the physiological response. Indeed, significant voxelwise reductions in the BOLD response relative to sham were not restricted to the anterior hippocampus, affecting 30% of anterior, 25% of posterior, and 2% of middle hippocampal voxels.

In the IXI002 head model, changing the current ratio from 1:1 to 1:3 increases the hippocampal mean-square polarization by 24%, while reducing the mean envelope excursion by 45% and both quadratic beat maps by 25%. For a fixed and spatially uniform sigmoid curvature, the magnitude of the DC source averaged over the ROI therefore increases by 24%. In contrast, the additional mean shift resulting from nonlinear rectification of the beat-frequency response falls to (3/4)^2^ ≈ 0.56 of its 1:1 value, assuming unchanged network gain and a weak-response regime. The increase in the DC source is consistent with the stronger BOLD suppression observed experimentally at the 1:3 current ratio, provided that this source reduces neuronal activity and that the hemodynamic response preserves this relationship. A slow linear hemodynamic response would strongly attenuate a zero-mean 5 Hz oscillation while remaining sensitive to a sustained change in neuronal activity over the stimulation period. However, nonlinear neuronal or vascular responses could also convert the beat-frequency modulation into a mean change or modify the response to the encoding task.

The interpretation of spatial selectivity also depends on the tissue composition of the hippocampal ROI. In our head model, the apparent preferential concentration of the quadratic beat map disappears when the analysis is restricted to gray matter. Furthermore, aligning the detector with the local hippocampal laminar direction reduces the envelope, quadratic beat, and mean-square maps to median fractions 0.29, 0.11, and 0.12 of their maxima over orientation. These observations highlight the importance of identifying the neuronal compartments responsible for carrier access and nonlinear mixing.

The comparison with the experimental results does not, however, identify the underlying biological detection mechanism. Although the mean envelope excursion decreases substantially at the 1:3 current ratio, it can increase locally (Supplementary Material, §S3.5), allowing for spatially selective or threshold-dependent responses. Moreover, maintaining the sum of the electrode-pair currents does not preserve the local RMS polarization, and the absence of a statistically significant difference between the 1:1 and sham conditions does not establish the absence of an effect. Heterogeneous detector curvature and unknown recurrent and hemodynamic gains could also change the predicted ordering of the stimulation conditions. Spatially resolved measurements of both sustained and beat-frequency responses, under controlled membrane polarization and network state and including an equal-RMS unmodulated carrier control, would discriminate these hypotheses.

### 4.3 Field-induced oscillations and resonant amplification

At sufficiently high electric field amplitudes, TI and unmodulated carriers can exhibit similar excitation thresholds [30, 32], and stimulation of peripheral nerves does not necessarily require envelope detection [31]. Our weak-stimulation analysis addresses the modulation of ongoing neuronal activity, with no transition to a different dynamical regime, as is relevant to the experimental observations of [27]. In contrast, the finite-amplitude QIF simulations illustrate how a rectification-induced increase in effective excitatory drive can bring the network across a Hopf bifurcation.

In these models, TI can generate oscillatory activity through two distinct mechanisms. In the first, nonlinear mixing generates a component at the beat frequency, which is subsequently amplified by the recurrent network according to its frequency-dependent susceptibility. In the second, the DC source generated by rectification modifies the operating point of the network and can induce oscillations at an intrinsic network frequency that does not necessarily coincide with the beat frequency. The latter mechanism does not require the presence of two interfering carriers, as demonstrated by the equal-RMS single-carrier control in the PING mean-field model. Consequently, the appearance of oscillatory activity during TI does not, by itself, constitute evidence of beat-frequency demodulation. The transition between these response regimes depends on both stimulation amplitude and the initial dynamical state of the network, and the simulations presented here do not establish a physiological stimulation threshold. The laminar extension described in the Supplementary Material (§S6) explores the interaction between two resonant frequency bands for carrier frequencies well below the kHz range typically used in TI.

The common mechanism of recurrent amplification for TI and tACS follows from the equivalence of their linear responses when the effective input, network operating point, and observable are matched. This interpretation is consistent with previous studies of excitatory–inhibitory network models [22, 42] and studies of phase locking under tACS and AM stimulation [57, 58, 4]. At finite stimulation amplitudes, however, stimulation-induced changes in the operating point can modify the relative responses to the two stimulation protocols.

Another important aspect of recurrent amplification is its frequency selectivity. Since the models considered here describe individual cortical columns, the increase in the relaxation time near the Hopf bifurcation does not imply a corresponding divergence of spatial correlation lengths. For a reverberation time *τ*_rev_ = 1/*γ*, the quality factor is *Q* = *πf*_0_*τ*_rev_, and the full width at half maximum of the power resonance is approximately 1/(*πτ*_rev_) in the weak-damping limit. Neuronal relaxation times of a few hundred milliseconds, comparable to those reported in [59], would yield quality factors of the order of ten and resonance bandwidths of the order of 1 Hz for an oscillation at 10 Hz. Under these conditions, even relatively small differences between the beat frequency and the intrinsic resonant frequency could substantially reduce the resonant gain of the beat response. However, the experimentally measured relaxation times reported in [59] are not specifically associated with an alpha-frequency oscillatory mode, so this estimate should be regarded as illustrative.

### 4.4 Efficiency depends on the generated drive

The source-amplitude ratio of 2–5% obtained in §1.2.5 assumes that the membrane polarization amplitude of each TI carrier is equal to that produced by the direct low-frequency stimulation. If the comparison is instead based on matching the total peak polarization, the ratio is reduced by a factor of two, giving *R*_det_ ≃ |*σ*″| *ε*/(4*σ*′). In both cases, the common recurrent amplification factor cancels in the linear-response regime.

Experimentally measured DC field-to-membrane coupling coefficients range from 0.12 to 0.18 mV per V/m in the hippocampus (0.21 mV per V/m at 10 Hz) [60, 61], and can reach 0.5 mV per V/m in cortical layer 5/6 pyramidal neurons [48]. Models calibrated against human intracranial recordings estimated peak cortical fields of about 0.8 V/m at 2 mA [62, 63]. These estimates and measurements constrain illustrative input budgets but leave the frequency dependence of kHz coupling undetermined. For an electric field amplitude of *E*_*j*_ = 0.5 V/m per carrier, a coupling coefficient of λ_0_ = 0.5 mV per V/m, a carrier frequency of *f*_*c*_ = 2 kHz, and an assumed membrane time constant of *τ*_*m*_ = 0.2 ms, the resulting polarization amplitude is *ε* ≈ 0.092 mV. At the reference operating point *v*^∗^ = 8.30 mV, this corresponds to a source-amplitude ratio of approximately 0.73% under total-peak matching, or 0.8% if the polarization amplitude is rounded to 0.1 mV. These values are assumed input budgets; they are neither measured nor inferred polarization amplitudes at any detection site.

For balanced TI and direct sinusoidal stimulation with equal peak polarization at the same operating point, we obtain a numerical estimate of 0.348 for the supremum of the carrier-averaged open-loop fundamental-amplitude ratio over the class of bounded, nondecreasing memoryless transfer functions (Supplementary Material, §S5, Eq. (S13)). Within the sigmoid family, approaching this value requires an extremely sharp transfer function and an operating point close to its threshold, conditions that are unlikely to characterize a population-averaged firing-rate response. This estimate does not apply to dynamic detection mechanisms such as those described by the QIF model.

The weaker effects of TI relative to tACS reported by Vieira et al. [27] are consistent with a smaller effective beat-frequency source. However, membrane polarization amplitudes at the putative detection sites were not matched between stimulation protocols (Supplementary Material, §S5.1). Furthermore, the phase-locking value (PLV) depends on both baseline activity and the dynamical state of the network. A quantitative experimental estimate of the nonlinear detection coefficient would therefore require systematic variation of calibrated local polarization amplitudes, using a common neuronal observable and comparable network states.

### 4.5 Limits of the population description

When the electric field acts through a pathway involving synaptic filtering before nonlinear detection, the carrier components reaching the detector are further attenuated. The choice of neuronal model is also important. For example, Hodgkin–Huxley and Frankenhaeuser–Huxley models reproduce stimulus-induced firing responses that are not captured by the tested leaky, exponential, and adaptive exponential integrate-and-fire models [64]. Furthermore, neuronal noise, additional sources of cellular heterogeneity, and interactions between cortical columns may broaden or shift the resonances predicted by our deterministic population models.

Experimental studies in humans have reported peripheral effects without detectable changes in the central neuronal observables considered [65], as well as an absence of significant modulation of resting-state alpha power in occipito-parietal regions [66]. However, the absence of detectable effects during resting-state activity does not exclude modulation of task-related alpha oscillations, as reported by Thiele et al. [67]. Access, the generated sources, and circuit tuning therefore need to be measured in the same experimental preparation and under comparable dynamical conditions.

### 4.6 Falsifiable predictions and tests

Interpreting experimental measurements of spike timing and responses under synaptic blockade requires distinguishing the nonlinear detection mechanism from recurrent network amplification. This requires independent measurements of amplitude scaling, harmonic content, and recurrent gain (Table 3).

**Table 3:** Experimental tests separating the proposed mechanisms. The existing evidence and the qualifications of each prediction are detailed in the Supplementary Material (§S7.3). RMS matching refers to the local detector input rather than to electrode or tissue power.

| Model prediction | Discriminating measurement |
|---|---|
| Carrier access and detector dynamics | Vary the carrier frequency and the network operating point while keeping the beat frequency fixed. Measure local membrane polarization and recurrent gain independently. Estimate the beat source, normalize it by the product of the local carrier polarization amplitudes, and compare its magnitude and phase across conditions. |
| Quadratic versus envelope detection | Vary the two carrier amplitudes independently and then together. In the weak-input regime, a quadratic detector generates a beat component proportional to the product of the two polarization amplitudes, whereas the peak-to-peak response of an ideal envelope follower scales with the smaller polarization amplitude. Measure amplitude scaling and harmonic content away from resonance or correct for frequency-dependent network gain. |
| Invariance of the quadratic spatial pattern | Vary the current ratio while maintaining electrode positions, carrier frequencies, and network state. Compare normalized spatial maps of the physiological beat response, with the projection direction at each site held fixed. Use a cortical gray-matter reference to assess deep selectivity. Measure stimulation-induced mean shifts and repeat the measurements at lower amplitudes to test for changes in network state. |
| Resonant amplification | Sweep the beat frequency across the intrinsic resonance for different network operating points, measuring the resonance frequency, peak amplitude, and bandwidth. Compare with direct tACS producing an equivalent effective source to test whether both stimulation protocols share the same recurrent amplification mechanism. |
| Population modulation and mean-rate changes | Measure the beat-frequency modulation of the population firing rate and the change in mean firing rate in the same units. Combine synaptic blockade with independent measurements of cellular mixing to test the contribution of recurrent amplification. Distinguish population firing-rate modulation from phase locking of individual neurons. |
| Steady versus beat-dependent effects | Compare TI with a single unmodulated carrier at matched local RMS detector input and stimulation duration. Check that the DC detection coefficient varies negligibly across the carrier interval. Measure changes in mean activity, oscillations at intrinsic network frequencies, and the beat-frequency component separately. |

The harmonic content of the measured neuronal response does not necessarily reflect that of the underlying detector. For example, in the two-pole approximation, when the beat frequency matches the network resonance and *Q* = 10, a second-harmonic-to-fundamental amplitude ratio of 20% at the detector (that of an ideal envelope follower; Supplementary Material, §S2.4) is reduced to approximately 0.7% in the measured response. Under these conditions, an envelope-following detector could be incorrectly identified as a quadratic detector. One way to reduce this distortion is to stimulate away from resonance, choosing a beat frequency Δ*f* ≃ *f*_0_/4. Both the fundamental and its second harmonic then lie below the resonant frequency, where the network gain varies more slowly with frequency. For *Q* = 3–30, the corresponding gain ratio is |*G*(2Ω)/*G*(Ω)| ≈ 1.22–1.25. Alternatively, the frequency-dependent network gain could be estimated experimentally using a weak direct tACS frequency sweep, with calibrated local membrane polarization and linear source conversion, at the same network operating point. The measured harmonic ratio could then be corrected for the differential amplification of its frequency components, provided that the network remains in the linear-response regime.

## 5 Conclusion

The neuronal response to TI stimulation involves three distinct processes: field-induced membrane polarization (access), nonlinear generation of low-frequency components (detection), and recurrent network amplification. In the weak-input regime, a static scalar detector with nonzero curvature generates a beat-frequency source proportional to the product of the two carrier polarization amplitudes and a DC source proportional to the sum of their squares. The sign of the DC source depends on the underlying detection mechanism, since the static JR detector and the dynamic QIF model at high carrier frequency can give opposite signs. Envelope and quadratic detector laws also lead to different spatial predictions. For fixed spatial field distributions, linear field-to-membrane coupling, and neuronal state, changing the current ratio rescales the quadratic beat map without modifying its normalized spatial distribution. In contrast, the opposite shifts of the envelope and mean-square centroids observed here are specific to the head model and electrode montages considered. In a source-free region with homogeneous isotropic conductivity, a constant coupling vector, and uniform scalar quadratic detection, the magnitude of the DC source has no strict interior maximum.

Close to a Hopf bifurcation, the linear recurrent amplification of a resonant input increases inversely with the damping of the corresponding oscillatory mode. This amplification mechanism is shared by TI and direct tACS when their effective sources and network operating points are matched. In the pinned JR column and in the weak-response regime, recurrent amplification preferentially enhances beat-frequency modulation relative to the mean response, although nonlinear rectification of the amplified oscillation increasingly contributes to the mean shift as the network approaches the bifurcation. At larger stimulation amplitudes, a steady shift alone can modify the dynamical state of the network and induce gamma oscillations, as an equal-RMS unmodulated carrier also does in the mean-field model. Thus, the emergence of oscillatory activity during TI does not necessarily imply detection of the beat frequency.

The quantitative effectiveness of these mechanisms under physiological conditions remains an open question, because the coupling between kHz electric fields and the relevant neuronal compartments remains to be calibrated. Measurements of local membrane polarization, independent variation of carrier amplitudes, systematic exploration of beat frequencies and network states, and appropriate equal-RMS single-carrier controls distinguish these mechanisms. Understanding and optimizing TI stimulation requires distinguishing the mechanisms that generate the effective neuronal input from those that determine the network response to that input.

## Code and data availability

The public repository at https://github.com/giulioruffini/TI-demodulation-paper contains the neural simulations, numerical controls, cached results, and figure scripts under the `jne-submission-v2` tag (commit 3ba9033). The guide `README_AI.md` links results to code and data. The script `verify_receiver_controls.py` checks the common equilibrium of the two Jansen–Rit models, the PING frequency criterion, and the sensitivity of spike timing to the voltage cutoff. For the head model, the repository provides arrays, summary statistics, a script to redraw Fig. 14, and a NumPy check of the current-ratio sweep. The field solver and the scripts that generate the maps and statistics depend on Neuroelectrics’ proprietary TI library and are excluded from the release. Recomputing the maps and statistics requires the IXI002 fields and labels. The interface analysis also requires the mesh and electric potentials. The corresponding author will provide the supporting head-model data privately on request. Code and summary outputs are licensed CC BY 4.0. The maps and T1 slice derived from the IXI002 MRI (CC BY-SA 3.0) are licensed CC BY-SA 4.0 with IXI attribution. A planned FreeSurfer-only per-node export under the same license will cover the regional statistics but exclude the atlas-label and interface analyses. Zenodo archives an earlier article and supplement at doi:10.5281/zenodo.24145177.

## Acknowledgments

GR, BM, RS and FC have received funding from the European Research Council (ERC) under the European Union’s Horizon 2020 research and innovation programme (grant agreement No 855109, GALVANI). Spain’s Ministerio de Ciencia, Innovación y Universidades (MICIU) and Agencia Estatal de Investigación (AEI) partially supported CM, RdP and SC. Grants PID2024-162400OB-C22 (CM and RdP) and PID2024-162400OB-C21 (SC) were funded by MICIU/AEI/10.13039/501100011033 and the European Regional Development Fund (FEDER). MICIU/AEI/10.13039/501100011033 also funded the María de Maeztu Unit of Excellence grant CEX2021-001164-M (CM and RdP) and the Severo Ochoa Center of Excellence grant CEX2021-001165-S (SC). CM, RdP and SC also received support from Fundación Humanismo y Ciencia through the Instituto Zapata-Briceño de Neurociencia para la Investigación de la Inteligencia Humana. The head model uses the publicly available IXI002 MRI (CC BY-SA 3.0). This computational study involved no participant recruitment or new human or animal experiments.

## Use of generative AI

The authors used Anthropic Claude, OpenAI ChatGPT, and OpenAI Codex to assist with manuscript editing, programming, numerical checks, and figure preparation. The authors reviewed the text and figures, assessed the numerical checks described in Methods, and take responsibility for the analysis, its interpretation, and the manuscript.

## Author contributions

Using the CRediT taxonomy: **G. Ruffini**: conceptualization, methodology, formal analysis, software, investigation, visualization, writing (original draft), supervision, funding acquisition. **R. Salvador**: conceptualization (current-ratio steering), methodology (head modeling), software, formal analysis, data curation, visualization. **B. Mercadal**: writing (review and editing). **R. de Palma Aristides**: writing (review and editing). **F. Castaldo**: conceptualization, writing (review and editing). **S. Canals**: supervision, writing (review and editing), funding acquisition. **C. Mirasso**: supervision, writing (review and editing), funding acquisition. All authors read and approved the final manuscript.

## A Notation and units

The complete notation table is in the supplement (Table A1). JR and LaNMM voltages are in mV and rates in s^−1^. MPR mean voltage and current-like inputs are dimensionless. QIF simulations use ms and ms^−1^, with rates converted to Hz where indicated. The uncoupled MPR derivation uses membrane-time units (Appendix B.3). Use a common time unit in each formula. The FEM direction **n**^∗^ maximizes the envelope at balanced currents and stays fixed during the ratio sweep. Elsewhere a superscript star marks an equilibrium or a critical parameter value. An overbar denotes a mean 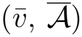, a distribution center 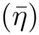 or complex conjugation 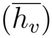. Subscripts E and I identify excitatory and inhibitory populations, distinct from field and current variables.

## B Simulated models: equations and parameters

For a synapse from population *Y* to *X*, the resulting first-generation neural mass model (NMM1) equations are [10]

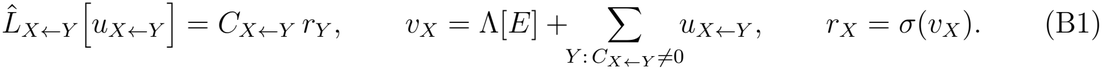

The operator 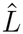 is the inverse synaptic filter, *u*_*X* ←*Y*_ its postsynaptic potential, *C*_*X* ←*Y*_ the connectivity, and Λ[*E*] the direct polarization caused by the applied field *E* (V/m). The rates *r*_*X*_, *r*_*Y*_ are in s^−1^, the potentials *v*_*X*_, *u*_*X* ←*Y*_ in mV, and the pathway weights *C*_*X* ←*Y*_ dimensionless. This field contribution enters alongside the synaptic potentials, without first passing through a synapse.

### Jansen–Rit column

Writing *y*_0_ for the excitatory PSP driving the interneurons, *y*_1_ and *y*_2_ for the excitatory and inhibitory PSPs onto the pyramidal population, external input *p*, and the applied-field perturbation *s* (§1.2.2) entering the pyramidal sigmoid,

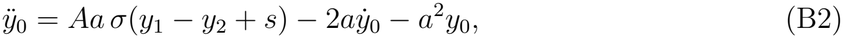

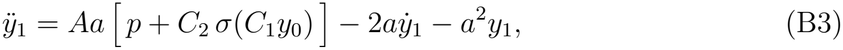

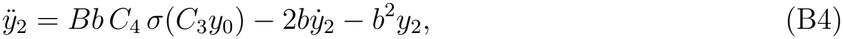

The pyramidal output passes through *h*_*e*_ to give *y*_0_; the excitatory and inhibitory interneurons receive *C*_1_*y*_0_ and *C*_3_*y*_0_, and return through weights *C*_2_ and *C*_4_. The excitatory and inhibitory impulse responses are *h*_*e*_(*t*) = *Aa te*^−*at*^ and *h*_*i*_(*t*) = *Bb te*^−*bt*^ for *t* ≥ 0. The equations are integrated as six first-order ODEs; the LFP proxy is *v* = *y*_1_ − *y*_2_ [34]. Table 4 gives the reference parameters, with excitatory and inhibitory synaptic decay times of 10 and 20 ms. Methods specifies the external-rate *p* and connectivity *C* sweeps used to change the operating state.

**Table 4:** Jansen–Rit parameters [34].

| Symbol | Meaning | Value |
|---|---|---|
| *A*, *B* | excit./inhib. PSP gain | 3.25, 22 mV |
| *a*, *b* | synaptic rates | 100, 50 s<sup>−1</sup> |
| *v*<sub>0</sub>, *e*<sub>0</sub>, *ρ* | sigmoid inflection, max rate/2, slope | 6 mV, 2.5 s<sup>−1</sup>, 0.56 mV<sup>−1</sup> |
| *C* | global connectivity | 135 |
| *C*<sub>1</sub>, *C*<sub>2</sub>, *C*<sub>3</sub>, *C*<sub>4</sub> | couplings | *C*, 0.8*C*, 0.25*C*, 0.25*C* |
| *p* | external input (bifurcation knob) | 0–400 Hz |

The alpha limit cycle lies between Hopf points near *p* = 90 and 316 s^−1^. It coexists with a lower stable fixed point up to the saddle-node on an invariant circle (SNIC, *p* ≈ 114), then with a large-amplitude cycle up to its saddle-node near *p* = 137. The SNIC terminates the large-amplitude branch, not the alpha cycle.

### B.1 Operating-point index and sigmoid curvature

Because the static source scales with *σ*″(*v*^∗^), its state dependence can be expressed through the Population Excitation–Inhibition Index (PEIX) [28], which measures the operating point’s signed departure from maximal sigmoid slope,

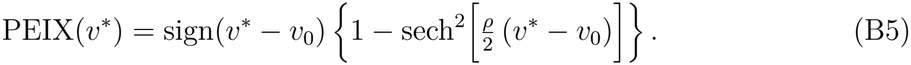

It is zero at *v*_0_ and approaches ±1 in the saturated tails, with positive sign above *v*_0_. For the logistic, *σ*′/*σ*′(*v*_0_) = 1 − |PEIX|, *σ*′(*v*_0_) = *e*_0_*ρ*/2, and 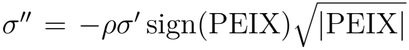. Thus this model-derived state index determines the side and saturation, while mixing follows curvature: zero at the inflection and in the tails, largest on the flanks.

### B.2 Static rate with dynamic synapses

In NMM2, *u* denotes the postsynaptic potential divided by the pathway’s steady voltage gain, so it has the same units as the presynaptic firing rate *r* [42]. For a self-coupled population,

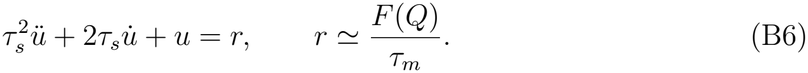

The filter equation is exact for this synapse. The rate follows the static curve when *Q* varies slowly relative to population relaxation. For the single excitatory synapse of §1.2.1, *a* = 1/*τ*_*s*_, the gain is *Aτ*_*s*_, and the physical potential is *Aτ*_*s*_*u* in mV.

### B.3 Static and dynamic MPR mixing

Here time is measured in units of *τ*_*m*_, rate in units of 1/*τ*_*m*_, and *ω* is angular frequency in membrane-time units; its physical value is *ω*/*τ*_*m*_. The steady-rate curve *F* (§1.2.8, Eq. (13)) averages the single-neuron rate 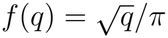 for *q* > 0, and zero otherwise, over the excitability distribution. Here *q* = *η* + *I* is the neuron’s constant total drive and *η* its excitability. An uncoupled MPR population at drive *Q* has equilibrium rate *r*^∗^ = *F* (*Q*). A weak current *I*_ac_ cos *ωt* changes its mean rate. To second order in *I*_ac_, the carrier-averaged shift of *r* is 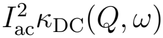, where

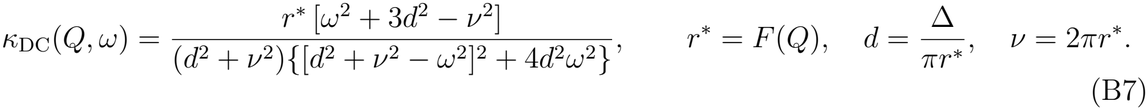

The physical rate shift is 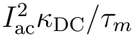. The normalized eigenvalues are −*d* ± *iν*. In physical units the relaxation rate *d* and ringing angular frequency *ν* become *d/τ*_*m*_ and *ν/τ*_*m*_, respectively.

For Eq. (B7), expand about (*r*^∗^, *v*^∗^) with dimensionless mean voltage *v*^∗^ = −*d*/2. The Jacobian and unit-current phasor are

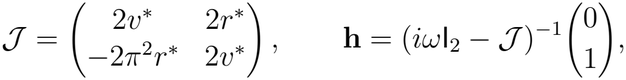

where I_2_ is the identity matrix and the first-order response is *I*_ac_ Re(**h***e*^*iωt*^). Writing *h*_*r*_, *h*_*v*_ for its rate and voltage components, with an overbar denoting complex conjugation and Re the real part, the carrier-averaged quadratic source per 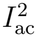 is

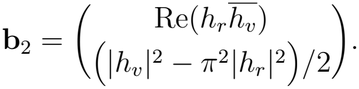

The mean second-order correction is 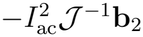; its rate component gives Eq. (B7).

The low- and high-frequency limits are

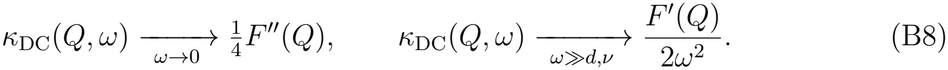

In the first limit the population tracks its static curve, whose curvature rectifies the input. In the second, the voltage excursion is approximately *I*_ac_/*ω*; its square supplies a slow drive that the population reads through *F* ′. Above the inflection of *F*, these limits have opposite signs and the coefficient vanishes at 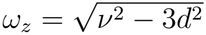. The 300 Hz and kHz carriers are on the fast side for the parameters of the pyramidal–interneuron network gamma (PING) circuit studied here. That classification is parameter-dependent: a shorter effective membrane time can bring the same physical carrier into the adiabatic regime.

For *r* > 0, set *x* = log(*πr*). Eliminating 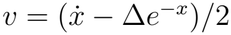 from Eq. (12) gives

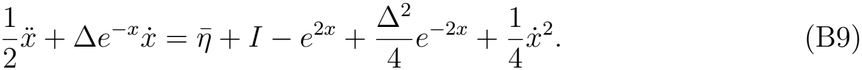

For two weak tones *I*_*j*_ cos(*ω*_*j*_*t*) with 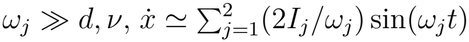 at first order. The cross term in 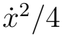 supplies the beat drive of amplitude *I*_1_*I*_2_/(*ω*_1_*ω*_2_).

## Footnotes

1 The eigenmode frequency *ω*_0_ differs from the undamped natural frequency of the equivalent oscillator, 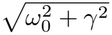, and from its resonance frequency, 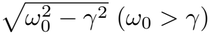. A frequency-dependent numerator in the transfer function can further shift the resonance peak.

2 That review places direct effects at 10 kV/m to GV/m, depending on molecule and protocol, and excludes fields below 0.1 kV/m, where it expects them to be negligible against thermal noise.

