## Supplementary Material for "The cortical column as a tuned receiver: a network mechanism for temporal-interference stimulation"

E-mail: giulio.ruffini@neuroelectrics.com

#### Supplementary Material

Derivations, simulation protocols, numerical controls, and head-model sensitivity analyses for temporal interference. Table A1 defines the notation used in both documents.

#### Contents

**Notation and units** **3**

**S1 Carrier access** **7**
- S1.1 Compartment access and the passive-cable estimate 7
- S1.2 Measured responses and candidate access sites 7
- S1.3 Access assumptions in related models 8

**S2 Detection and harmonic signatures** **11**
- S2.1 Dynamic detection coefficient 11
- S2.2 Fixed-voltage mixing and carrier exponents 11
- S2.3 Field coupling and steady-state recurrent gain 12
- S2.4 Harmonic signatures of detector laws 12
- S2.5 Harmonic ladder and mixed detectors 13
- S2.6 AM-surrogate and genuine two-tone comparisons 14
- S2.7 The cubic Hopf normal form lacks a quadratic mixer 14

**S3 Spatial maps** **16**
- S3.1 Envelope-mean subharmonicity 16
- S3.2 Isotropic orientation averages 16
- S3.3 Head-model procedure 16
- S3.4 Sensitivity of focus displacement 18
- S3.5 Envelope and mean-square changes under current-ratio steering 19
- S3.6 Field orientation relative to hippocampal anatomy 20
- S3.7 Continuum bounds and recovered interface jumps 21

**S4 Recurrent amplification and numerical checks 25**

#### Supplementary figures

- S1 Two-tone drive to the superficial pyramidal population . . . 36
- S2 Stimulation in the laminar column . . . 37
- S3 Resonant gain under direct alternating-current stimulation . . . 29
- S4 Frequency dominance in the oscillatory Jansen–Rit column . . . 29
- S5 Carrier attenuation and membrane access time . . . 9
- S6 Two-tone stimulation at a kilohertz carrier frequency . . . 9
- S7 Two-tone drive to the deep pyramidal population . . . 38
- S8 PING resonance under amplitude modulation . . . 30
- S9 Closed-loop Jansen–Rit response to kilohertz stimulation . . . 10
- S10 Coupling and mode selection in the PING mean field . . . 30
- S11 Beat modulation and mean-rate shift in the Jansen–Rit column . . . 31
- S12 Beat modulation and mean-rate shift in the spiking network . . . 31
- S13 Envelope and quadratic spatial maps . . . 24

### Notation and units

Table A1 groups the symbols by their role in the calculation. JR and LaNMM voltages are in mV and rates in $s^{-1}$. MPR mean voltage and current-like inputs are dimensionless. QIF simulations use ms and $ms^{-1}$, with rates converted to Hz where indicated. The uncoupled MPR derivation uses membrane-time units (Appendix B.3). Use a common time unit in each formula. The FEM direction $\mathbf{n}^*$ maximizes the envelope at balanced currents and stays fixed during the ratio sweep. Elsewhere a superscript star marks an equilibrium or a critical parameter value. An overbar denotes a mean ($\bar{v}$, $\overline{\mathcal{A}}$), a distribution center ($\bar{\eta}$) or complex conjugation ($\overline{h_v}$). Subscripts E and I identify excitatory and inhibitory populations, distinct from field and current variables.

**Table A1:** Notation and units. “Normalized” means dimensionless in the stated model scaling; output units depend on the named observable. Equation numbers prefixed by S identify supplementary definitions; B-prefixed numbers identify article-appendix equations, and unprefixed numbers identify main-text equations. Lettered locations identify article appendices.

| Symbol | Meaning | Units | Defined in |
| --- | --- | --- | --- |
| **Field and access** | | | |
| $E(t), E_0, \mathbf{E}_j$ | Applied field, its amplitude, and vector field of tone $j = 1, 2$ | V/m | Eq. (3) |
| $s(t), \varepsilon_j, \varepsilon$ | Local polarization; tone amplitudes; common amplitude ($\varepsilon_{\mathrm{TI}}$ and $\varepsilon_{\mathrm{tACS}}$ label the waveform) | mV | Eqs. (1), (4) |
| $\varepsilon_{\mathrm{D}}, \varepsilon_{\mathrm{A}}, \varepsilon_{\mathrm{eq}}$ | Direct DC polarization, signed AC amplitude, and equivalent direct polarization matching a TI source | mV | §1.2.5 |
| $I_j^{\mathrm{pair}}, \mathcal{P}_j$ | Peak electrode-pair current; signed local polarization per unit current | mA; mV/mA | §1.2.3 |
| $\mathbf{F}_j, \sigma_{\mathrm{cond}}$ | FEM field per pair current; tissue conductivity | (V/m)/mA; S/m | §2.3 |
| $\mathcal{A}(t), \overline{\mathcal{A}}$ | Nonnegative polarization envelope and its beat-period mean | mV | Eq. (7); Table 1 |
| $f_1, f_2, f_c$ | Tone frequencies and their center | Hz | Eq. (1) |
| $\omega_j, \omega_c$ | Angular frequencies $2\pi f_j, 2\pi f_c$ | rad/s | Eqs. (1), (4) |
| $\Delta f, \Omega$ | Beat frequency $f_2 - f_1$; $\Omega = 2\pi\Delta f$ | Hz; rad/s | Eq. (1) |
| $m$ | AM-surrogate modulation depth | dimensionless | Eq. (14) |
| $\Lambda[E], \lambda_0, \lambda_f$ | Field-induced polarization; static and frequency-dependent coupling | mV; mV/(V/m) | Eqs. (B1), (4) |
| $\boldsymbol{\lambda}_0^k, \boldsymbol{\lambda}_f^k$ | Coupling vectors for compartment $k$ | mV/(V/m) | Eq. (4) |
| $H, H_k, H_m$ | Dominant-compartment access transfer, indexed transfer, and point-membrane transfer | dimensionless | Fig. 2; §1.2.2, §1.2.7 |
| $\tau_m, \tau$ | Membrane time; access-filter time in kHz controls | ms | Eqs. (12), (11) |
| $f_{\mathrm{char}}$ | Characteristic frequency $1/(2\pi\tau)$ | Hz | Table S1 |
| $\ell(\omega), \ell_0$ | Frequency-dependent and static cable space constants | $\mu$m | §S1.1, Eq. (S1) |
| $\mathbf{V}, \mathsf{C}_m, \mathsf{G}_m$ | Compartment voltages, capacitance and conductance matrices | V; F; S | §S1.1 |
| $\mathbf{I}^0, \mathbf{p}_E$ | Endogenous currents; field-to-current vector | A; A/(V/m) | §S1.1 |

*Continued on next page*

*Table A1 continued*

| Symbol | Meaning | Units | Defined in |
|---|---|---|---|
| $\mathbf{x}, \phi_j, \mathbf{n}$ | Position, field potential, unit cell orientation | m; V; unit vector | §1.2.3, §1.2.4 |
| $\mathcal{I}$ | Nonnegative mean-square local polarization before detector gain | $\mathrm{mV}^2$ | §1.2.4 |
| **Detection** | | | |
| $\sigma, \sigma', \sigma''$ | JR/LaNMM rate curve, slope and curvature | $\mathrm{s}^{-1}$; $\mathrm{s}^{-1}\mathrm{mV}^{-1}$; $\mathrm{s}^{-1}\mathrm{mV}^{-2}$ | Eq. (2) |
| $e_0, v_0, \rho$ | Half the rate ceiling, inflection voltage, inverse voltage scale | $\mathrm{s}^{-1}$; mV; $\mathrm{mV}^{-1}$ | Eq. (2) |
| PEIX | Signed sigmoid saturation index | dimensionless | Eq. (B5) |
| $Y_\Omega, Y_{\mathrm{DC}}$ | Complex beat amplitude and signed DC source before recurrence | detector-output units | Eqs. (6), (5) |
| $a_j^k, b_j^k, B_{kl}$ | Compartment polarization, polarization per current, bilinear mixing coefficient | mV; mV/mA; output/$\mathrm{mV}^2$ | §S1.1 |
| $\chi^{(2)}$ | Dynamic coefficient mapping a polarization product to a rate beat | $\mathrm{s}^{-1}\mathrm{mV}^{-2}$ | Eq. (S2) |
| $g, T, Y_{\mathrm{LF}}$ | Memoryless response, envelope transduction, carrier-averaged output | specified output units | Eq. (S6), §S2.5 |
| $c_1, c_2, c_4$ | Linear, quadratic and quartic envelope coefficients | output per $\mathrm{mV}^n$, $n = 1, 2, 4$ | §S2.4–S2.5 |
| $\mathcal{H}_{\mathrm{det}}, \mathcal{H}_{\mathrm{meas}}$ | Second/fundamental harmonic magnitude ratios before and after the network | dimensionless | §S2.4, Eq. (S7) |
| $\mathcal{M}[y]$ | Peak-to-peak excursion of the quantity $y$ | units of $y$ | Eq. (8) |
| $F(Q), F', F''$ | MPR steady-rate curve and drive derivatives | normalized | Eq. (13) |
| $Q, q$ | Mean total drive $\bar{\eta} + I$; single-cell drive $\eta + I$ | normalized | Eq. (13); App. B.3 |
| $I_{\mathrm{ac}}$ | Single-tone current amplitude | normalized | §1.2.8 |
| $\kappa_{\mathrm{DC}}, \kappa_V$ | Mean-rate mixing per squared current or squared voltage excursion | normalized | Eqs. (B7), (S3) |
| $d, \nu, \omega_z$ | MPR relaxation, ringing and zero-crossing angular frequencies | membrane-time units | App. B.3 |
| $\mathcal{J}, \mathbf{h}, H_v$ | Reduced MPR Jacobian, unit-current response and voltage transfer | normalized | §1.2.8; App. B.3 |
| $\mathbf{b}_2, \mathsf{I}_2$ | Quadratic DC source per $I_{\mathrm{ac}}^2$; identity matrix | normalized | App. B.3 |
| $\mathcal{R}_{\mathrm{det}}, \mathcal{R}_{\mathrm{lin}}$ | TI/direct-drive source ratio; linear TI/tACS output ratio | dimensionless | §S5; §3.4 |
| $\delta, \zeta$ | Threshold offset; sigmoid rate divided by $2e_0$ | mV; dimensionless | §S2.4; §S5 |
| $U, \xi, \beta, k_{\mathrm{ell}}^2$ | Reduced amplitude $\rho\varepsilon$, offset $\rho(v^* - v_0)$, threshold ratio, elliptic parameter | dimensionless | §S5 |
| $L, \psi, \mathsf{K}, \mathsf{E}$ | Unit logistic, normalized waveform, complete elliptic integrals | dimensionless | §S5 |
| **Network** | | | |
| $r_X, v_X$ | Firing rate and mean voltage of population $X$ | $\mathrm{s}^{-1}$ or $\mathrm{ms}^{-1}$; mV in JR/LaNMM, normalized in QIF | §1.2.1 |

*Continued on next page*

*Table A1 continued*

| Symbol | Meaning | Units | Defined in |
| --- | --- | --- | --- |
| $t, r, f$ (MPR derivation) | Time, population rate and single-cell rate in the stated membrane-time convention | normalized locally | App. B.3 |
| $u, u_E, u_I$ (NMM2) | Postsynaptic potentials divided by the pathway's steady voltage gain ($A\tau_s$ for the JR excitatory synapse) | same units as firing rate | Eqs. (B6), (16) |
| $u, u_{X \leftarrow Y}, \hat{L}$ (NMM1) | Postsynaptic potential and inverse synaptic operator | mV; operator maps mV to $\mathrm{s}^{-1}$ | Eq. (B1) |
| $A, B, a, b$ | JR excitatory/inhibitory PSP gains and inverse synaptic times | mV; $\mathrm{s}^{-1}$ | §1.2.1; App. B |
| $h_e, h_i$ | JR excitatory and inhibitory synaptic impulse responses | mV | Fig. 2 |
| $C, C_{1 \ldots 4}, C_{X \leftarrow Y}$ | JR connectivity scale and pathway weights | dimensionless | §1.2.1; App. B |
| $y_0, y_1, y_2, v$ | JR PSPs; voltage readout $v = y_1 - y_2$ | mV | App. B |
| $p, p_H, C^*$ | JR external rate and its upper Hopf value; critical connectivity | $\mathrm{s}^{-1}$; dimensionless for $C^*$ | §2.4, §3.4 |
| $\eta_j, \bar{\eta}, \Delta$ | QIF excitabilities, Lorentzian center and half-width | normalized | Eq. (12) |
| $I, I_E, I_j, A_f, \lambda_I$ | QIF input, E-population input, tone amplitudes, forcing amplitude and field coupling | normalized; $\lambda_I$ in $(\mathrm{V/m})^{-1}$ | Eqs. (12), (16) |
| $\mathcal{U}_j$ | Total synaptic and field drive to QIF neuron $j$ | normalized | Fig. 2 |
| $J, J^*, w_{XY}$ | QIF coupling, critical coupling and relative pathway weights | dimensionless | Eq. (16) |
| $\tau_E, \tau_I, \tau_a, \tau_g, \tau_s$ | E/I membrane and excitatory/inhibitory/generic synaptic times | ms | Eqs. (B6), (16) |
| $\hat{K}_a, \hat{K}_g, H_s$ | QIF synaptic rate filters; JR rate-to-voltage transfer | dimensionless; mV s for $H_s$ | §2.5, §1.2.6 |
| $\mu_{\pm}, \gamma, \omega_0, f_0$ | Modal eigenvalues, damping, angular and ordinary modal frequency | $\mathrm{s}^{-1}$ ($\mathrm{ms}^{-1}$ where stated); Hz for $f_0$ | Eq. (9) |
| $\tau_{\mathrm{rel}}, \tau_{\mathrm{rev}}, \mathcal{Q}$ | Population relaxation time, $1/\gamma$, and mode quality factor | time; dimensionless for $\mathcal{Q}$ | §1.2.1, §1.2.6, §4 |
| $D, G, R_{\Omega}$ | Beat-source coefficient, recurrent transfer, complex observed beat response | input/output-dependent | Eq. (10) |
| $\theta_j$ | QIF phase with $V_j = \tan(\theta_j/2)$ | rad | §S4.8 |
| $V_j, V_{\mathrm{peak}}, N$ | Single-QIF voltage, spike cutoff and neurons per population | normalized; count | §2.6 |
| $\delta\eta_E, \delta\eta_E^*$ | Rectified E-drive shift and its Hopf threshold | normalized | §2.6, §3.6 |
| $P_1, P_2, r_P, \varphi_X$ | Deep/superficial pyramidal populations; JR and LaNMM pyramidal rates | labels; $\mathrm{s}^{-1}$ for rates | §3.4; §S6.1 |
| $z, \alpha, \mathcal{F}, \varepsilon_{\mathrm{SL}}$ | Stuart–Landau mode, growth rate, forcing and forcing amplitude | normalized mode; $\mathrm{s}^{-1}$ for the others | §S2.7 |

*Continued on next page*

*Table A1 continued*

| Symbol | Meaning | Units | Defined in |
|---|---|---|---|
| **Measurement** | | | |
| $L_{\cos}, L_{\sin}, A_\Omega$ | Signed lock-in quadratures and nonnegative amplitude | measured voltage or rate units | Eq. (15) |
| $A_{\mathrm{open}}$ | Magnitude of the open-loop rate beat | $\mathrm{s}^{-1}$ | §3.4 |
| $w_k, t_k, v_k, \bar{v}$ | Hann weights, sample times, voltage samples and weighted mean | 1; s; mV; mV | Eq. (15) |
| $A_{\mathrm{test}}, \theta_0$ | Amplitude and phase of the lock-in test tone | readout units; rad | §2.2 |
| $\Delta t, N_{\mathrm{grid}}$ | Integration step and number of parameter combinations | s or ms; count | §2.4 |
| $A_\Omega/\langle r_E \rangle$ | Beat-locked population modulation depth | dimensionless | §2.6 |
| PPC | Pairwise phase consistency of single-neuron spike phases | dimensionless | §2.6 |
| $f_{\mathrm{out}}, S(f_c)$ | Dominant output frequency; LaNMM mean off-alpha lock-in | Hz; mV | §S7; §S6.1 |

### S1 Carrier access

These calculations support the distinction between applied field and local polarization in §1.2.7 and its kHz demonstrations.

#### S1.1 Compartment access and the passive-cable estimate

The passive compartment equation $\mathsf{C}_m \dot{\mathbf{V}} + \mathsf{G}_m \mathbf{V} = \mathbf{I}^0 - \mathbf{p}_E E$ [1] gives the voltage perturbation $\delta \mathbf{V}(\omega) = -(\mathsf{G}_m + i\omega \mathsf{C}_m)^{-1} \mathbf{p}_E E(\omega)$. In SI units, $\mathbf{V}$ contains the compartment membrane potentials (V), $\mathsf{C}_m$ and $\mathsf{G}_m$ are the capacitance (F) and conductance (S) matrices, $\mathbf{I}^0$ is the endogenous current (A), and $\mathbf{p}_E$ is the field-to-current coupling (A per V/m).

Geometry can also alter the relevant response mode. For a passive cable, the magnitude of the frequency-dependent space constant is

$$\ell(\omega) = \ell_0 (1 + \omega^2 \tau_m^2)^{-1/4}, \tag{S1}$$

where $\ell_0$ is its static value. At 1 kHz and $\tau_m = 16$ ms, this length is about one tenth of its static value, so compartments that are strongly coupled at low frequency can respond differently to the carrier. A somatic charging time alone therefore does not determine every extracellular-field response mode. For a sufficiently long passive cable with a sealed end in a uniform axial field, the end polarization is proportional to this space constant. Each carrier then acquires the factor $(1+\omega^2 \tau_m^2)^{-1/4}$, so the quadratic beat is attenuated by $(1+\omega_c^2 \tau_m^2)^{-1/2}$, about $10^{-2}$ at 1 kHz and $10^{-3}$ at 10 kHz for 16 ms. These differ from the point-membrane estimates; soma loading and finite cable length further change the transfer. Thus cable geometry can improve carrier access without changing the somatic membrane time.

The current-product scaling of main-text §1.2.3 also holds when a detector combines input from several compartments. Let $a_j^k$ be the complex polarization of carrier $j$ in compartment $k$. A weak dynamic detector has a bilinear beat source $Y_\Omega = \sum_{kl} B_{kl}(\omega_2, -\omega_1) a_2^k \overline{a_1^l}$, where $B_{kl}$ are fixed response coefficients and the overbar means complex conjugation. A single scalar input is a rank-one specialization. Linear access gives $a_j^k = I_j^{\mathrm{pair}} b_j^k$, with $b_j^k$ the polarization per unit current, so the common factor $I_1^{\mathrm{pair}} I_2^{\mathrm{pair}}$ and its fixed spatial pattern survive without a universal projection vector.

#### S1.2 Measured responses and candidate access sites

Somatic passive time constants are commonly 10–30 ms; reported human pyramidal values include approximately 12 ms [2] and $16.5 \pm 3.7$ ms [3]. For the illustrative $\tau_m = 16$ ms used here, the power factor $|H_m|^2$ is about $10^{-4}$ at 1 kHz, $2.5 \times 10^{-5}$ at 2 kHz, and $10^{-6}$ at 10 kHz. A static nonlinearity placed after this point-membrane response therefore receives strongly attenuated carriers.

Cohen et al.'s periaxonal circuit provides a reason to distinguish axonal from somatic access [4]. A conducting submyelin space, about 12 nm wide and partly sealed at the paranodes, separates the voltage across myelin from that across the axonal membrane. Their minimum fitted axonal decay was approximately 1 ms. This is a response to injected current in a distributed cable, rather than a measured transfer from a TI field. The AIS is another candidate site, with a high sodium-channel density [5]; this property supports nonlinear sensitivity but does not fix its charging time.

| Response | Time scale | Evidence and role |
| --- | --- | --- |
| Somatic point-membrane model | $\tau_m = 16$ ms; $f_{\text{char}} \approx 10$ Hz | Illustrative current-driven filter, informed by somatic measurements near 12 and 16.5 ms [2, 3]. |
| Myelinated axon | minimum fitted decay $\approx 1$ ms | Injected-current responses in Cohen et al.'s periaxonal circuit [4]; evidence for distinct axonal voltage dynamics. |
| Fast axonal access | assumed $\tau_m = 0.2$ ms; $f_{\text{char}} \approx 800$ Hz | Reduced-model sensitivity case for a fast compartment, such as an AIS or node; TI coupling and charging time require calibration. |
| Prior TI network model | $\tau_m = 1$ and 0.4 ms | Short effective membrane times governing kHz sensitivity in a gamma network [6]; model parameters, not measured axonal TI decays. |
| Field-induced charging | $\approx 0.7\ \mu$s | Measured with strong microsecond field pulses in isolated neurons [7]; a different stimulation regime. |
| Cellular detector | channel- and state-dependent | Luff et al.'s TTX-sensitive mixing persists near 5 kHz [8]; this measures detection, not a passive time constant. |
| JR excitatory synapse | $\tau_s = 1/a = 10$ ms; $f_{\text{char}} \approx 16$ Hz | Model filter acting on the generated rate, downstream of detection. |

**Table S1: Access, detection, and downstream filtering involve different response times.** Measured decays, pulse-charging times, and assumed model parameters are identified separately. The characteristic frequency $f_{\text{char}} = 1/(2\pi\tau)$ is given only for the specified filters; an axonal decay is not automatically a TI cutoff. AIS, axon initial segment; TTX, tetrodotoxin.

Table S1 distinguishes experimentally measured responses, assumed access, and downstream synaptic filtering. A measured axonal decay time alone specifies neither the field coupling nor a cutoff frequency for TI.

Any additional filtering associated with ion-channel gating must account for kinetics not already included in the detector and should be justified by a biophysical model or experimental measurements. The QIF model does not explicitly incorporate sodium-channel kinetics, and neither this model nor a static sigmoidal transfer function predicts a universal cutoff frequency of 1 kHz.

##### S1.3 Access assumptions in related models

Short access times motivate the model but remain preparation-dependent. The 1 and 0.4 ms cases of [6] precede our effective-time hypothesis. Luff et al.'s pulse-width-modulated TI model uses 1 ms within a 1–100 ms passive-time sweep [9]. The 0.7 $\mu$s charging measured by Semenov et al. under strong microsecond field pulses [7] concerns a different response mode from intracellular current charging or periaxonal conduction. A 10–100-fold reduction in QIF membrane time is therefore a sensitivity hypothesis, whose population consequence follows from the slow-synapse limit.

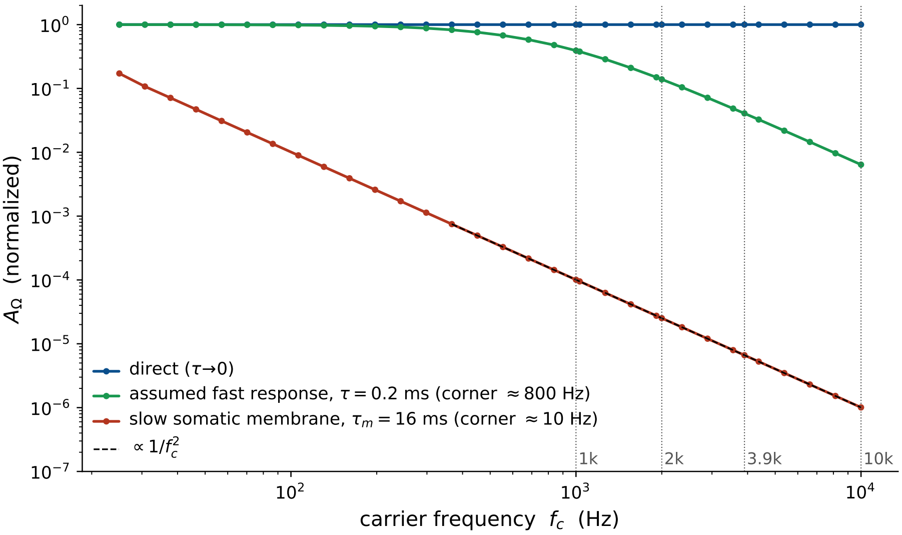

**Figure S5: Carrier attenuation depends on the assumed access time (Jansen–Rit, open loop).** Open-loop beat amplitude relative to direct coupling. Each of the three Fourier components of the AM surrogate ($m = 1$, $\varepsilon = 0.5$ mV, $\Delta f = 11.1$ Hz) is multiplied by its complex membrane transfer before evaluating the sigmoid at the equilibrium for $p = 345\ \mathrm{s}^{-1}$. Vertical lines mark the indicated carrier frequencies. With direct coupling ($\tau \to 0$) the response is flat—carrier-independent. A slow somatic membrane ($\tau_m \approx 16$ ms) rolls off as $1/f_c^2$ (dashed guide); the assumed fast response ($\tau = 0.2$ ms) retains about 0.14 of the direct response at 2 kHz and 0.04 at 3.9 kHz. These are sensitivity cases, not measurements of anatomical compartments.

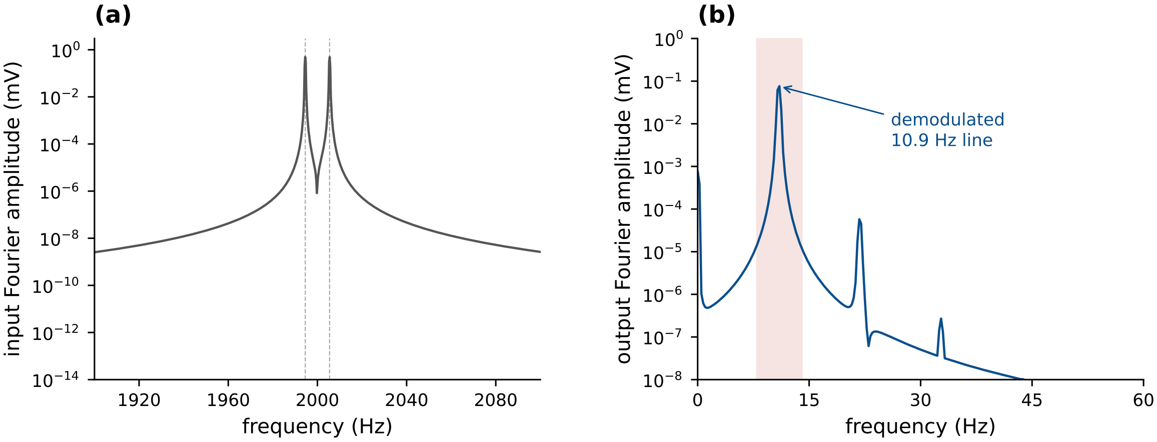

**Figure S6: Two-tone TI at a kHz carrier (Jansen–Rit, assumed fast access).** Two equal tones at $f_1 = 1994.543$ and $f_2 = 2005.457$ Hz, beating at 10.914 Hz, pass through the assumed low-pass ($\tau = 0.2$ ms) into the recurrent column. *(a)* Dashed lines mark $f_1$ and $f_2$. The input spectrum reaches only $2.2 \times 10^{-13}$ mV in the 8–14 Hz band. *(b)* The output carries a demodulated line at the beat, 10.9 Hz (shaded band).

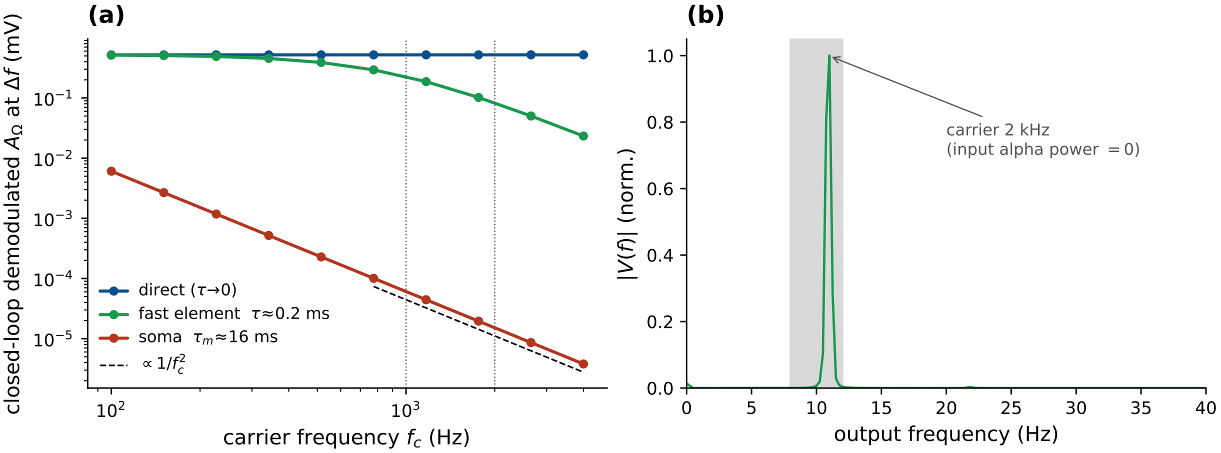

**Figure S9: Demodulation at a kHz carrier (Jansen–Rit, closed loop).** The applied field passes through an explicit membrane filter before the sigmoid. *(a)* Closed-loop demodulated $A_\Omega$ at $\Delta f = f_0$ vs. carrier $f_c$ for three access models: direct ($\tau \to 0$, carrier-independent), fast ($\tau = 0.2$ ms), and somatic ($\tau_m = 16$ ms; $1/f_c^2$ roll-off). The fast time is assumed rather than assigned to a measured compartment. *(b)* Output spectrum for a 2 kHz carrier delivered through the fast element: an alpha line at $f_0$, synthesized by the column although the input carries no alpha power.

### S2 Detection and harmonic signatures

These calculations support the detection theory of §1.2.2 and §1.2.8 and the harmonic tests of §2.2 and §4.6.

#### S2.1 Dynamic detection coefficient

To extend the static analysis of main-text §1.2.2 to a cellular detector with intrinsic dynamics, we introduce a second-order response coefficient $\chi^{(2)}$, defined with the synaptic input held fixed. The complex amplitude of the beat-frequency component generated by the detector is then given by

$$Y_\Omega \simeq \chi^{(2)}(\omega_2, -\omega_1)\, \varepsilon_2 \varepsilon_1, \qquad r_\Omega(t) = \mathrm{Re}\left[Y_\Omega e^{i\Omega t}\right]. \tag{S2}$$

The firing-rate component $r_\Omega$ is generated before recurrent amplification, and the coefficient $\chi^{(2)}$ therefore has units of $\mathrm{s}^{-1}\mathrm{mV}^{-2}$. For this detector, $D$ in main-text Eq. (10) equals $\chi^{(2)}(\omega_2, -\omega_1)$. With the cosine-amplitude convention adopted here, this coefficient reduces to $\sigma''(v^*)/2$ in the static limit. In a dynamic detector, $\chi^{(2)}$ can be complex and frequency-dependent, reflecting the history, operating state, and response times of the cell.

#### S2.2 Fixed-voltage mixing and carrier exponents

Time and frequency use the membrane-time units defined in article Appendix B.3; $r^*, d, \nu$ have the same definitions. Membrane access is already included in this calculation. The linear voltage response is $H_v(\omega) = (i\omega + d)/[(i\omega + d)^2 + \nu^2]$. Dividing by its squared magnitude gives the mixing coefficient at fixed voltage excursion,

$$\kappa_V(Q, \omega) = \frac{\kappa_{\mathrm{DC}}(Q, \omega)}{|H_v(\omega)|^2} = \frac{F'(Q)}{2}\, \frac{\omega^2 + 3d^2 - \nu^2}{\omega^2 + d^2}. \tag{S3}$$

This coefficient tends to $F'/2$ at high frequency. The $1/\omega^2$ suppression at fixed current comes from $|H_v|^2$, the membrane filtering already represented by main-text Eq. (4); it is not an additional detector filter. A static curve placed after the same membrane has the same leading carrier roll-off, although its mixing coefficient and sign can differ. The steady-state curvature is $F'' = 4r^*(3d^2 - \nu^2)/(d^2 + \nu^2)^3$, so the inflection occurs at $\nu^2 = 3d^2$.

At fixed beat frequency, the $v^2$ term in main-text Eq. (12) contributes to the beat at order $\omega^{-2}$. The first-order rate and voltage responses are of orders $\omega^{-2}$ and $\omega^{-1}$, respectively. Their two difference-frequency products in $2rv$ cancel at order $\omega^{-3}$, since their summed numerator is proportional to $2d + i(\omega_2 - \omega_1)$. Thus both $rv$ and $r^2$ contribute to the beat at order $\omega^{-4}$. Table S2 compares the carrier and beat routes to the firing rate for a static curve and a dynamic population with the same membrane access.

The first row gives the shared membrane factor $1/\omega$. The second converts voltage to rate: a static curve adds its slope, whereas the dynamic rate equation integrates the carrier once more. Combining these stages gives the third-row carrier responses, $\omega^{-1}$ and $\omega^{-2}$, respectively.

The beat in the last row is formed before that additional rate integration: static curvature and dynamic $v^2$ each mix the attenuated voltage, retaining $(\omega_1\omega_2)^{-1}$. Equal exponents do not imply equal amplitudes; mixing and the susceptibility at fixed $\Omega$ determine the prefactors. For the uncoupled carrier-averaged response, $\kappa_V$ in Eq. (S3) tends to $F'/2$, but is not the full finite-$\Omega$ network prefactor. Thus the dynamic rate attenuates the carrier twice while forming the beat between those stages.

| stage | static curve, same membrane | dynamic population |
| --- | --- | --- |
| point-membrane current → voltage | $\omega^{-1}$ | $\omega^{-1}$ |
| voltage → rate, carrier | 1 | $\omega^{-1}$ |
| current → rate, carrier | $\omega^{-1}$ | $\omega^{-2}$ |
| two tones → beat in the rate | $(\omega_1\omega_2)^{-1}$ | $(\omega_1\omega_2)^{-1}\times$ const. |

**Table S2:** Fast-carrier scaling with matched point-membrane access, at fixed beat frequency and a nonzero leading mixing coefficient. The dynamic population integrates the carrier once more between voltage and rate; the beat is formed before that step. Prefactors depend on the operating point and beat-frequency susceptibility.

##### S2.3 Field coupling and steady-state recurrent gain

These relations use the MPR population of main-text Eq. (12) and its stationary rate curve $F(Q)$, main-text Eq. (13). For a single population with recurrent connections, the input is given by $I = I_b + \tau_m J u + \lambda_I E$, where $I_b$ is the normalized background input, $J$ is the dimensionless recurrent coupling strength, and $u$ is the gain-normalized synaptic potential (main-text Eq. (B6)). For a fixed orientation of the electric field, the coupling coefficient is given by $\lambda_I = \kappa_E/I_s$, where $\kappa_E$ relates the electric field to an equivalent injected current and $I_s$ is the current normalization factor. If the coupling is instead given as a cellular voltage-polarization coefficient, the corresponding current requires an impedance conversion. At equilibrium, the normalized synaptic potential satisfies $u^* = r^*$. To first order, a perturbation of the electric field modifies the total input through both direct stimulation and recurrent synaptic interactions,

$$\delta r = \frac{F'(Q^*)}{\tau_m}\Big(\lambda_I \delta E + \tau_m J \delta r\Big), \tag{S4}$$

so

$$\frac{\partial r^*}{\partial E} = \frac{\lambda_I F'(Q^*)}{\tau_m[1 - JF'(Q^*)]}. \tag{S5}$$

This steady-state derivative does not require any separation of timescales. At the same equilibrium input $Q^*$, keeping the synaptic variable $u$ fixed gives a direct response of $\lambda_I F'(Q^*)/\tau_m$. At stable equilibria satisfying $JF'(Q^*) < 1$, positive recurrent feedback amplifies this response by a factor $1/[1 - JF'(Q^*)]$, whereas negative feedback attenuates it. The intrinsic firing-rate function $F$ depends on the total input to the population, including both external and recurrent contributions. A firing-rate function fitted as a function of the external input after the network has reached equilibrium already incorporates the effect of recurrent feedback. Explicitly introducing the same recurrent connections into such a model would therefore account for this feedback twice. JR-like models can reproduce the same steady-state gain provided that the input conversion, the local slope of the firing-rate function, and the recurrent coupling are appropriately matched [1, 10]. However, the connectivity between different neuronal populations does not necessarily account for recurrent connections within each population.

##### S2.4 Harmonic signatures of detector laws

For a narrowband input $s(t) = \mathcal{A}(t)\cos\omega_c t$, whose envelope varies slowly compared with the carrier oscillations, the low-frequency output of a static nonlinear transfer function $g$

can be obtained by averaging over one carrier cycle,

$$Y_{\mathrm{LF}}(\mathcal{A}) = (2\pi)^{-1} \int_0^{2\pi} g(v^* + \mathcal{A}\cos\theta)\,\mathrm{d}\theta,$$

where $\theta$ denotes the carrier phase. For a smooth transfer function $g$, the odd-order terms in the Taylor expansion vanish upon averaging, yielding

$$Y_{\mathrm{LF}}(\mathcal{A}) = g(v^*) + \tfrac{1}{4} g''(v^*)\mathcal{A}^2 + \tfrac{1}{64} g^{(4)}(v^*)\mathcal{A}^4 + \cdots \tag{S6}$$

Thus, for sufficiently small polarization amplitudes and nonzero curvature, the leading stimulation-induced contribution to the detector's low-frequency output is proportional to the square of the envelope. In contrast, an ideal binary threshold detector produces a normalized output given by the fraction of the carrier cycle during which the input exceeds the threshold, $\pi^{-1}\arccos(\delta/\mathcal{A})$ for $\mathcal{A} > \delta$, and zero otherwise, where $\delta > 0$ is the difference between the threshold and the unstimulated operating point $v^*$. Other rectifier laws are compared in §S2.5.

For two carriers with equal polarization amplitudes $\varepsilon$, an ideal envelope follower produces an output that scales linearly with $\varepsilon$, with an amplitude ratio of $1/5$ between the second harmonic and the fundamental. In contrast, purely quadratic detection generates only a DC component and an oscillatory component at the beat frequency. The inclusion of the fourth-order term introduces a second harmonic, with an amplitude ratio $|Y_{2\Omega}|/|Y_{\Omega}| \approx |c_4/c_2|\varepsilon^2$, where $c_2 = g''(v^*)/4$ and $c_4 = g^{(4)}(v^*)/64$, provided that the nonzero quadratic term dominates. A threshold detector produces no output for $2\varepsilon \leq \delta$, while above this threshold the harmonic amplitude ratio depends on the polarization amplitude. The complete harmonic expansions and the inversion for a mixed envelope-plus-quadratic detector are presented in §S2.5.

When the recurrent network operates in the linear regime, its frequency-dependent gain $G$ modifies the harmonic amplitude ratio generated by the detector, $\mathcal{H}_{\mathrm{det}}$. The measured ratio is then given by

$$\mathcal{H}_{\mathrm{meas}} = \mathcal{H}_{\mathrm{det}} |G(2\Omega)/G(\Omega)|.$$

When the beat frequency is close to the network resonance, the fundamental may be preferentially amplified relative to the second harmonic, making the response of an envelope follower resemble that of a quadratic detector. Distinguishing between detector laws therefore requires systematic variations of the stimulation amplitude and accounting for the frequency-dependent network gain. Moreover, a threshold detector can reproduce the harmonic ratio of another detector law at a particular stimulation amplitude, so this ratio alone is insufficient to identify the detector law.

##### S2.5 Harmonic ladder and mixed detectors

Full- and half-wave rectifiers yield $2\mathcal{A}/\pi$ and $\mathcal{A}/\pi$, respectively; a diode-and-capacitor detector follows the peak. Channel rectification, threshold crossing, and release events are possible biological implementations.

Envelope following and square-law detection are distinguishable at a single site. For equal polarization amplitudes, $\varepsilon_1 = \varepsilon_2 = \varepsilon > 0$, $\mathcal{A}(t) = 2\varepsilon|\cos(\Omega t/2)|$. The Fourier series

$$|\cos\theta| = \frac{2}{\pi} + \frac{4}{\pi} \sum_{n \geq 1} \frac{(-1)^{n+1}}{4n^2 - 1} \cos(2n\theta)$$

gives nonnegative harmonic amplitudes $A_{n\Omega}$ with $A_{2\Omega}/A_{\Omega} = 1/5$, $A_{3\Omega}/A_{\Omega} = 3/35$ and $A_{4\Omega}/A_{\Omega} = 1/21$. The square-law output $\frac{1}{2}\mathcal{A}^2 = \varepsilon^2(1 + \cos \Omega t)$ contains only DC and $\Omega$. For the mixed family $T(\mathcal{A}) = c_1\mathcal{A} + c_2\mathcal{A}^2$, with $c_1 \neq 0$ and a nonzero fundamental, the pre-network ratio is

$$\mathcal{H}_{\text{det}} \equiv \left|\frac{Y_{2\Omega}}{Y_{\Omega}}\right| = \frac{1/5}{\left|1 + \frac{3\pi}{4}\, c_2\varepsilon/c_1\right|}, \tag{S7}$$

so measuring $\mathcal{H}_{\text{det}}$ constrains $c_2\varepsilon/c_1$ within this family.[1]

#### S2.6 AM-surrogate and genuine two-tone comparisons

These checks support the waveform choices in §2.1. Agreement at the leading beat does not imply equal DC sources or driven operating states.

**Table S3:** Waveform comparisons at the stated operating points. JR response ratios use the same voltage readout; timing ratios use the same pyramidal firing rate.

| Comparison | Conditions | Result |
| --- | --- | --- |
| JR open-loop beat | $v^* = 8$ mV | Two-tone/AM: 1.0000 at 0.02 mV; 0.988 at 1 mV. |
| JR modulation/mean shift | Pinned sweep: far from Hopf, $\gamma = 1$ $s^{-1}$, nearest point | Two tones: 14.5, 58, 44; AM: 19, 66, 45. AM has 3/4 of the two-tone direct DC source. |
| JR TI/tACS output | Far from Hopf, $\gamma = 1.07$ and 0.12 $s^{-1}$ | AM: 0.14, 0.24, 0.47; two tones: 0.14, 0.24, 0.46. Difference at most 2.2% across the grid. |
| JR matched source magnitudes | Three couplings, settings in §S4.1 | TI/tACS: 0.99, 0.94, 0.92 for AM; 0.99, 0.93, 0.90 for two tones. |
| PING peak beat amplitude | $\bar{\eta} = -2, 0, 0.7$ and 0.9 | AM and two-tone peaks differ by less than 0.07% at the first three settings. At 0.9 the two-tone peak is 4.2% lower. |

#### S2.7 The cubic Hopf normal form lacks a quadratic mixer

The Stuart–Landau equation [11]

$$\dot{z} = (\alpha + i\omega_0)z - |z|^2 z + \mathcal{F}, \qquad \gamma = -\alpha > 0, \tag{S8}$$

uses seconds for time and a normalized complex mode $z$, with the cubic coefficient set to 1 $s^{-1}$. Its linear growth rate is $\alpha = -\gamma$; $\gamma$ has units $s^{-1}$. The mode has damping $\gamma$ and natural angular frequency $\omega_0$, driven by the applied input $\mathcal{F}$ (normalized mode units per second). For a weak input $\mathcal{F} = \varepsilon_{\text{SL}}\psi_{\text{SL}}(t)$ with dimensionless waveform $\psi_{\text{SL}}$ on the stable side, the perturbative response has the form $z = \varepsilon_{\text{SL}}z_1 + \varepsilon_{\text{SL}}^3 z_3 + \cdots$. There is no second-order source: the first-order response contains only the applied frequencies, and the cubic first contributes at order $\varepsilon_{\text{SL}}^3$. Thus the normal form has a resonant linear susceptibility but lacks the quadratic difference-frequency generation of main-text Eq. (6). This statement concerns the weak-input expansion; it is not an exclusion of every higher-order intermodulation or strong-drive response.

[1] The inverse has two branches unless the sign of the fundamental relative to the linear term is known; for $c_2/c_1 \geq 0$ it is unique.

In the numerical control ($\alpha = -0.5\ \mathrm{s}^{-1}$, $f_0 = 10$ Hz, $f_c = 100$ Hz, $\varepsilon_{\mathrm{SL}} = 0.5\ \mathrm{s}^{-1}$), a square-law detector gives a beat-frequency lock-in amplitude of 0.25 over a 40 s rectangular window after 20 s of settling. For $\operatorname{Re} z$, the residual falls from $2.3 \times 10^{-8}$ to $1.5 \times 10^{-10}$ when settling increases from 20 to 30 s. Driving the same mode directly in band recovers the forced $1/\gamma$ growth. The control separates resonant amplification from the nonlinear source required to drive it at the beat.

### S3 Spatial maps

These definitions and checks support the geometric maps in §3.7 and the interpretation of mean-square polarization in §1.2.4.

#### S3.1 Envelope-mean subharmonicity

The envelope mean is

$$\overline{\mathcal{A}}(\mathbf{x}) = \frac{1}{2\pi} \int_0^{2\pi} \sqrt{\varepsilon_1(\mathbf{x})^2 + \varepsilon_2(\mathbf{x})^2 + 2\varepsilon_1(\mathbf{x})\varepsilon_2(\mathbf{x}) \cos\vartheta}\, \mathrm{d}\vartheta,$$

where $\vartheta$ is beat phase.

For fixed scalar coupling in homogeneous, isotropic, source-free tissue, the envelope mean is subharmonic. At each beat phase $\vartheta$, $\mathcal{A}$ is the Euclidean norm of $(\varepsilon_1 + \varepsilon_2 \cos\vartheta,\, \varepsilon_2 \sin\vartheta)$, a vector of harmonic functions. A norm is convex, so this envelope is subharmonic; averaging over $\vartheta$ preserves that property. Thus both idealized mean maps lack a strict interior maximum under these conditions (Fig. S13b).

**Interior maxima of the excursion and the beat amplitude.** The product of the polarizations obeys $\nabla^2(\varepsilon_1\varepsilon_2) = 2\nabla\varepsilon_1 \cdot \nabla\varepsilon_2$, whose sign is unrestricted, and an excursion, a temporal maximum minus a temporal minimum, need not be subharmonic. A local example shows that both can have a strict three-dimensional interior maximum under the conditions above. In dimensionless coordinates $\mathbf{x} = (x, y, z)$, take $0 < c < 1/2$, $q = x^2 - \frac{1}{2}(y^2 + z^2)$, and the harmonic potentials

$$\phi_{1,2} = -x \mp \tfrac{1}{2}(x^2 - y^2) - c\left[\tfrac{1}{3}x^3 - \tfrac{1}{2}x(y^2 + z^2)\right].$$

With unit coupling along the fixed $x$ direction, $\varepsilon_{1,2} = -\partial_x\phi_{1,2} = 1 \pm x + cq$, positive near the origin. Then

$$\varepsilon_1\varepsilon_2 = 1 + (2c - 1)x^2 - c(y^2 + z^2) + O(|\mathbf{x}|^4),$$

with a negative-definite Hessian at the origin, and the envelope excursion $2\min(\varepsilon_1, \varepsilon_2) = 2(1 + cq - |x|)$ is also strictly maximal there. This is an existence example, not a prediction for a montage. The subharmonic maps above can still have interior minima; the restriction concerns maxima only.

#### S3.2 Isotropic orientation averages

For isotropically distributed unit orientations $\mathbf{n}$ with orientation-independent access and curvature, $\langle(\mathbf{n} \cdot \mathbf{E}_j)^2\rangle = |\mathbf{E}_j|^2/3$ and $\langle(\mathbf{n} \cdot \mathbf{E}_1)(\mathbf{n} \cdot \mathbf{E}_2)\rangle = \mathbf{E}_1 \cdot \mathbf{E}_2/3$: orthogonal fields cancel the averaged beat, but retain the DC intensity.

#### S3.3 Head-model procedure

To compare the spatial predictions on the same anatomy, we compute all maps in one open-access subject, IXI002 of the IXI dataset[2] (T1-weighted MRI; female, 35 years). The T1 image was segmented into six tissues (scalp, skull, cerebrospinal fluid, gray matter, white matter and eyes) and meshed with SimNIBS 3.2.3 `headreco` [12], with its CAT12 option [13]. Following Salvador et al. [14], we use conductivities of 0.33 (scalp), 0.008 (skull), 1.79

[2] https://brain-development.org/ixi-dataset/

(cerebrospinal fluid), 0.40 (gray matter), and 0.15 S/m (white matter). We assign 0.33 S/m to the eyes. We use these low-frequency values without a dispersion correction at the kHz carriers. The volume conductor is linear and quasi-static, so the carrier frequencies do not enter the maps.

The electrodes follow the published hippocampal montage of Violante et al. [15], placed by its recipe on the subject's registered 10–10 positions. Pair 1 (anterior) joins e1, 25 mm from T9 toward FT9, to e2, 10 mm from AF8 toward Fp2. Pair 2 (posterior) joins e3, 25 mm from T9 toward TP9, to e4, 10 mm from P8 toward PO8. Each electrode is a 20-mm disc of 3 mm of gel (4.0 S/m) under 2 mm of metal (10 S/m), meshed into the head model with SimNIBS 3.2.3; the resulting mesh has $3.64 \times 10^6$ linear tetrahedra. As a montage sensitivity, the 10–10 rendering of this montage, FT7–F8 (anterior) and TP7–P8 (posterior), which Yatsuda et al. [16] used as their starting montage, was meshed and solved in the same way. Each montage has its own mesh, carrying only its own four electrodes.

Each pair was solved once at 1 A. The potential $\phi_j$ (V) satisfies $\nabla \cdot (\sigma_{\text{cond}} \nabla \phi_j) = 0$, where $\sigma_{\text{cond}}$ is tissue conductivity (S/m). Current enters and leaves through each electrode's metal contact as a Neumann condition, distributed in proportion to nodal area; the rest of the scalp carries no normal current, and one pinned node fixes the gauge. The linear finite-element system was assembled and solved with Neuroelectrics' temporal-interference library, by conjugate gradients with algebraic-multigrid preconditioning, to a relative residual of $10^{-8}$. The field $-\nabla \phi_j$ was recovered at gray- and white-matter nodes by superconvergent patch recovery [17], separately within each compartment (446,877 node–compartment pairs). Dividing these fields by the solve current gives the field-per-current vectors $\mathbf{F}_j$, expressed in (V/m)/mA to match $I_j^{\text{pair}}$. Every current condition is a scaling of these two fields. With peak pair currents $I_1^{\text{pair}}$ (anterior) and $I_2^{\text{pair}}$ (posterior) summing to 4 mA, the ratio 1:1 is $2 + 2$ mA and 1:3 is 1 mA anterior plus 3 mA posterior, the two conditions of Violante et al. The ratio sweep sets the posterior share $I_2^{\text{pair}}/(I_1^{\text{pair}} + I_2^{\text{pair}})$ from 0.1 to 0.9 in steps of 0.025.

The field-to-polarization conversion follows §1.2.3: $\varepsilon_j(\mathbf{x}) = I_j^{\text{pair}} \mathcal{P}_j(\mathbf{x})$, with $\mathcal{P}_j = \lambda_0 \, \mathbf{F}_j \cdot \mathbf{n}$, one uniform static coupling $\lambda_0 = 0.5$ mV per V/m [18], and $\lambda_f \approx \lambda_0$. A uniform coupling multiplies the envelope map by $\lambda_0$ and the two second-order maps by $\lambda_0^2$. Target-to-reference ratios, normalized maps and focus positions do not depend on it. Hippocampal couplings of 0.12–0.18 mV per V/m [19, 20] would scale the absolute values by 0.24–0.36 and 0.06–0.13, respectively.

The detector compartment fixes the projection direction. A laminar direction for a pyramidal axon initial segment, a local axon direction for a node, or an orientation distribution for terminals defines a different access model. Isotropic averaging is one possible distribution, not an anatomical consequence of choosing terminals. Maximizing a geometric map over orientation gives an upper bound for that map at each location; it does not identify the detector's orientation.

The projection direction $\mathbf{n}(\mathbf{x}) = \mathbf{n}^*(\mathbf{x})$ is the envelope-maximizing direction at the reference ratio 1:1: the closed-form maximizer, over unit vectors, of $2 \min(|\mathbf{F}_1 \cdot \mathbf{n}|, |\mathbf{F}_2 \cdot \mathbf{n}|)$ [21]. It is chosen once at each node and then held fixed for 1:1, 1:3 and every ratio of the sweep, and all three maps use it. Along it, the 1:1 envelope map equals its maximum over orientation. At any other ratio it is the envelope seen by an element with that fixed orientation, which can be below that ratio's own maximum. As an orientation sensitivity, every statistic was repeated along a second fixed field, the radial direction from the brain centroid. The isotropic comparison averages the signed mixing term over uniformly distributed orientations before its magnitude is taken: $\langle \varepsilon_1 \varepsilon_2 \rangle_{\mathbf{n}} = \lambda_0^2 I_1^{\mathrm{pair}} I_2^{\mathrm{pair}} \, \mathbf{F}_1 \cdot \mathbf{F}_2 / 3$, so the isotropic beat excursion is $\frac{2}{3} \lambda_0^2 I_1^{\mathrm{pair}} I_2^{\mathrm{pair}} |\mathbf{F}_1 \cdot \mathbf{F}_2|$. Elements whose beats have opposite phase cancel in this average.

The target is the left hippocampus of a FreeSurfer 6.0.0 `recon-all` segmentation of the same T1 image (`aseg` label 17, 3903 $mm^3$) [22]. The region of interest (ROI) is the 1,568 gray- and white-matter nodes inside it. The reference is the 273,544 gray-matter nodes outside the ROI, including other deep gray matter. It is a gray-matter reference, not a cortex-only contrast. The mesh and the segmentation share one image frame; tissue-volume, centroid and white-matter checks confirmed their alignment. As a label sensitivity, the Neuromorphometrics atlas hippocampus, warped into the subject with SimNIBS 3.2.3 `mni2subject` and the subject's nonlinear MNI transform (1,345 nodes; Dice 0.72 with the FreeSurfer label), replaced the ROI. As a tissue sensitivity, the ROI was restricted to its gray-matter nodes (1,174 with the FreeSurfer label, 1,013 with the atlas label).

The target-to-reference ratio is the ROI 95th percentile divided by the reference 95th percentile; its mean-based companion divides the ROI mean by the same reference percentile. All percentiles and centroids weight nodes equally. The quadratic excursion and $\mathcal{I}$ are second order in the field, whereas the envelope excursion is first order. To separate this difference in degree from the spatial weighting, each second-order statistic is also given degree-matched, computed on the square root of the map. This is a geometric comparison; the raw maps remain the respective detector predictions before gain. The focus is the centroid of the top 10% of ROI nodes, ranked by the map's own value, with 5, 25 and 50% as a sensitivity. Ranking makes the focus exactly invariant to a uniform positive factor. Its displacement from 1:1 is measured along the hippocampal long axis, the first principal axis of the ROI nodes, with anterior positive. Field projections still use $\mathbf{n}^*$, independently of this reporting axis. The 1:1 to 1:3 displacement was computed for every combination of montage, label, ROI tissue definition and focus fraction (32 per map), each montage along its own 1:1 direction.

No signed DC-source or mean-response map is computed. For a spatially uniform detector coefficient, $Y_{\mathrm{DC}} = \frac{1}{2} \sigma''(v^*) \mathcal{I}$ (§1.2.4) is $\mathcal{I}$ rescaled, with the sign of $\sigma''(v^*)$. A nonuniform coefficient would require an operating-point map, which a head model does not provide, and a mean response would additionally require a circuit model. In particular, $\sigma''(v^*)$ is curvature at the population model's operating point, not a measurement of the transfer at the axon initial segment. Assigning that coefficient to an anatomical detector requires a calibrated access and input–output model.

##### S3.4 Sensitivity of focus displacement

The spatial ordering in the article persists across montage, labeling, tissue, and focus-fraction choices. Table S4 gives the ranges; orientation changes absolute contrast more than the atlas label in this subject. For the reference projection and label, the top-5–50% focus moves 2.2–4.0 mm anteriorly for the envelope and 2.4–8.2 mm posteriorly for mean-square polarization.

The sweep shows two kinds of steering (Fig. 14e,f). The envelope ratio peaks near balance (1.24 at a posterior share of 0.525) and falls to 0.89–0.94 at the extremes. Its focus moves only while the two carriers are comparable inside the hippocampus. At a posterior share of 0.6 or more, the anterior pair is the weaker carrier at more than 96% of hippocampal nodes; at 0.4 or less, the posterior pair is. The envelope map then equals twice the weaker pair's polarization over most of the ROI, and its measured focus changes little with further imbalance. The focus of $\mathcal{I}$ moves continuously instead, from 1.5 mm anterior at a posterior share of 0.1 to 6.3 mm posterior at 0.9, while its ratio stays between 0.79 and 0.94 (0.89–0.97 degree-matched). The quadratic excursion keeps one ratio and one focus across the whole sweep.

**Table S4:** Focus displacement from 1:1 to 1:3. Envelope shifts are anterior; mean-square shifts are posterior. The quadratic beat shift is zero in every case. Contrasts quoted in the last column are raw 1:1 envelope/quadratic contrasts.

| Sensitivity | Envelope (mm) | Mean square (mm) | Contrasts |
| --- | --- | --- | --- |
| Atlas label | 2.0–3.8 | 3.2–5.9 | 1.17 / 1.04 |
| Radial direction | 1.9–2.8 | 2.0–3.7 | 1.62 / 1.97 |
| All 32 combinations | 0.7–8.1 | 0.5–10.6 | |

The gray-matter-only comparison uses 1,174 FreeSurfer hippocampal nodes against the unchanged gray-matter reference. Table S5 gives both contrast definitions for all four maps. Degree matching takes the square root of a map before computing its statistics. At 1:1 only the envelope p95 contrast exceeds one; at 1:3 none does. No raw or degree-matched mean contrast reaches one in either tissue definition.

**Table S5:** Gray-matter-only hippocampal contrasts, 1:1 / 1:3. Each denominator is the reference p95 of the same raw or square-root map.

| | Raw map | | Square-root map | |
| --- | --- | --- | --- | --- |
| Map | p95 contrast | Mean contrast | p95 contrast | Mean contrast |
| Envelope | 1.086/0.839 | 0.757/0.547 | – | – |
| Quadratic beat | 0.935/0.935 | 0.508/0.508 | 0.967/0.967 | 0.696/0.696 |
| Isotropic beat | 0.943/0.943 | 0.512/0.512 | 0.971/0.971 | 0.698/0.698 |
| Mean square | 0.715/0.765 | 0.396/0.462 | 0.845/0.874 | 0.615/0.665 |

##### S3.5 Envelope and mean-square changes under current-ratio steering

The mean-square polarization changes by $\mathcal{I}_{1:3}/\mathcal{I}_{1:1} = (\mathcal{P}_1^2 + 9\mathcal{P}_2^2)/[4(\mathcal{P}_1^2 + \mathcal{P}_2^2)]$, exceeding one only where $|\mathcal{P}_2| > \sqrt{3/5}|\mathcal{P}_1| \approx 0.775|\mathcal{P}_1|$. Its hippocampal mean rises by 24% and its focus moves 4.5 mm posteriorly. Equal summed currents therefore do not match local RMS polarization.

Local envelope excursion increases under 1:3 where $|\mathcal{P}_1| > 2|\mathcal{P}_2|$, reaching $1.5\times$ where $|\mathcal{P}_1| \geq 3|\mathcal{P}_2|$. A selective or thresholded envelope response therefore remains possible despite the lower ROI mean excursion.

The mean-square increase holds across the eight montage–label–tissue variants in Table S6: 17.2–29.7%, while the ROI-mean envelope excursion falls by 43.9–46.2% and both beat maps fall by 25%. Focus fraction does not enter an ROI mean; these eight variants are the same two montages, two labels, and two tissue selections used in the 32-combination focus check.

The local inequalities hold node by node. Along $\mathbf{n}^*$ in the baseline Violante/FreeSurfer GM+WM ROI, mean square rises at 1,353 of 1,568 nodes (86.3%), whereas the envelope rises at two (0.13%). Across the eight variants the fractions are 80.8–90.9% and 0–0.2%,

**Table S6:** Mean-square ROI change from 1:1 to 1:3, along each montage's fixed 1:1 envelope-maximizing direction. All entries are percentages.

| | FreeSurfer | | Atlas | |
|---|---:|---:|---:|---:|
| Montage | GM+WM | GM | GM+WM | GM |
| Violante | +24.4 | +27.3 | +29.7 | +29.3 |
| Yatsuda | +17.2 | +18.9 | +18.2 | +19.8 |

respectively. Thus a selectively weighted envelope response remains possible, but its increasing subset is small in this example. The envelope rises at 8.9% of reference nodes for Violante and 14.0% for Yatsuda; this reference includes all gray matter outside the ROI, not only cortex. These are equally weighted node counts along the fixed $\mathbf{n}^*$, not radial projections or volume-weighted fractions.

##### S3.6 Field orientation relative to hippocampal anatomy

The fields in IXI002 follow neither the hippocampal long axis nor the local laminar direction. Table S7 compares the carrier fields $\mathbf{E}_1, \mathbf{E}_2$ and each montage's balanced-envelope-maximizing direction $\mathbf{n}^*$ at $2 + 2$ mA. The principal coordinate axes of the 1,568-node FreeSurfer hippocampal region of interest (ROI) are PC1, the anterior-positive long axis; PC2, lateral-positive; and PC3$=$ PC1 $\times$ PC2, normal to its best-fit plane. Angles are unsigned, from 0 to $90^\circ$, and nodes receive equal weight. Weighting by field magnitude, or envelope maximum for $\mathbf{n}^*$, changes these angular medians by at most about $1.5^\circ$.

| Montage | Direction | PC1 | PC2 | PC3 | Laminar |
|---|---|---:|---:|---:|---:|
| Violante | $\mathbf{E}_1$ | 71 (63–78) | 25 (17–33) | 79 (73–84) | 69 (53–80) |
| | $\mathbf{E}_2$ | 58 (51–67) | 35 (27–42) | 83 (77–87) | 72 (57–81) |
| | $\mathbf{n}^*$ | 66 (62–71) | 28 (22–34) | 80 (73–85) | 69 (53–80) |
| Yatsuda | $\mathbf{E}_1$ | 71 (64–78) | 25 (20–35) | 76 (69–84) | 74 (55–83) |
| | $\mathbf{E}_2$ | 77 (71–83) | 21 (15–27) | 79 (70–85) | 74 (54–83) |
| | $\mathbf{n}^*$ | 75 (66–83) | 23 (16–32) | 78 (70–85) | 74 (56–83) |

**Table S7:** Angles in degrees, median (interquartile range). Coordinate-axis comparisons use all 1,568 ROI nodes; laminar comparisons use the 934 nodes where that direction is defined. Yatsuda denotes the FT7–F8, TP7–P8 rendering.

The laminar direction is the normalized gradient of HippUnfold's inner–outer Laplace coordinate [23], sampled at the nearest voxel without smoothing. HippUnfold 1.5.2-pre.2 processed the same T1 image; its container, arguments and segmentation-model hash are recorded in `docs/fem_ixi002_violante.md`. The coordinate has a 0.2 mm grid in T1 world coordinates. It defines directions at 934 nodes (59.6% of the ROI); 565 are interior, with their voxel and all six face neighbors inside the Laplace domain. The laminar direction lies $33^\circ$ (21–54) from PC3 and $76^\circ$ (55–83) from PC2. Its median spread about its own principal axis is $31^\circ$ (23–51), so one uniform direction cannot follow it throughout the region.

A laminar-aligned detector samples smaller polarizations than an optimally oriented one. In the Violante montage, median absolute projections of the unit carrier directions onto the laminar direction are 0.36 and 0.31. The map fractions in Table S8 are computed node by node, each divided by that map's own maximum over orientation. The quadratic and mean-square denominators therefore need not occur at $\mathbf{n}^*$. These fractions describe geometry under a laminar-detector hypothesis, before state-dependent detection or recurrent gain.

| Montage | Nodes | Envelope | Quadratic beat | Mean square |
| --- | --- | ---: | ---: | ---: |
| Violante | All defined (934) | 0.29 (0.11–0.57) | 0.11 (0.02–0.34) | 0.12 (0.04–0.33) |
| | Interior (565) | 0.25 (0.10–0.54) | 0.08 (0.02–0.29) | 0.09 (0.03–0.31) |
| Yatsuda | All defined (934) | 0.25 (0.09–0.55) | 0.07 (0.01–0.32) | 0.08 (0.02–0.33) |
| | Interior (565) | 0.25 (0.10–0.47) | 0.07 (0.02–0.25) | 0.08 (0.02–0.26) |

**Table S8:** Laminar-projected map divided by its orientation maximum, median (interquartile range). Restricting the Violante comparison to interior nodes gives carrier and $\mathbf{n}^*$ angles to the laminar direction of $71^\circ$, $74^\circ$, and $71^\circ$, respectively.

The carrier directions themselves differ by a median $14.2^\circ$ (10.2–18.6) in the Violante montage and $7.5^\circ$ (4.2–11.4) in the Yatsuda rendering; their 95th percentiles are $29.2^\circ$ and $16.8^\circ$. The renderings also differ in electrode layout. With the tested 20-mm discs, the Violante e2 center is 9.4 and 18.4 mm from AF8 and Fp2, and e4 is 10.4 and 19.0 mm from P8 and PO8. These separations meet the 20-mm overlap criterion if those cap positions are occupied, for this layout and disc size.

##### S3.7 Continuum bounds and recovered interface jumps

Median map jumps across tissue interfaces are 1.13–1.34 along the common direction $\mathbf{n}^*$ (Table S9). These projected ratios differ from the conductivity bounds on field magnitude and maps maximized over orientation. All measurements here use IXI002, the Violante montage, and $2 + 2$ mA.

Interfaces are faces shared by tetrahedra of different tissue tags: 241,780 CSF/gray-matter faces and 253,608 gray/white-matter faces, with no white-matter/CSF faces. The median CSF/gray-matter edge is 1.51 mm (interquartile range 1.37–1.66). At each interface node, each side's field is averaged over its incident interface-face element samples; the normal is the normalized sum of their area vectors. Both sides use the balanced-envelope-maximizing direction $\mathbf{n}^*$ of the recovered gray-matter nodal fields. This direction is not reoptimized for the side-averaged fields. Fixed-projection ratios retain high-side values exceeding $10^{-12}$ times that side's map maximum.

For a continuum interface between isotropic conductivities, let $r = \sigma_{\text{high}}/\sigma_{\text{low}} \geq 1$, where “high” and “low” identify the more and less conductive sides, and let $\boldsymbol{\nu}$ be the unit interface normal. Tangential-field and normal-current continuity give

$$\mathbf{E}_{j,\text{low}} = A\mathbf{E}_{j,\text{high}}, \qquad A = \mathbf{1} + (r - 1)\boldsymbol{\nu}\boldsymbol{\nu}^{\mathsf{T}}, \qquad j = 1, 2, \tag{S9}$$

where $\mathbf{1}$ is the identity. The symmetric matrix $A$ has eigenvalues $1, 1, r$. For unit $\mathbf{n}$, define $\mathbf{m} = A\mathbf{n}/|A\mathbf{n}|$; then $\mathbf{n} \cdot A\mathbf{E}_j = |A\mathbf{n}|\, \mathbf{m} \cdot \mathbf{E}_j$, with $1 \leq |A\mathbf{n}| \leq r$. For the map bounds, the scalar field-to-polarization coupling is the same on both sides. Let $M_k$ denote a map's maximum over unit orientation, with degree $k = 1$ for envelope excursion and $k = 2$ for quadratic excursion or mean-square polarization. For nonzero $M_{k,\text{high}}$,

$$1 \leq \frac{M_{k,\text{low}}}{M_{k,\text{high}}} \leq r^k. \tag{S10}$$

The upper bound follows by maximizing the projection identity. For the lower bound, choose $\mathbf{n}$ parallel to $A^{-1}\mathbf{m}$ for a high-side maximizer $\mathbf{m}$; its scale factor is at least one. Field magnitude obeys the corresponding degree-one bound. Here $r = 4.475$ at CSF/gray matter and 2.667 at gray/white matter, giving squared bounds 20.03 and 7.11.

A generic fixed oblique projection has neither the floor one nor the ceiling $r^k$: normal and tangential contributions can cancel on either side. An exact low-side envelope maximizer nevertheless retains the envelope floor, and an exact high-side maximizer retains its ceiling. Gray matter is the low side at CSF/gray matter and the high side at gray/white matter, but the measured $\mathbf{n}^*$ maximizes recovered nodal fields, not the side averages used for jumps. Optimization and field averaging must therefore be distinguished when applying the continuum bounds.

| Low/high ratio | Nodes | Envelope | Quadratic beat | Mean square |
| --- | ---: | ---: | ---: | ---: |
| GM/CSF | 120,892 | 1.17 (1.04–1.53) | 1.28 (1.06–2.07) | 1.25 (1.04–1.97) |
| WM/GM | 126,426 | 1.13 (1.03–1.38) | 1.33 (1.08–2.01) | 1.34 (1.08–2.05) |

**Table S9:** Projected map jumps along the same $\mathbf{n}^*$ on both sides, median (interquartile range). GM denotes gray matter and WM white matter. The conductivity bounds in Eq. (S10) apply to each map's own orientation maximum, not these projections.

The median angle between $\mathbf{n}^*$ and the interface normal is $64^\circ$ at CSF/gray matter and $63^\circ$ at gray/white matter. Across maps and interfaces, 4.4–12.8% of the projected ratios lie below one and 0.2–2.9% exceed $r^k$. The largest envelope and quadratic ratios are $7.2 \times 10^4$ and $1.29 \times 10^5$, respectively; large ratios can arise from small denominators and do not measure large absolute exposure.

Even separately optimized maps depart from the continuum bounds in the recovered fields (Table S10): 96.7–98.3% lie within them, 1.6–3.3% below one, and fewer than 0.05% above the ceiling. First percentiles are 0.988–0.997, but minima reach 0.686.

| Interface | Map | Below 1 | Minimum | Above $r^k$ | Maximum | p1 |
| --- | --- | ---: | ---: | ---: | ---: | ---: |
| CSF/GM | Envelope | 3513 | 0.885 | 33 | 7.90 | 0.995 |
| | Quadratic beat | 3845 | 0.796 | 3 | 20.63 | 0.989 |
| | Mean square | 3936 | 0.686 | 3 | 21.27 | 0.988 |
| GM/WM | Envelope | 2275 | 0.920 | 45 | 3.51 | 0.997 |
| | Quadratic beat | 2075 | 0.877 | 33 | 8.67 | 0.995 |
| | Mean square | 2211 | 0.880 | 34 | 8.57 | 0.995 |

**Table S10:** Ratios of each map's own orientation maxima, low/high conductivity. Tail entries are node counts, with denominators in Table S9; p1 denotes the first percentile. Counts use a relative tolerance of $10^{-9}$ at the ceiling and an absolute tolerance of $10^{-9}$ at one.

Component measurements quantify these departures without establishing their cause. The high-side normal fraction of $\mathbf{E}_1$ has nodal medians 20% and 46% at the two interfaces. Applying the continuum transform to each high-side field predicts median projected jumps of 1.26–1.80. For faces whose high-side normal component is at least 10% of field magnitude, the realized $\mathbf{E}_1$ normal jump is 2.15 (1.45–3.18) at CSF/gray matter and 1.88 (1.51–2.24) at gray/white matter. Varying that cutoff from 0 to 50% gives medians 1.97–2.17 and 1.88–1.90; the corresponding $\mathbf{E}_2$ ranges are 1.99–2.17 and 1.86–1.88. Element-face tangential continuity holds to rounding (largest residual $5.2 \times 10^{-11}$ of the high-side field). Nodal side averages do not retain this identity: their median tangential residuals are about 1% of the field.

At nodes above the own-maximum ceiling, the median realized $\mathbf{E}_1$ normal jump exceeds $r$ for all six map/interface combinations; the envelope subsets give 7.08 and 2.80. Tangential residuals here are normalized by the high-side tangential magnitude; their medians occupy the 60th–75th percentiles of all-node residuals. Below-floor subsets have median normal ratios 0.81–1.14. These conditional medians associate the map tails with normal-component scatter; they do not determine the cause of every violation. Continuous linear finite elements enforce the normal-current condition in the weak formulation, not face by face. Whether refinement closes the gap remains unresolved; refining this mesh would also retain its segmented boundary.

The exposure statistics compare nodes near interfaces with those farther away. “Near” means within 2 mm of an interface vertex or face centroid. Gray-matter 99th percentiles near CSF are 0.90, 0.86, and 0.93 times those farther away for envelope, quadratic, and mean-square maps. White-matter ratios near the gray/white interface are 1.25, 1.62, and 1.57. Of each map’s top 1% of brain nodes, 67–73% are white matter and 81–82% lie near the gray/white interface, compared with 73% of all brain nodes; 24–31% lie near CSF, compared with 47.5% of all nodes.

A separate check of local maxima holds the projection along the spatially fixed $x$ direction. A strict local maximum exceeds every node sharing a tetrahedron edge within the same tissue; a boundary node belongs to a face adjoining another tissue. Boundary fractions of mean-square maxima are 98.0% in gray matter and 96.5% in white matter, against boundary fractions of 90.0% and 73.4% among all nodes. The quadratic beat gives similar fractions, 97.9% and 96.1%, despite lacking the subharmonic restriction. Mean-square interior maxima number 262 of 13,144 in gray matter and 227 of 6,395 in white matter; the quadratic counts are 270 of 12,659 and 245 of 6,262. With 95.4% of all brain nodes already within 2 mm of an interface, these mesh-dependent statistics do not sharply test the continuum restriction in §1.2.4.

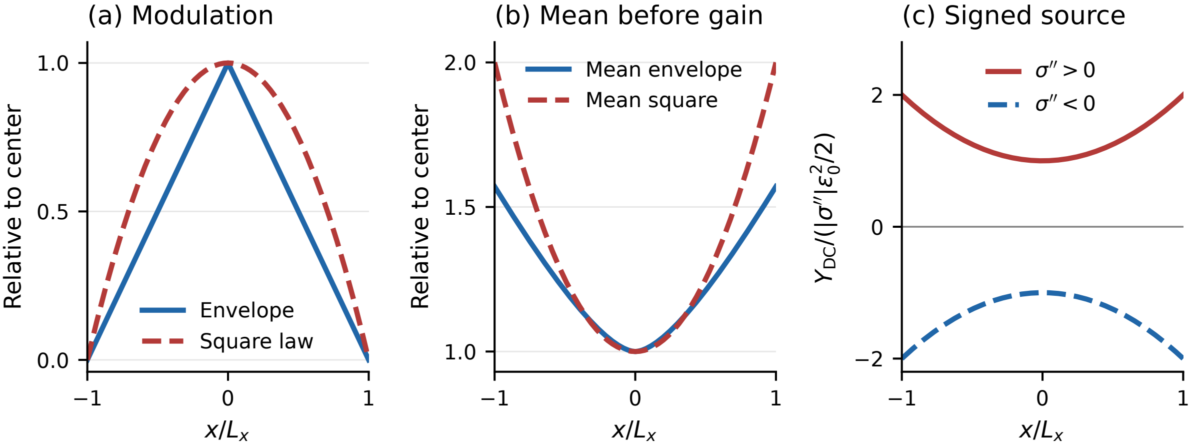

**Figure S13: Envelope and quadratic spatial maps.** Illustrative line profile: $\varepsilon_1(x) = \varepsilon_0(1 + x/L_x)$ and $\varepsilon_2(x) = \varepsilon_0(1 - x/L_x)$ on $-L_x \leq x \leq L_x$, with polarization scale $\varepsilon_0 > 0$ (mV) and length $L_x > 0$ (m). In (a,b), each geometric curve is divided by its own positive value at $x = 0$. *(a)* Modulation is $1 - |x/L_x|$ for envelope following and $1 - (x/L_x)^2$ for quadratic detection: both peak centrally, but the quadratic profile is broader here. *(b)* The mean envelope and mean-square polarization $\mathcal{I}$ both increase toward the edges; neither includes a signed detector gain. *(c)* The static JR rate source $Y_{\mathrm{DC}} = \sigma''\mathcal{I}/2$ for uniform positive curvature (solid red) or negative curvature of the same magnitude (dashed blue). Both use the same positive scale $|\sigma''|\varepsilon_0^2/2$, giving $\pm[1 + (x/L_x)^2]$; the gray line marks zero. These are assumed detector states before recurrent feedback, not inferred physiological responses. This is a line profile, not a head model or a demonstration of three-dimensional focusing.

### S4 Recurrent amplification and numerical checks

These protocols support the coupling, timing, and field-induced gamma results in §3.4–§3.6.

#### S4.1 JR coupling-sweep settings

The coupling sweeps of Figs. 9 and S11, and the transcranial alternating-current stimulation (tACS) control of Fig. S3, use the single JR column with the field-free operating point $v^*$ pinned. For each global connectivity $C$, we solve the field-free fixed-point relation analytically for the external drive $p(C)$ that holds $v^*$ (hence $\sigma''(v^*)$) fixed. We vary $C$ toward the alpha Hopf and read $\gamma, \omega_0$ from the $6 \times 6$ Jacobian. The field is the AM surrogate of main-text Eq. (14) for Fig. 9, genuine two tones for the timing comparison (Fig. S11), or a direct in-band sinusoid $s(t) = \varepsilon \cos \Omega t$ ($\varepsilon = 0.1$ mV) for the tACS control (Fig. S3). The readout is the lock-in of $v$ at $\Delta f$, except in the timing comparison, which reads the modulation and mean of the same pyramidal rate $r_P = \sigma(v + s)$ with 18 s settling and a 20 s window for each waveform. The response-ratio comparison between Figure 9 and Figure S3 uses $v^* = 8.30$ mV, TI surrogate amplitude 0.3 mV with $m = 1$ and $f_c = 100$ Hz, and tACS amplitude 0.1 mV, driven at each field-free modal frequency. The original TI amplitudes are interpolated logarithmically in $C$ onto the tACS grid. For the waveform comparison, both the surrogate and two-tone TI are rerun on that grid with 12 s settling and a 6 s window. Pinning fixes the background curvature; it does not cancel the stimulation-induced mean shift. Additional controls at $C = 110$, 133.9091, and 136.3 use a tACS amplitude of 0.0143039 mV, matched to the magnitude of the leading TI beat source. They record mean voltage, mean rate, and lock-in with 12 s settling and a 6 s window, repeated with 60 s settling and a 20 s window; the latter settings also test genuine two tones.

#### S4.2 PING coupling-sweep settings

We compute the linear reference's second-order source from the PING quadratic terms at the central carrier, 300 Hz, and apply the full linearized network response over 15–90 Hz in 0.025 Hz steps. Using the distinct AM sidebands changes the peak gain by less than 0.1% across this sweep.

The simulated coupling sweep uses the AM surrogate, $A_f = 8$, with 5 s settling and a 4 s window. We search around each linear resonance, extending the frequency grid until each sampled maximum is bracketed, and compare amplitudes $A_f = 2, 4, 8$ at nine couplings. Local parabolic interpolation changes the sampled peaks by less than 1.4%. The figure scales the linear reference by the median ratio of simulated to linear peaks over $14.5 < J < 16$. The amplitude check normalizes peak response divided by $A_f^2$ and linear gain to its value at $A_f = 2$, $J = 15.53$. These normalizations compare gain variation with the detector coefficient allowed to vary along this unpinned sweep.

#### S4.3 Mode competition and finite-amplitude gain in PING

In NMM2 PING, $J$ is the mean inter-neuron QIF synaptic weight. Sweeping $J$ at fixed background drive toward the gamma Hopf reveals two competing modes (Fig. S10). A second mode near 55 Hz carries the linear-response peak over $14.6 \lesssim J \lesssim 16.2$; the critical mode carries it at lower couplings and again near the Hopf, where its frequency is about 50 Hz. In that near-Hopf interval, $0.0014 \lesssim \gamma \lesssim 0.0081$ $\text{ms}^{-1}$, the linear gain scales as $1/\gamma$ with a fitted exponent of 1.02 over a 5.9-fold damping range. The full-sweep exponent is

0.71, so a single-mode law does not describe the whole curve. Coupling-dependent sensitivity [10] therefore includes changes in which mode carries the peak.

At $A_f = 8$, the simulated response exceeds the normalized linear reference by up to 48% in the amplitude check, then saturates. At a quarter of that amplitude ($A_f = 2$, one sixteenth of the power), the departures stay within 11% at the nine tested couplings. At the final coupling the 50.5 Hz control is attracting under both waveforms (§S4.6). The alpha JR and gamma NMM2 circuits share the $1/\gamma$ gain scaling of their critical mode despite their different mixers, with amplification adjustable through coupling.

##### S4.4 TI/tACS ratios and finite-amplitude saturation

Table S3 gives the AM and genuine two-tone response ratios for the three coupling controls specified in §S4.1. The predicted linear ratio is 0.143 for the unequal amplitudes in Figs. 9 and S3; the common transfer cancels at a fixed state. The stronger direct response saturates earlier near the Hopf: multiplying its input by 6.99 increases its output by only 6.97, 3.95, and 1.96 at those three couplings. The departures from the linear ratio accompany stimulation-induced mean shifts that field-free pinning does not cancel. These are not equal-RMS comparisons; matching conventions are given in §1.2.5.

##### S4.5 QIF integration and matched-carrier protocol

The finite network uses the PING model and observables defined in §2.6. The following settings support the weak-drive and field-induced gamma comparisons.

The finite cutoff approximates the infinite-voltage reset model underlying the exact MPR mean field [24]. For a single neuron obeying $\tau_m \dot{V} = V^2 + q$ at constant normalized drive $q > 0$, integration from reset $-V_{\text{peak}}$ to spike threshold $+V_{\text{peak}}$, with instantaneous reset, gives the exact firing rate

$$r_{\text{cut}} = \frac{\sqrt{q}}{2\tau_m \arctan(V_{\text{peak}}/\sqrt{q})}, \qquad r_\infty = \frac{\sqrt{q}}{\pi\tau_m}.$$

Here $r_\infty$ is the infinite-cutoff limit. Increasing population size alone does not remove the finite-cutoff error.

Euler integration uses 0.0025 ms steps and 800 ms settling, exceeding four field-free relaxation times at $\bar{\eta} = 0.85$ (176 ms). Measurements cover whole beat cycles to avoid phase-coverage bias: 44 at 55 Hz and 34 at 42 Hz (800 and 810 ms).

We also run both conditions at $A_f = 10$ per tone with the same measurement settings. For $\bar{\eta} = 0.85$, separate checks double the population size, double the measurement window, or halve the integration step; further runs raise $V_{\text{peak}}$ to 200 and 400 at both time steps. An equal-RMS mean-field control replaces the two tones by one 300 Hz carrier with peak amplitude $\sqrt{2}A_f$, using the same duration: both inputs have mean-square amplitude $A_f^2$ over these windows. The carrier comparison starts from the field-free equilibrium and uses 800 ms settling and 800 ms measurement, with a 3200 ms window to check spectral leakage at the larger amplitude.

A longer window reduces the single carrier's apparent 55 Hz depth from 0.011 to $9.2 \times 10^{-5}$, while TI's stays at 0.30–0.31; the former is spectral leakage.

##### S4.6 Stability of the driven PING endpoint

At the final coupling, $J = 16.5901$, we integrate the variational equations at 50.5 Hz, close to the sampled response peak (50.48 Hz). The AM surrogate at carrier 300 Hz and modulation 50.5 Hz contains frequencies 249.5, 300, and 350.5 Hz, so its full forcing period is 2 s. After 8 s of settling, we compute the perturbation multipliers over that full period and repeat over the next period. Moduli below one indicate decay of perturbations to the periodic response. Two-tone controls at $J = 16.5663$ and 16.5901, both with a 50.5 Hz beat, use 5 s settling, direct perturbation decay, and an 8 s finite-time Lyapunov estimate.

Although a DC-only averaged calculation predicts an unstable endpoint, the full periodically forced solution remains attracting: its largest perturbation multiplier is 0.034 over the 2 s forcing period. Increasing settling from 0.6 to 3 s changes the endpoint lock-in by 0.8%. With genuine two tones, the 50.5 Hz endpoint control also attracts nearby trajectories: perturbations decay at $-0.0014$ $\text{ms}^{-1}$, and the 8 s Lyapunov estimate is $-0.00079$ $\text{ms}^{-1}$. These controls test a nonlinear driven response, not linear gain about the DC-shifted equilibrium.

##### S4.7 Finite-network numerical checks

At $A_f = 10$ and $\bar{\eta} = 0.85$, the finite-network beat depth is 0.093 for the published cutoff, versus the mean-field value 0.128. Raising the spike cutoff from $V_{\text{peak}} = 100$ to 200 and 400 gives depths 0.127 and 0.139, while the mean-rate increase stays at 2.8–2.9%. At the original cutoff, doubling the population gives 0.083 and halving the time step gives 0.093. The response is therefore sensitive to the finite spike cutoff. Halving the step at cutoffs 200 and 400 gives depths 0.121 and 0.141, respectively: cutoff dependence persists, and quantitative convergence remains unestablished at this population size. At the plotted cutoff, the pooled spike-phase vector strength is 0.046; median per-neuron phase consistency remains negative in field-off and field-on windows at all three cutoffs.

At $A_f = 35$ and $V_{\text{peak}} = 100$, halving the step from 0.0025 ms changes the rate lock-in by less than 0.3% and pooled vector strength by at most 1.2%. The latter is sensitive to the cutoff at $\bar{\eta} = 0.85$. For cutoffs 100, 200, and 400, pooled vector strength is 0.115, 0.168, and 0.193 at the original step, and 0.114, 0.159, and 0.186 at half the step. At $\bar{\eta} = 1.5$ it ranges from 0.127 to 0.130 across the six runs. For each drive the rate lock-in and mean rate stay within 2.2% and 3%, respectively, of their values at the original step and cutoff.

##### S4.8 A cutoff-free theta-neuron check

The change of variables $V_j = \tan(\theta_j/2)$ converts the QIF equation to

$$\tau_X \dot{\theta}_j = (1 - \cos\theta_j) + (1 + \cos\theta_j)(\eta_j + \mathcal{U}_X),$$

where $X \in \{E, I\}$ labels the population and $\mathcal{U}_X$ is its total synaptic and field drive in normalized units (Eq. (16)). An upward crossing of $\theta = \pi$ emits a spike; wrapping by $2\pi$ replaces the finite voltage cutoff and reset. We linearly interpolate the crossing time for phase statistics. Empirical spike counts still drive the original second-order synapses. Excitability quantiles, initial voltage, coupling, carrier, and readouts are unchanged.

The pilot used $\bar{\eta} = 0.85$, $A_f = 10$, $f_c = 300$ Hz, a 55 Hz beat, and 800 ms settling. Before running it, we set a stopping rule: rate depth must change by less than 5% under separate step halving, population doubling, and window doubling before extending this solver to carrier controls. Table S11 gives every tested setting. Step and window changes satisfy that criterion; population doubling does not, so the pilot stops. No finite-network equal-RMS control was run.

| Condition | $N$ per population | Step (ms) | Window (ms) | Mean E rate (Hz) | Beat depth |
| --- | ---: | ---: | ---: | ---: | ---: |
| Field off | 8000 | 0.0025 | 800 | 50.4 | 0.006 |
| Two tones | 8000 | 0.0025 | 800 | 51.8 | 0.156 |
| Half step | 8000 | 0.00125 | 800 | 51.8 | 0.155 |
| Double population | 16000 | 0.0025 | 800 | 51.8 | 0.137 |
| Double window | 8000 | 0.0025 | 1600 | 51.8 | 0.151 |
| Exact mean field | $\infty$ | 0.0025 | 800 | 52.1 | 0.128 |

**Table S11:** Cutoff-free weak-drive checks. Depth is the rate lock-in divided by mean rate. Relative to the two-tone baseline it changes by $-0.4\%$, $-11.9\%$, and $-3.0\%$ under step, population, and window changes. Only the baseline settings have a matched field-off run.

Removing the cutoff raises the baseline depth from 0.093 to 0.156. The three cutoff results are compatible with an inverse-cutoff correction: a fit of $d_\infty - c/V_{\mathrm{peak}}$ gives $d_\infty = 0.156$, with residuals of about 0.002. This agreement supports a cutoff contribution but does not establish joint numerical convergence. Doubling the population moves the theta result toward the exact mean field, while also increasing the largest sampled Euler step in phase from about 1.5 to 3.2 radians. A combined population and time-step limit remains untested.

Pooled spike-phase vector strength rises from 0.002 without stimulation to 0.068–0.077 in the driven runs. Median per-neuron phase consistency remains negative, from $-0.015$ to $-0.005$, and supplies no evidence for strong individual phase locking. The finite network therefore supports the presence of population-rate modulation; its quantitative weak-input depth and agreement with the mean field remain unresolved.

##### S4.9 Fast-carrier estimate at the illustrated amplitudes

At $A_f = 35$, the fast-carrier voltage excursion is $A_f/(\tau_E\omega_c) \approx 1.2$ per tone in model units, making these runs finite-amplitude illustrations. For two nearby carriers, the quadratic voltage term produces a constant excitatory-drive shift $\delta\eta_E \simeq A_f^2/(\omega_c\tau_E)^2$: about 1.5 at $A_f = 35$, compared with 0.12 at $A_f = 10$. At $\bar{\eta} = 0.85$, the Hopf threshold for a drive shift applied only to the excitatory population is $\delta\eta_E^* \approx 0.286$. The larger field is therefore expected to cross the threshold; the smaller one remains below it.

We refine this estimate using the full PING linear carrier responses and their second-order DC source, solving for the carrier-averaged equilibrium and its stability with the source evaluated at that equilibrium. At $\bar{\eta} = 0.85$ and $A_f = 35$, this gives $\delta\eta_E \approx 1.65$ and a leading eigenvalue with real part $+0.032\ \mathrm{ms}^{-1}$. This approximation isolates the mean shift. Direct two-tone integrations retain the beat forcing and reproduce the off-beat gamma line, providing a separate check.

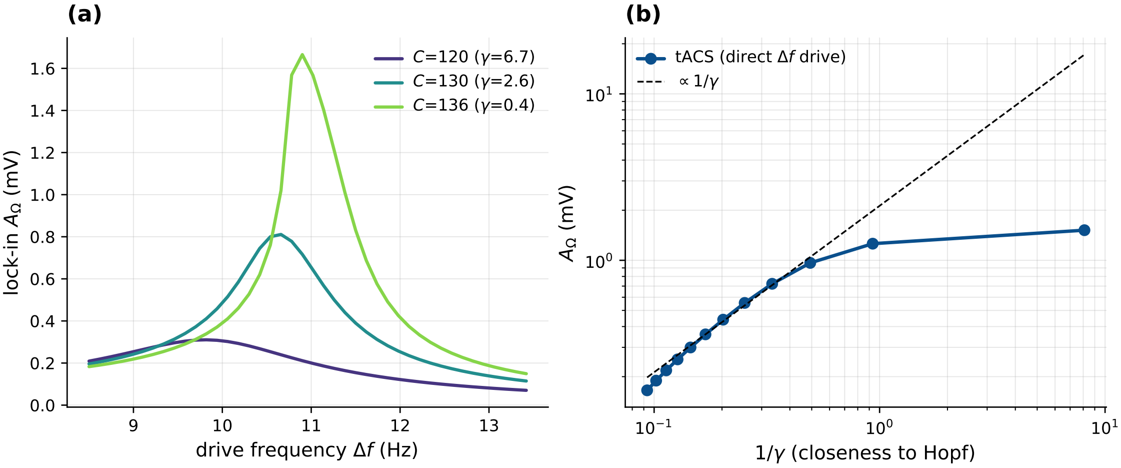

**Figure S3: tACS shares the network amplifier (Jansen–Rit).** A direct low-frequency (tACS) drive at $\Delta f$ enters the column without a carrier, so it needs no demodulation, but feeds the same near-Hopf resonator. With the field-free operating point pinned, sweeping the coupling $C$ toward the alpha Hopf: *(a)* the lock-in resonance at $\Delta f$ sharpens and grows as $C \to C^*$; *(b)* the response grows as $1/\gamma$ (dashed) and saturates near criticality—the same network amplification as the demodulated TI drive (Fig. 9). The leading tACS response is linear in the field; the TI beat is quadratic. Their response ratio is independent of damping in linear response and changes at the finite amplitudes nearest the Hopf (§3.4). Here $\gamma > 0$ describes the field-free state.

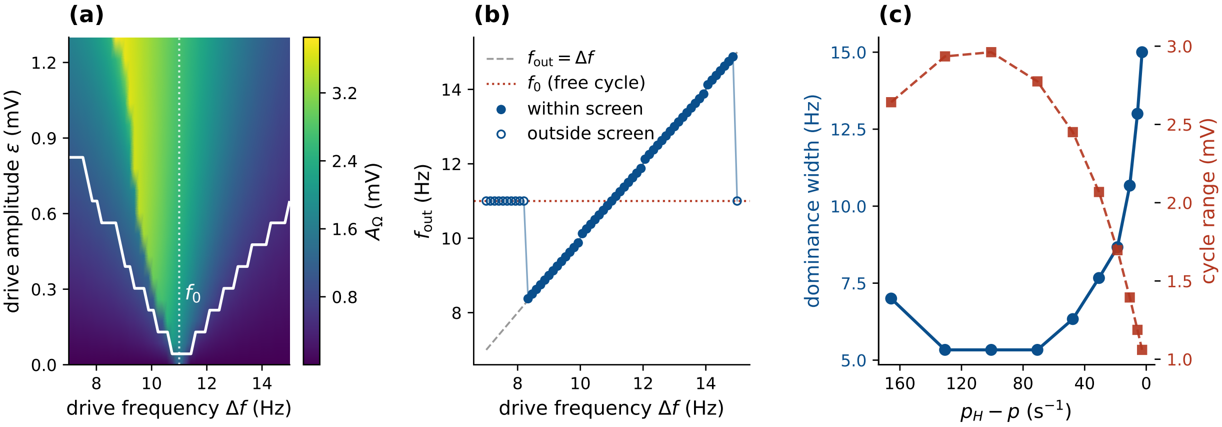

**Figure S4: Frequency dominance in the driven autonomous Jansen–Rit column.** The column is set in its autonomous alpha limit cycle ($p = 250$, $f_0 \approx 11$ Hz) and driven by a direct in-band sinusoid. *(a)* The set $|f_{\text{out}} - \Delta f| < 0.3$ Hz (white contour, nonzero drive) widens near $f_0$ (dotted) as the drive increases. Color gives the lock-in amplitude. *(b)* At $\varepsilon = 0.6$ mV, the dominant frequency follows $\Delta f$ inside this region and stays near $f_0$ outside. *(c)* Near the upper Hopf, the dominance width at $\varepsilon = 0.5$ mV (blue, left axis) grows as the field-free peak-to-peak voltage falls (red, right axis). The oscillatory branch lies below $p_H$. This width measures frequency selection in a driven oscillator and is distinct from the susceptibility on the stable-focus side (Fig. 9). Both diagnostics increase toward criticality in these sweeps.

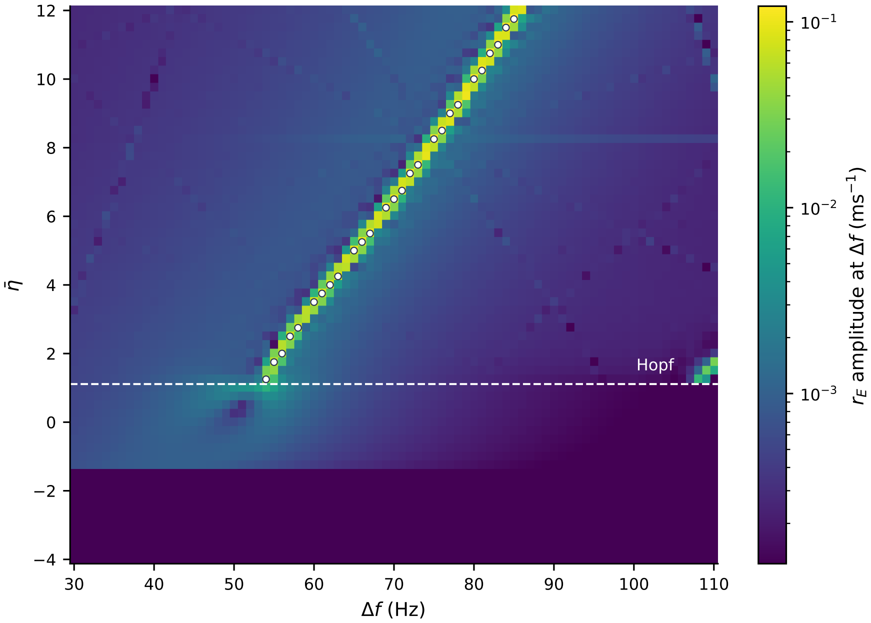

**Figure S8: Resonance in the PING mean field under the AM surrogate.** Color gives the excitatory-rate amplitude at $\Delta f$ on a logarithmic scale ($A_f = 8$, $m = 1$, $f_c = 300$ Hz). The ridge shifts to higher frequencies with increasing $\bar{\eta}$. The dashed line marks the field-free Hopf at $\bar{\eta}_H = 1.110$. Above it, white circles mark sampled points where $|f_{\text{out}} - \Delta f| < 0.3$ Hz (§S7). Frequency agreement alone does not establish phase capture. Below onset, the field-free circuit has no autonomous gamma oscillation.

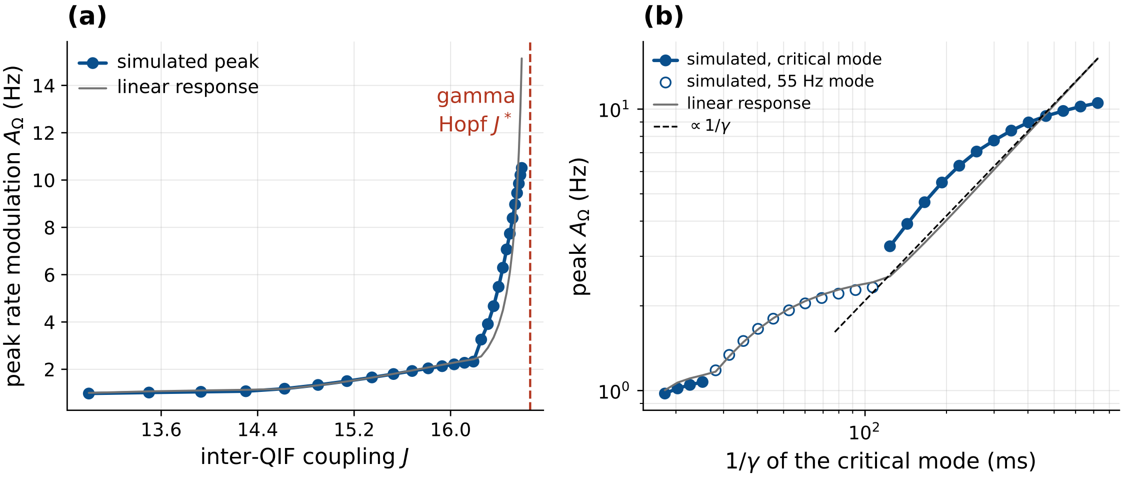

**Figure S10: Coupling changes the dominant mode and its gain in NMM2.** Unpinned sweep at $\bar{\eta} = 0$, AM surrogate $A_f = 8$. *(a)* Simulated rate peak (blue) and linear reference including the second-order source (gray), normalized over $14.5 < J < 16$. Red dashed: field-free Hopf. *(b)* Gain against inverse damping of the critical mode. Filled symbols: that mode carries the linear peak; open symbols: the competing 55 Hz mode carries it ($14.6 \lesssim J \lesssim 16.2$). The dashed $1/\gamma$ guide is anchored at the last linear point. The simulation exceeds then falls below the guide. At the final coupling, the 50.5 Hz control is attracting under both AM and two-tone forcing.

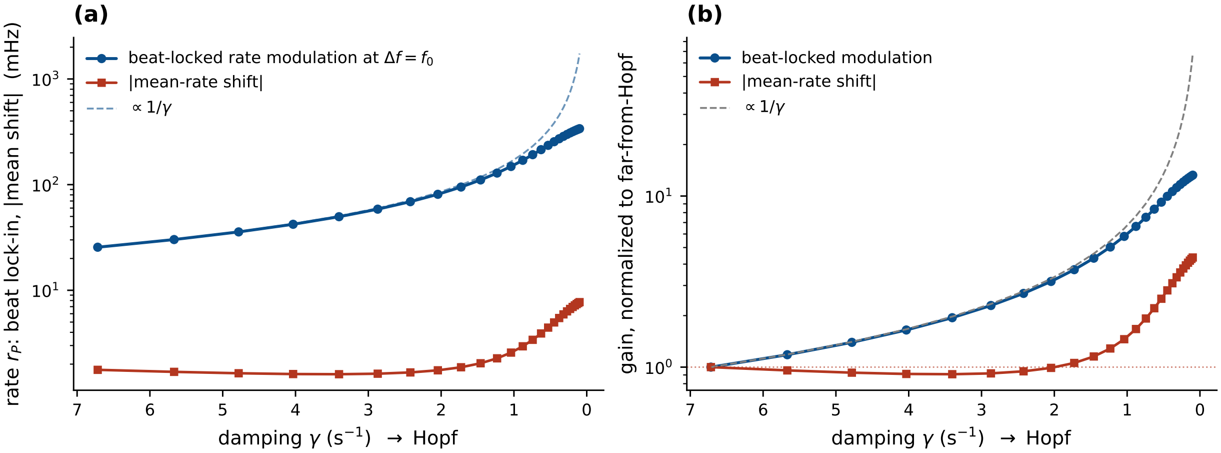

**Figure S11: Beat modulation grows more than the mean-rate shift.** JR coupling sweep with fixed field-free curvature and genuine two-tone input, $\Delta f = f_0$. Both observables use the pyramidal rate $r_P = \sigma(v + s)$, in mHz. *(a)* Beat amplitude (blue) follows $1/\gamma$ (dashed) before saturating; mean-shift magnitude (red) remains smaller. *(b)* Normalization to the far-from-Hopf values gives growth factors 13.2 and 4.4. The ratio of beat amplitude to absolute mean shift rises from 14.5 to 58 near $\gamma = 1\ \mathrm{s}^{-1}$, then falls to 44 as the amplified response rectifies. The AM surrogate gives ratios 19, 66, and 45.

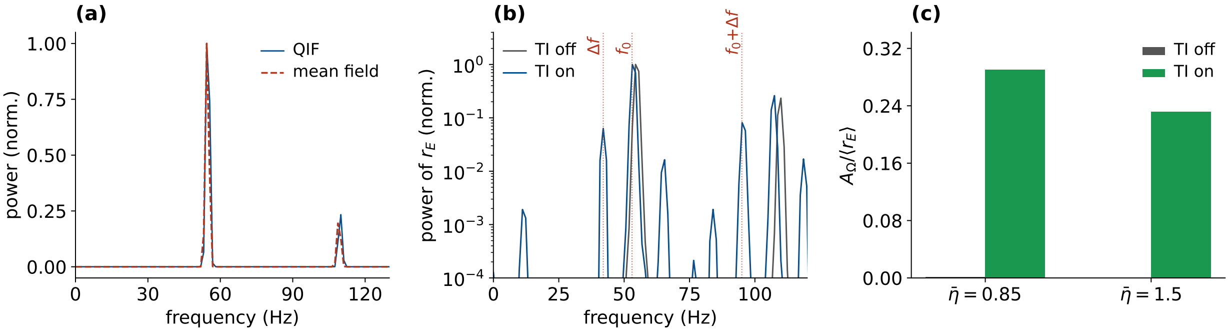

**Figure S12: Beat-locked modulation and mean-rate change in the QIF network.** *(a)* Field-free power spectrum of $r_E$, normalized: the spiking network ($N = 8000$) matches the exact NMM2 mean field in gamma frequency ($\sim$55 Hz); a normalized spectrum does not test the mean rate. *(b)* Intermodulation above the Hopf (TI off vs. on, log power): the nonlinearity mixes the imposed $\Delta f = 42$ Hz beat with the persisting gamma near 53–54 Hz, raising the direct $\Delta f$ line and the sum sideband near 95 Hz, both absent with TI off. These sidebands establish nonlinear mixing; they do not uniquely identify gamma-amplitude gating. *(c)* The $\Delta f$ modulation depth $A_\Omega/\langle r_E \rangle$, off vs. on: below 0.003 rising to 0.29 ($\bar{\eta} = 0.85$) and 0.23 ($\bar{\eta} = 1.5$), while the mean rate rises by about 8–11%. The labels identify field-free states; both field-on responses contain gamma activity beyond the beat component. Spectra use the same post-settling windows as the rate measurements and are normalized to each spectrum's maximum. Modulation depth is reported rather than the off→on lock-in ratio, whose denominator is the field-free floor.

### S5 Efficiency of a memoryless transfer against a direct in-band drive

For the logistic family of memoryless transfers, compare balanced TI tones of polarization amplitude $\varepsilon$ each with a direct in-band drive of amplitude $2\varepsilon$, matching peak polarization. Their leading drive amplitudes are $|\sigma''|\varepsilon^2/2$ and $2\sigma'\varepsilon$, so $\mathcal{R}_{\mathrm{det}} \simeq |\sigma''|\varepsilon/(4\sigma')$. The weak-input formula concerns the logistic family. The step-mixture argument below extends the exact carrier-averaged bound to bounded nondecreasing memoryless transfers, with the same operating point, matched peak polarization, and open-loop readout. It does not cover the dynamic detector of §1.2.8.

Writing $\zeta = \sigma/(2e_0) \in (0, 1)$ gives $\sigma' = 2e_0\rho\zeta(1-\zeta)$ and $\sigma'' = 2e_0\rho^2\zeta(1-\zeta)(1-2\zeta)$. Since $|\mathrm{PEIX}| = 1 - 4\zeta(1-\zeta) = (1-2\zeta)^2$, the leading ratio satisfies

$$\mathcal{R}_{\mathrm{det}} \simeq \frac{\rho\,\varepsilon}{4}\sqrt{|\mathrm{PEIX}|} \;\leq\; \frac{\rho\,\varepsilon}{4}. \tag{S11}$$

It vanishes at the inflection, where the quadratic coefficient is zero, and approaches its bound in the saturated tails. This maximizes a ratio rather than an absolute response: both drives vanish in those tails. For the JR slope $\rho = 0.56\ \mathrm{mV}^{-1}$, the perturbative bound is 1.4% at $\varepsilon = 0.1$ mV and 0.28% at $\varepsilon = 0.02$ mV.

Optimizing over the sigmoid slope gives a different limit from the weak-input bound. The logistic transfer depends on voltage only through $\rho(v - v_0)$, so writing

$$U = \rho\,\varepsilon, \qquad \xi = \rho\,(v^* - v_0), \tag{S12}$$

we have $\sigma(v^* + \varepsilon\psi) = 2e_0\,L(\xi + U\,\psi)$ for any normalized waveform $\psi$, with $L(\xi) = (1 + e^{-\xi})^{-1}$. Every Fourier amplitude, and hence their ratio, is a function of $(U, \xi)$ alone; the factor $2e_0$ cancels. Maximizing over $v^*$ and $\rho$ at fixed $\varepsilon$ is therefore the same as maximizing over $(U, \xi)$, and the family supremum is independent of field strength. Evaluating the exact cycle response rather than its quadratic truncation and optimizing $\xi$ at each $U$, the ratio rises monotonically over the range explored and converges to the hard-threshold limit

$$\sup_{\rho,\,v^*} \mathcal{R}_{\mathrm{det}} \approx 0.3479, \tag{S13}$$

approached as $\rho \to \infty$ at a threshold offset $\delta$ (the distance from the operating point to the inflection) with $\delta/2\varepsilon = 0.523$. There is no finite optimal transfer width: narrower is always better, and reaching 95% of the ceiling requires $U \gtrsim 6$, that is $1/\rho \lesssim \varepsilon/6$.

At the optimum, and at the illustrative fast-access polarization $\varepsilon \simeq 0.1$ mV of §4, the limiting detector's open-loop beat drive exceeds the physiological-slope sigmoid's by some three orders of magnitude for the same $e_0$ and waveform, because the field excursion is about twice the threshold offset and the transfer switches across its full range instead of responding linearly. The disparity grows as the field weakens, the smooth sigmoid's response falling as $\varepsilon^2$ while a threshold repositioned with the field keeps its excursion.

The required transfer width is small: at $\varepsilon = 0.1$ mV the ceiling is approached only for $1/\rho \lesssim 17\ \mu\mathrm{V}$; at $\varepsilon = 0.02$ mV the corresponding width is about $3\ \mu\mathrm{V}$. Both follow from $1/\rho \lesssim \varepsilon/6$, with the threshold offset held to the same order as the applied polarization. A population sigmoid averages the spread of thresholds and noise; the JR voltage scale is $1/\rho \approx 1.8$ mV [25]. A microvolt width lies far below that scale and is interpreted as an idealized microscopic threshold or rectifier rather than as a neural-mass sigmoid; real thresholds are themselves noisy and state-dependent, so it is not a measured single-cell property either. The family thus approaches its ceiling in a regime where the “population sigmoid” no longer describes a population.

The limit is a step detector, not an envelope follower. For a unit step at offset $\delta$ the carrier-averaged transduction is $\pi^{-1}\arccos(\delta/\mathcal{A})$ for $\mathcal{A} > \delta$ and zero below; with $\beta = \delta/2\varepsilon$ its tACS fundamental is $(2/\pi)\sqrt{1-\beta^2}$ and its TI coefficient reduces by parts to $\mathcal{R}_{\mathrm{det}} = 2\beta\,[\mathsf{K}(k_{\mathrm{ell}}^2) - \mathsf{E}(k_{\mathrm{ell}}^2)]/(\pi\sqrt{1-\beta^2})$ with elliptic parameter $k_{\mathrm{ell}}^2 = 1 - \beta^2$ and $\mathsf{K}, \mathsf{E}$ the complete elliptic integrals, giving 0.3479 at $\beta = 0.523$ by direct quadrature and by the elliptic form alike (`threshold_bound_check.py`). At that optimum the step’s second-to-first harmonic magnitude ratio is 0.151, not the $1/5$ of a linear envelope follower. A bounded nondecreasing transfer is, up to a constant, a positive mixture of shifted steps. Both signed Fourier coefficients are linear in the transfer, and each step’s direct-drive coefficient is nonnegative. The triangle inequality therefore bounds the mixture’s amplitude ratio by the largest step ratio, whenever the denominator is nonzero. This extends the result beyond the logistic family; the maximum itself is a numerical evaluation, not a certified bound.

The same peak-matching convention is essential when comparing protocols. Unequal detector polarizations invalidate the matching; unequal-current TI and matched-depth AM-tACS comparisons do not measure this open-loop ratio.

##### S5.1 Experimental amplitude and phase-locking comparisons

The protocols in Vieira et al. [26] do not match local polarization at the detector. The two-pair TI comparison gave a phase-locking effect ratio of 0.34 against tACS (95% confidence interval 0.04–0.65, 65 of 154 neurons), without correcting for TI currents up to $\pm 2.5$ mA per pair versus $\pm 1$ mA for tACS. A separate single-pair AM-tACS control compensated for frequency-dependent shunting to match extracellular modulation depth. Of twenty cells, ten responded to either modality and seven to both; in the latter group, median phase-locking value (PLV) was 0.10 for AM-tACS and 0.20 for tACS, against 0.043 at baseline. The reported TI modulation depths were about 0.5–0.62 V/m.

### S6 Extension: the laminar column at low carriers

The two-band laminar column (LaNMM) adds a resonant intermediary between the field and the slow generator. These sweeps use 25–80 Hz carriers and polarizations up to 3 mV on $P_2$, exceeding the sigmoid scale $1/\rho \approx 1.8$ mV. They describe nonlinear frequency selection below TI's kHz range. The weak-field square law is tested separately in JR at 0.05–0.2 mV, one to two orders of magnitude below that scale (Fig. 8b).

#### S6.1 Model and measurements

The laminar extension (LaNMM) [27, 28] adds coupled alpha and gamma circuits: deep pyramidal $P_1$, spiny-stellate (SS), and somatostatin (SST) populations, and a superficial pyramidal $P_2$/PV circuit. We integrate the full 28-variable column [27, 28], with the field entering as in the single JR column, as a membrane polarization added inside the sigmoid argument of the target population. Its output rate $\varphi_X$ ($\mathrm{s}^{-1}$) is

$$\varphi_X = \sigma(v_X + s), \qquad X \in \{P_1, P_2\}, \tag{S14}$$

with $s$ the AM or two-tone field of §1.2.2 (amplitude $\varepsilon$ in mV, beat $\Omega = 2\pi\Delta f$, carrier $\omega_c = 2\pi f_c$) and all three external drives held flat at their baselines (Fig. S2). A perturbation of an external input *rate* would require clipping at zero once its excursion exceeds the baseline, and a hard clip is a half-wave rectifier—a diode detector placed upstream of the sigmoid, which would inject a line at $\Delta f$ into the drive before the population nonlinearity received it. A signed membrane polarization carries no such constraint and none is applied. Because the LaNMM and JR sigmoids share the voltage scale $1/\rho \approx 1.8$ mV, $\varepsilon$ is directly comparable between the two models.

Integration is a vectorized fixed-step RK4 ($\Delta t = 10^{-4}$ s) advancing the whole parameter grid simultaneously, as in the JR sweeps. The maps report the alpha-band (8–12 Hz) power of the $P_1$ and $P_2$ membrane potentials as the mean squared magnitude of the Hann-windowed fast Fourier transform (FFT) over the band, in arbitrary units, over a post-transient window. This measure includes autonomous and driven activity and does not isolate a phase-coherent response to stimulation.

Two sweeps probe the column: an amplitude–beat sweep over $(\varepsilon, \Delta f)$ at fixed carrier, and a carrier–beat sweep over $(f_c, \Delta f)$ at fixed $\varepsilon$, built on the LaNMM module of [27]. The maps (Figs. S1, S7) show the *signed* stimulation-induced change, alpha power minus the unstimulated ($\varepsilon = 0$) baseline, on a zero-centered scale; over most of the $P_1$-driven grids the change is negative. For the alpha resonance we instead drive the deep $P_1$ loop directly and sweep its input against $\Delta f$, reading the lock-in (main-text Eq. (15)) of $v_{P_1}$ at $\Delta f$.

The additional carrier comparison below uses the lock-in of $v_{P_1}$, averaged at each carrier over 17 beats: 7–9 and 12.25–14 Hz in 0.25 Hz steps. These lie more than 1.5 Hz from the field-free alpha peak near 10.6 Hz. We denote this arithmetic mean by $S(f_c)$. The carrier grid is 25–80 Hz in 1 Hz steps, with equal tone amplitudes $\varepsilon = 1.5$ mV for $P_2$ drive and 0.5 mV for $P_1$ drive. After 2 s of settling, we compare 3 and 10 s measurement windows. Field-free controls give mean background amplitudes of 0.0048 and 0.0012 mV over the same beats. This background includes a persistent component near 8 Hz, so it is not solely finite-window leakage. The statistic compares carrier profiles within each drive condition; the unequal amplitudes do not support a direct sensitivity comparison between targets.

**Table S12: LaNMM carrier profiles measured away from alpha.** $S(f_c)$ is the mean lock-in amplitude of $v_{P_1}$ over the 17 beats specified in §S6.1. Percentages are normalized to each row's own carrier maximum; the range and median use carriers from 30 to 80 Hz.

| Drive | Window | Peak $S$ (mV) | Peak $f_c$ (Hz) | Range (%) | Median (%) |
| --- | --- | ---: | ---: | ---: | ---: |
| $P_2$, 1.5 mV | 3 s | 0.450 | 39 | 23–100 | 42 |
| $P_2$, 1.5 mV | 10 s | 0.450 | 39 | 23–100 | 42 |
| $P_1$, 0.5 mV | 3 s | 0.092 | 25 | 42–68 | 53 |
| $P_1$, 0.5 mV | 10 s | 0.091 | 25 | 42–67 | 52 |

#### S6.2 Frequency selection and carrier dependence

Driving either population with the two-tone field of Eq. (S14) and reading alpha-band power in the deep ($P_1$, alpha) and superficial ($P_2$, gamma) pyramidal potentials recovers the beat resonance (§S6.1, Fig. S2). Direct $P_1$ drive reproduces the JR alpha-band resonance on both stable-focus and limit-cycle sides; that sweep and its code are in the repository. The additional result is carrier selectivity through the coupled gamma circuit.

With a 40 Hz carrier, the largest increase in $P_1$ alpha-band power occurs at a beat frequency of 10.00 Hz for $P_2$ drive and 10.25 Hz for $P_1$ drive, in each case at the highest amplitude tested (Figs. S1a and S7a). The dominant-frequency contours identify where the output is close to the beat, without establishing phase locking of the autonomous rhythm. With the field on $P_1$, the $P_1$ alpha-band power falls below baseline at 95% of points in the full amplitude–beat grid (including the zero-drive row) and 97% in the carrier–beat grid (Fig. S7a,c). With the field on $P_2$, the corresponding fractions are 44% and 31% (Fig. S1a,c). A shift of the rhythm out of the 8–12 Hz band or a reduction in its amplitude could account for the loss of band power.

The carrier dependence illustrates the two coupling limits of §1.2.2–§1.2.7 within this model's 25–80 Hz carrier range. When the field is delivered to the superficial loop ($P_2$), alpha-band power enhancement in $P_1$ is largest in the gamma carrier band with $\Delta f$ near the $P_1$ alpha (Fig. S1c,d). At $\Delta f = 10$ Hz, the carrier maximum is 44 Hz. This selectivity is consistent with a double resonance: the fast loop acts as a tuned radio-frequency (RF) front end whose dynamics affect the carrier dependence of the deep response. With direct $P_1$ drive, a ridge near the column's own alpha persists across the carrier range (Fig. S7c). That ridge contains autonomous activity and is not a measurement of the demodulated component alone.

The lock-in also contains the autonomous rhythm when the beat is close to alpha; its maximum over beats cannot isolate the driven response. We therefore compare the off-alpha statistic $S(f_c)$ defined in §S6.1 (Table S12). With $P_2$ drive it peaks near 39 Hz and falls to about 16–17% of that peak at a 25 Hz carrier. With $P_1$ drive it peaks at 25 Hz and spans about 42–68% of that peak over 30–80 Hz. These are properties of the specified amplitudes and beat average, not universal carrier-rejection factors. Single-beat profiles have deeper minima, including a dip near a 45 Hz carrier under direct $P_1$ drive: the gamma circuit can affect the response in either stimulation condition.

The carrier peaks and aggregate ranges persist with the longer window, although individual normalized values change by up to 3.1 percentage points for $P_2$ drive and 9.6 for $P_1$ drive. The smallest $S$ exceeds its mean field-free background by factors of about 16 and 8, respectively, with the 3 s window, and 62 and 32 with 10 s. Some individual beat–carrier points remain near or below background; the comparison concerns the mean over beats, not each

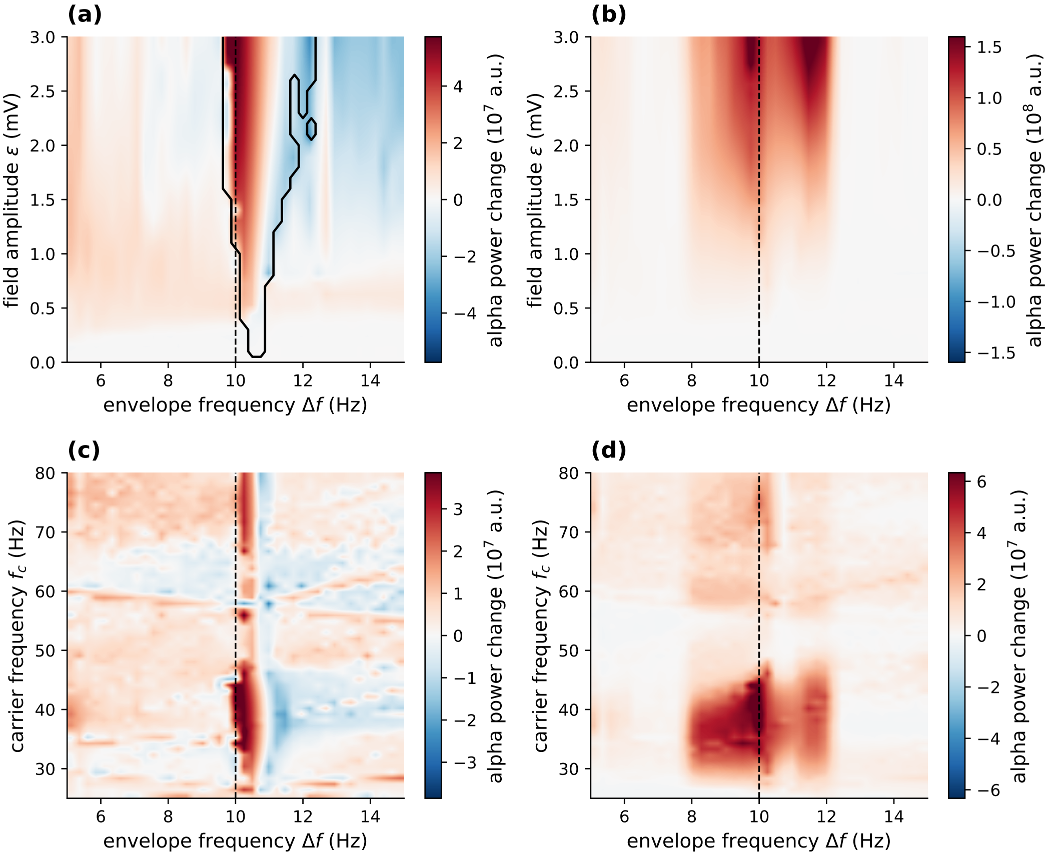

**Figure S1: LaNMM frequency selection: two-tone TI field on the superficial $P_2$ (gamma) loop.** The field enters the $P_2$ sigmoid argument as a membrane polarization $\varepsilon$ (mV) with all external drives flat. Color shows the signed change of alpha-band (8–12 Hz) power from the unstimulated $\varepsilon = 0$ baseline, on a zero-centered scale (arbitrary units). *(a,b)* $P_1$ and $P_2$ enhancement vs. $\varepsilon$ and $\Delta f$ at $f_c = 40$ Hz. At $\varepsilon = 3$ mV the respective maxima occur at 10.0 and 11.5 Hz. The dashed line marks 10 Hz. The black contour in *(a)* is the frequency-dominance set $|f_{\text{out}} - \Delta f| < 0.3$ Hz, drawn because band power alone cannot separate a driven from an autonomous rhythm; it is a dominance screen, not a phase-capture test. The $\varepsilon = 0$ row is excluded, since with no drive the autonomous 10.67 Hz alpha already lies within the tolerance of two grid points (a resolution floor of 0.5 Hz); the set widens to 2.75 Hz at 3 mV. *(c,d)* Enhancement vs. carrier and $\Delta f$ at $\varepsilon = 1.5$ mV: $P_1$ alpha-band enhancement is largest in the gamma carrier band with $\Delta f$ near the $P_1$ alpha. At $\Delta f = 10$ Hz, the carrier maximum is 44 Hz. The field-free $P_2$ gamma peak is near 39.7 Hz; the finite-drive maximum need not coincide with it.

grid point. TI's kHz carriers lie outside this model's range. Within it, the carrier can excite a network mode and affect the detected response, qualifying the inert-carrier limit of §1.2.6 and linking it to frequency-tagging and intermodulation paradigms [29].

Within the 25–80 Hz carrier range and at the finite polarizations used here, the LaNMM shows alpha-band power changes concentrated near the intrinsic alpha, amplitude-dependent widening of the frequency-dominance region, and enhanced responses when superficial drive passes through the gamma circuit. The power maps include autonomous and driven activity; they do not isolate TI efficacy. The gamma-carrier preference, around 40 Hz rather than kHz, remains a separate prediction to test. Esmaeilpour et al. [6] swept 0.1–2 kHz carriers at a fixed 5 Hz beat against carbachol-induced gamma, finding decreasing sensitivity with carrier frequency. Those carriers did not sample the gamma band. Violante et al. [15] also used a fixed 5 Hz beat. Neither study tests this low-carrier resonance prediction.

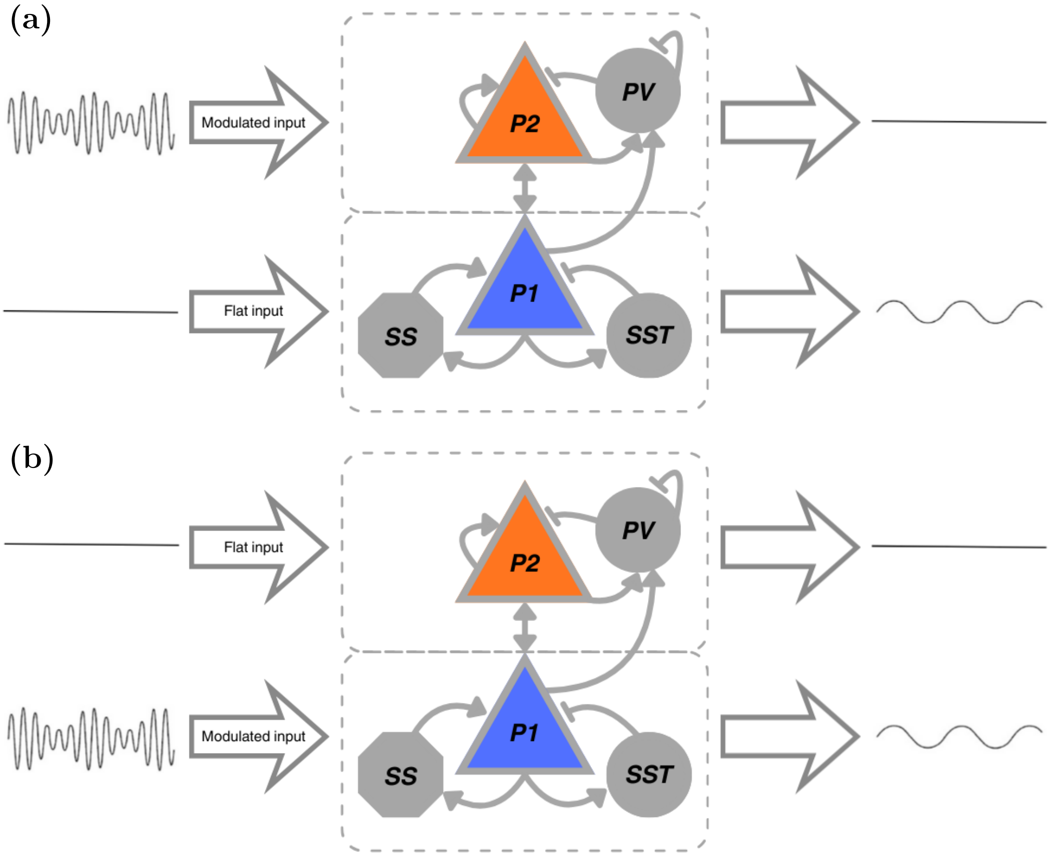

**Figure S2: Stimulation setup in a LaNMM column.** The column couples a superficial PING subcircuit (pyramidal $P_2$ + PV; gamma) and a deep JR subcircuit (pyramidal $P_1$ + SS + SST; alpha). The field polarizes *(a)* $P_2$ or *(b)* $P_1$. The external firing-rate inputs stay constant. The right traces schematically illustrate the deep alpha response measured in both configurations. The flat upper traces do not represent measured $P_2$ activity.

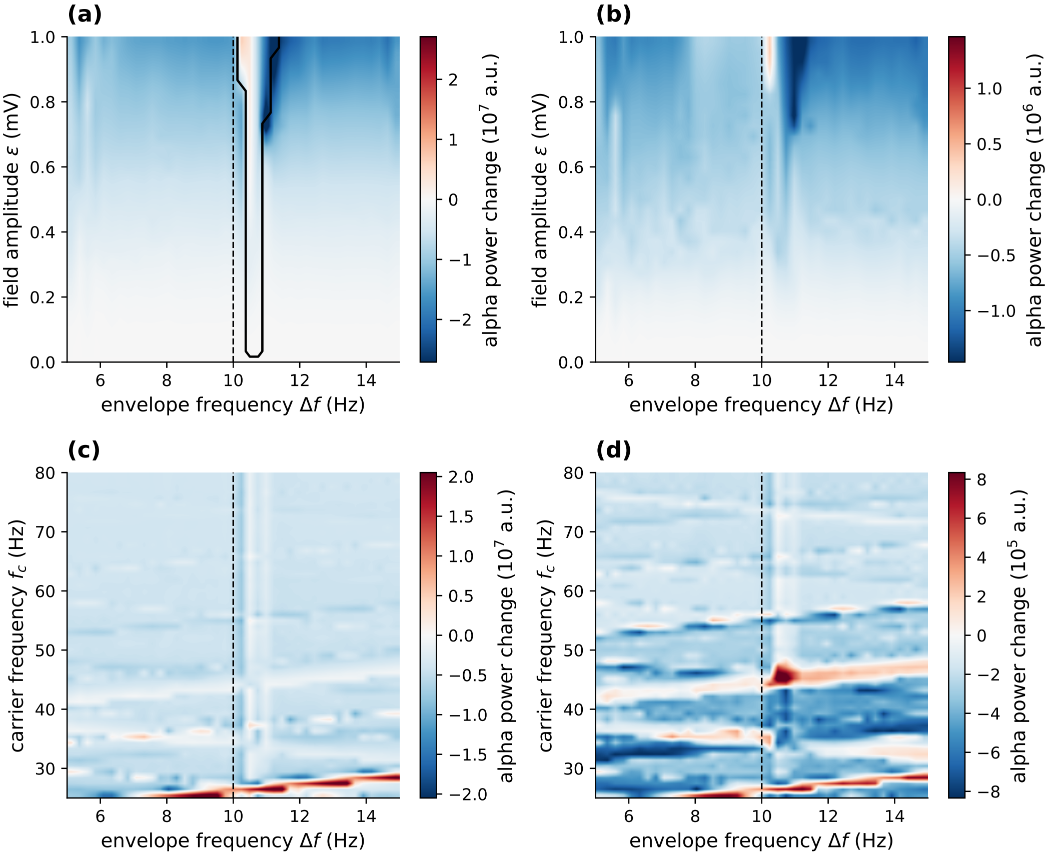

**Figure S7: LaNMM frequency selection: two-tone TI field delivered directly to the deep $P_1$ (alpha) loop.** As Fig. S1 but with the field on $P_1$. The sweep extends to $\varepsilon = 1$ mV for $P_1$ drive and 3 mV for $P_2$ drive. The dashed line marks $\Delta f = 10$ Hz. These finite-amplitude maps extend beyond the perturbative regime of the theory. Color: signed change of alpha-band power from the $\varepsilon = 0$ baseline, zero-centered; most of the grid is suppression. *(a,b)* $P_1$ and $P_2$ enhancement vs. $\varepsilon$ and $\Delta f$; the black contour in *(a)* outlines the frequency-dominance set $|f_{\text{out}} - \Delta f| < 0.3$ Hz (§S7), computed from the dominant output frequency because band power alone cannot separate a driven from an autonomous rhythm; the $\varepsilon = 0$ row is excluded (resolution floor 0.5 Hz). The set widens to 1.25 Hz at $\varepsilon = 1$ mV. *(c,d)* Enhancement vs. carrier frequency and $\Delta f$ at $\varepsilon = 0.5$ mV. The ridge near alpha persists across the carrier band and includes the autonomous rhythm. A separate lock-in comparison away from alpha, including its window and background controls, is given in Table S12; these panels show band-power changes.

### S7 Experimental tests and numerical definitions

*Forced response.* On the stable-focus side of the Hopf, the unforced column is at rest. Here we quantify its response by the lock-in amplitude at the beat $\Delta f$ (main-text Eq. (15)). There is no autonomous rhythm to entrain in the stable-focus J-curve, timing, and tACS sweeps.

*Frequency dominance and entrainment.* On the oscillatory side, the unforced column oscillates at $f_0$. A 1:1 phase-capture test would follow the unwrapped phase difference from the drive and require absence of secular drift. Our maps report $|f_{\text{out}} - \Delta f| < 0.3$ Hz. We take $f_{\text{out}}$ at the largest non-DC spectral peak in JR and PING, and at the largest peak in 4–20 Hz in the laminar model. A forced component can outgrow a persisting autonomous one without capturing it. When the components coexist, instantaneous-phase estimates also require their separation [30]. The maps therefore identify a dominance region, not a measured Arnold tongue.

For the PING curves and map (Figs. 10 and S8), we allow 0.8 s for settling and analyze 1.5 s with a Hann window. The unpadded Fourier bins are $2/3$ Hz apart, so a peak at an odd integer frequency lies halfway between bins. For the map, we zero-pad to eight times the record length and fit a parabola to the largest spectral magnitude and its two neighbors. This refines the peak location without resolving nearby components. Of the 27 points that pass the screen, all pass in a subsequent 3 s window, which adds one point.

*Beat-locked rate and gating.* Gating means that the amplitude of a persisting rhythm is modulated by the beat without frequency capture [31, 32]. The QIF statistic used here is the lock-in of the population rate $r_E$ at $\Delta f$, complemented by the rate folded on beat phase over whole cycles. It measures beat-locked firing. A raw rate fold does not extract the gamma amplitude, and sidebands can arise from amplitude or phase modulation. The above-Hopf QIF panels therefore establish coexistence and mixing of the beat and gamma rhythms; a gamma-amplitude estimate would be needed to identify gating specifically.

The protocol for Fig. S4 places the column on the limit-cycle side (input $p$ on the stable alpha-cycle branch below its upper Hopf), drives it with $s(t) = \varepsilon \cos \Omega t$, and records the dominant frequency. Grid widths and the clipping check are specified in the code. As the Hopf is approached, the autonomous cycle shrinks and the frequency-dominance region broadens in these simulations. Its width and the stable-focus susceptibility describe different responses; their increase near onset does not make them the same quantity.

#### S7.1 Lock-in leakage control

Out-of-band components can leak into the estimate, particularly the DC level of the JR voltage readout ($\bar{v} \sim 8$ mV, far larger than the demodulated signal). The finite-window projection of a constant onto the quadrature references need not vanish, so we subtract $\bar{v}$ explicitly; this makes the metric accurate down to the $10^{-8}$ level needed for the JR kHz analysis.

#### S7.2 JR integration and measurement windows

We integrate with a fixed-step fourth-order Runge–Kutta (RK4) scheme, $\Delta t = 2 \times 10^{-4}$ s (50 samples per carrier cycle at 100 Hz; reduced to $10^{-4}$ s for carrier sweeps up to 300 Hz). The kHz-carrier runs of Fig. S9 use $\Delta t = 2 \times 10^{-5}$ s for the carrier sweep to 4 kHz (25 samples per carrier cycle at 2 kHz, 12.5 at 4 kHz) and $1.5 \times 10^{-5}$ s for the 2 kHz output spectrum. Halving each step changes the reported lock-in amplitudes by less than 1%. The 10 kHz figures quoted in §1.2.7 are analytic evaluations of Eq. (11), not simulations.

For Fig. 8c both runs start at the same field-free equilibrium ($v^* = 8.165$ mV at $p = 330$ $\mathrm{s}^{-1}$). In the control the pyramidal sigmoid is replaced by $\sigma(v^*)+\sigma'(v^*)(v+s-v^*)$. With 1 mV per tone and $f_c = 100$ Hz, we measure the 11.1 Hz beat for 3 s after 60 s of settling. Extending settling to 90 s or halving the time step changes the amplitude ratio by less than 0.01%.

The resonance sweep uses 10 s of settling and a 20 s measurement window. The kHz carrier sweep uses 12 s of settling and a 3 s measurement window. Long windows reduce transients from weakly damped modes and average beating when autonomous activity persists. Other runs use the windows specified in their scripts. The two-tone 2 kHz example (Fig. S6) uses $p = 400$ $\mathrm{s}^{-1}$, $C = 135$, and 0.5 mV per tone with $\tau = 0.2$ ms. From a zero initial state, it settles for 4 s and records 4 s at $\Delta t = 1.5 \times 10^{-5}$ s, sampling before each RK4 step. Its amplitude spectra use plain-mean subtraction and a Hann window. Parameter sweeps advance all $N_{\mathrm{grid}}$ combinations simultaneously in a vectorized $(N_{\mathrm{grid}}, 6)$ state array.

##### S7.3 Evidence and measurement design

The detailed matrix supports the compact experimental tests in article Table 3. Model comparisons and biological observations are distinguished; the latter do not calibrate the detector.

**Table S13:** Predictions, existing evidence, and tests. Published observations provide qualitative comparisons; their quantitative reanalysis remains to be done.

| Prediction (model basis) | Existing evidence | Proposed test |
| --- | --- | --- |
| **Carrier dependence.** At fixed local polarization, the leading beat is carrier-independent in the static limit and fast-carrier QIF asymptote, provided no other circuit mode is excited. Access restores dependence at fixed applied field; detector dynamics can add it near the crossover. | Network sensitivity, cellular mixing, and thresholds depend on carrier frequency [6, 8, 33, 34]; bare kHz fields have limited effects on hippocampal oscillations [35]. Local polarizations were not held fixed. | Measure each local polarization while sweeping $f_c$ at fixed beat and state; normalize the weak beat by their product. Hold network gain fixed or measure it independently to separate access from residual detector dependence. Measure any residual cutoff rather than assigning it to a compartment. |
| **Independent carrier amplitudes.** At fixed detector and network gains, quadratic modulation excursion follows $2\lvert\varepsilon_1\varepsilon_2\rvert$; an ideal envelope follower tracks $2\min(\lvert\varepsilon_1\rvert, \lvert\varepsilon_2\rvert)$ (Eq. (8), Table 1). | The unequal-amplitude spatial example separates these maps; a biological test with independent local-polarization calibration is not supplied here. | Hold the weaker polarization fixed and vary the stronger, then swap tones. Keep both inputs weak, frequencies fixed, and the operating state controlled. Reconstruct the slow-response excursion after correcting network filtering; a beat lock-in alone does not measure the envelope's full excursion. |

*Continued on next page*

*Table S13 continued*

| **Prediction (model basis)** | **Existing evidence** | **Proposed test** |
| --- | --- | --- |
| **Current-ratio steering.** With fixed electrode pairs, frequencies, access, and neural state, the quadratic beat map scales with $I_1^{\mathrm{pair}} I_2^{\mathrm{pair}}$; its normalized pattern does not move. An envelope follower can instead shift its maximum. | The product-law restriction [36] holds in IXI002 (§3.7); a physiological beat-map test remains open. | Vary the current ratio at fixed electrodes and compare normalized beat maps and target-to-reference ratios, using a cortex-only reference to test deep-target selectivity. Keep the projection direction fixed at each site, including any direction chosen to maximize the envelope at a reference ratio. Measure the DC shift and repeat at lower amplitude to check state dependence. |
| **State and carrier dependence.** The static sigmoid follows $\sigma''$ and reverses sign at its inflection (PEIX$= 0$). Fast-carrier QIF mixes in voltage and reads the source through rate and network susceptibility; its DC term follows $F'$ without the same sign rule (§1.2.8). | Cell-type-specific responses (PV versus pyramidal) are reported [37]; the detector coefficient remains model-dependent. | Vary tonic drive and carrier frequency at fixed beat; measure beat amplitude and phase. Compare with the predicted coefficient after accounting for network susceptibility. Amplitude changes alone do not isolate detection. |
| **Transduction class.** At a matched site, weak smooth detection with nonzero curvature gives $Y_\Omega \propto \varepsilon^2$ and a harmonic ratio vanishing as $\varepsilon \to 0$. An ideal envelope follower gives $Y_\Omega \propto \varepsilon$ and ratio $1/5$; a threshold has onset $2\varepsilon = \delta$ and a variable ratio. | Untested with local-polarization calibration; existing comparisons match extracellular field rather than $\varepsilon$. | Sweep amplitude off resonance, reading both the log–log slope and $\lvert Y_{2\Omega}/Y_\Omega \rvert$. Near resonance the two-pole model predicts suppression by a factor of about $3\mathcal{Q}$. Correct for gain using an independently measured $G(2\Omega)/G(\Omega)$ (§2.2). |
| **Frequency selectivity.** The beat response peaks at the region's resonant rhythm and grows as $1/\gamma$ near its Hopf; state changes can alter both the generated drive and the recurrent gain [27]. | The quantitative gain–bandwidth relation is not tested here in biological data. | Sweep $\Delta f$ through the intrinsic band across brain states and track the peak frequency, height, and width. |
| **Population modulation and mean rate.** Beat modulation can exceed the mean shift; their ratio peaks and then falls as the amplified oscillation rectifies (§3.4–3.6). | TI changed spike timing with little change in mean rate in primates [26]. Population modulation was not measured directly. | Compare beat lock-in with mean-rate change in commensurate effect measures, retaining the finite-amplitude qualification. |

*Continued on next page*

*Table S13 continued*

| Prediction (model basis) | Existing evidence | Proposed test |
| --- | --- | --- |
| **Network readout.** Population nonlinearity and synaptic recurrence contribute to the measured response. | With synaptic blockade, the fraction of pyramidal neurons firing preferentially under modulated stimulation fell from 7/10 to 2/10 [37]. | Test whether synaptic blockade reduces recurrent amplification while preserving a cellular detector. |
| **Equal-RMS carrier control.** At second order, equal local RMS polarization gives the same DC source when the carriers see the same DC coefficient. TI also supplies a beat; either waveform can induce an oscillation if the mean shift crosses a bifurcation. | Demonstrated in the PING mean field (Fig. 13c,d). The corresponding spiking-network and in vivo controls are not provided here. | Compare two tones with one carrier of matched RMS polarization and duration, checking the DC coefficient across the carrier interval. Measure mean activity, intrinsic oscillations, and beat lock-in separately to distinguish the steady shift from the beat response. |

### References

[1] Giulio Ruffini. Analysis and extension of exact mean-field theory with dynamic synaptic currents. *bioRxiv*, 2021. Preprint 2021.09.01.458563 (NMM2).

[11] Arkady Pikovsky, Michael Rosenblum, and Jürgen Kurths. *Synchronization: A Universal Concept in Nonlinear Sciences*. Cambridge University Press, 2001.

[12] Jesper D. Nielsen, Kristoffer H. Madsen, Oula Puonti, Hartwig R. Siebner, Christian Bauer, Camilla Gøbel Madsen, Guilherme B. Saturnino, and Axel Thielscher. Automatic skull segmentation from MR images for realistic volume conductor models of the head: assessment of the state-of-the-art. *NeuroImage*, 174:587–598, 2018.

[13] Christian Gaser, Robert Dahnke, Paul M. Thompson, Florian Kurth, Eileen Luders, and Alzheimer's Disease Neuroimaging Initiative. CAT: a computational anatomy toolbox for the analysis of structural MRI data. *GigaScience*, 13:giae049, 2024.
